# Sex chromosome variation across 500 million years of vertebrate evolution

**DOI:** 10.64898/2026.12.23.776442

**Authors:** Simone M. Gable, Danny Jackson, Byung June Ko, Nora Shefferman, Maya Block, Ingo Braasch, Adrian Lee, Gavin Naylor, Ying Chen, Robert S. Harris, William C. Anderson, Scott A. Taylor, The Vertebrate Genomes Project Consortium Phase I, Kateryna D. Makova, Brendan J. Pinto, Melissa A. Wilson

## Abstract

Studying sex chromosomes offers a unique opportunity to investigate convergent evolution at deep timescales. As part of the Vertebrate Genome Project (VGP) Phase I, we validate assigned sex chromosomes across the dataset and identify 11 putatively novel sex chromosome systems. We show that the VGP dataset represents the largest set of sex chromosomes across ∼500 million years of evolution. We further show that the unique biology of sex chromosomes continue to make them consistently difficult to assemble and identify across vertebrates. Across these data, we find (1) although sex-shared (X/Z) chromosomes are typically larger than sex-limited (Y/W), the size ratio between the sex-shared and sex-limited chromosomes varies extensively across clades—likely driven by lineage-specific transposable element activity, (2) no evidence for previous observations of a correlation between repeat density and sex-limited chromosome size, (3) a refugium pattern of sex-specific transposable element activity in sauropsids and ray-finned fishes, and (4) the evolution of the pseudoautosomal regions in mammals and birds display unique evolutionary trajectories in gene and repeat content. Lastly, we incorporate the lessons learned from this work to describe actionable recommendations for better incorporation of Sex As a Biological Variable in vertebrate genomics broadly. We anticipate that, with intentional planning, the availability of high-quality sex chromosomes can scale effectively with the availability of high-quality genome assemblies.

## Introduction

Studying sex chromosome genomics offers a unique opportunity to investigate convergent evolution at deep timescales (Zhou et al., 2026). Vertebrate systems are largely male heterogametic with X and Y chromosomes, as typically seen in mammals and cartilaginous fishes (Niwa et al., 2025), or female heterogametic with Z and W chromosomes, as seen in birds and caenophidian snakes (Rovatsos et al., 2015). Sex chromosomes possess a sex-limited region that does not recombine between the sex chromosomes and also often retain homologous regions that pair and continue to recombine during meiosis, termed the pseudoautosomal region(s), PAR(s). The region of suppressed recombination (non-PAR) between the sex chromosomes can expand over time, resulting in a spectrum from highly homologous to highly differentiated, degenerated sex chromosomes (Figure 1). Differences in rates of recombination and reductions in effective population sizes on the sex chromosomes (Lynch, 2007; Wright et al., 2016) can also result in gene loss and repeat accumulation (Coffing et al., 2025; Ediriweera & Weeks, 2025; Ezaz & Deakin, 2014; Rosolen et al., 2018), particularly in the non-recombining region of the sex-limited chromosome(s)—the chromosomes limited to one sex, such as the Y or W. Although loss of recombination and subsequent differentiation can create sex chromosomes that are heteromorphic in size and structure—as seen in neoavian birds and therian mammals (i.e., the canonical model, Graves, 2006a; Muller, 1918), most vertebrate species do not possess highly differentiated, heteromorphic sex chromosomes. Instead, they possess independently evolved new systems at varying degrees of differentiation (Bista et al., 2024; Dufresnes & Crochet, 2022; Niwa et al., 2025; Pinto et al., 2023; Wang et al., 2024). Therefore, while studies on individual species and closely related lineages have examined shared sex chromosome biology (e.g., Makova et al., 2024), many aspects of the structure, size, and content of sex chromosomes have not been directly studied across vertebrates in a comparative framework.

**Figure 1.**
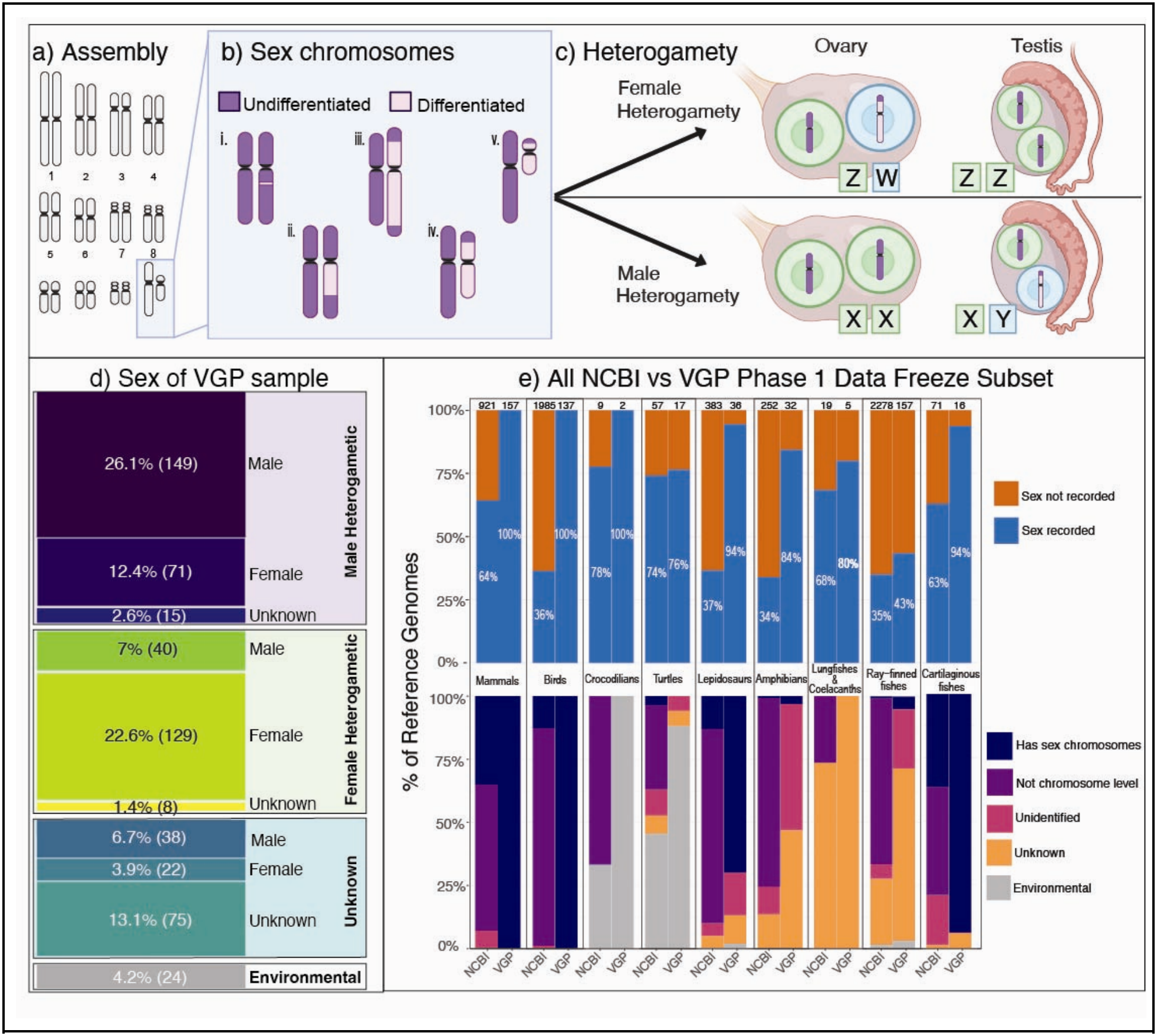
Introduction to sex chromosome identification in genome assemblies, overview of VGP sampling relative to sex determination system, and sex chromosomes assembled. (a) Cartoon of a haplotype-resolved genome assembly where a pair of sex chromosomes has been identified; (b) examples of the types of differentiation between sex chromosome pairs ranging from (i) extremely homomorphic, with one small differentiated region, (ii) homomorphic but with a large differentiated region, (iii) heteromorphic where the sex-limited chromosome is larger than the sex-shared chromosome, (iv) heteromorphic where the sex-limited chromosome is somewhat smaller that the sex-shared chromosome and (v) highly heteromorphic where the sex-limited and sex-shared chromosomes share very little homologous content; (c) an example that shows that knowing the gonad of the individual from which the sample was taken is essential for defining whether the sex chromosomes are Z and W in a female-heterogametic system, wherein the separate sex chromosomes are passed via eggs produced in the ovaries, or Z and Y in a male-heterogametic system, wherein the separate sex chromosomes are passed via sperm produced in the testis; (d) the distribution of reported sex of the sampled individual across the VGP data freeze, separated by whether the species sex determination system is male-heterogametic, female-heterogametic, currently unknown, or falls within other sex determination systems; and (e) the sex of the sample for all NCBI reference genomes and the subset in VGP Phase 1 (top), parsed by extended lineage, and whether the same reference assemblies have any sex chromosomes assigned (bottom). The total number of reference assemblies is reported in each bar of (d) and (e).

The Vertebrate Genomes Project (VGP) has developed and implemented standardized approaches to mitigate common issues in sex chromosome genomics and generated the most comprehensive resource of vertebrate sex chromosomes available. These approaches are required because even in the era of long-read sequencing, sex chromosomes are still among the most difficult units of the genome to assemble (Carey et al., 2022) and to identify accurately (Mazzoleni et al., 2019; Palmer et al., 2019). Many factors independent of sequencing and assembly can also inhibit sex chromosome assembly at scale. For example, many species with known sex chromosome systems have assembled reference genomes from the homogametic sex only (e.g. XX or ZZ; Figure 1) (Genereux et al., 2020). Further, in many cases, reference genomes do not report the sex of the sequenced sample, making it impossible to accurately label sex chromosomes. The VGP Phase I Data Freeze represents the largest sample size of known, annotated sex chromosomes across vertebrates to date, allowing comparative analyses spanning ∼500 million years of evolution (Formenti et al., 2026). To fully leverage this dataset, we first characterized the sex chromosome landscape in it by validating sex chromosome assignments and identifying candidate sex chromosomes in species with unknown systems. Then, using a comparative, phylogeny-aware approach, we quantified ancestral and convergent patterns of vertebrate sex chromosome evolution to illuminate (1) sex chromosome size variation, (2) repetitive element content and recent activity, and (3) evolution of pseudoautosomal regions. We show that across the VGP initiative the formal assignment of sex chromosomes within genome assemblies and the documented sex of samples has made major progress relative to previous efforts. Our analyses of chromosome-level genome assemblies of both sex-shared (chromosomes that exist in all sexes, such as the X or Z) and sex-limited chromosomes illuminates dynamic evolutionary patterns of repeat activity and PAR evolution across vertebrates. Drawing from our collaborative work in a large dynamic consortium to rectify errors and improve sex chromosome representation in the VGP Phase I release, we also develop a set of recommendations to inform future sequencing efforts with the goal of generating the most comprehensive and representative reference genomes possible.

## Results and Discussion

### Curation of the VGP dataset and identification of novel sex chromosome systems

#### Curation of sex chromosomes in the VGP dataset

Of the 579 species in the VGP Phase I Data Freeze, 412 species are vertebrates that possess known sex chromosome systems. Within this subset, 235 species (40.6%) have XY systems (male heterogamety) and 177 species (30.6%) have ZW systems (female heterogamety). Together, these systems represent 21 unique origins of sex chromosomes (Formenti et al., 2026). Another 135 species have unknown sex determination systems (Figure 1c). For species with known sex chromosome systems, sequencing the genome of the homogametic sex (XX and ZZ) was historically preferred to increase coverage and contiguity of the sex-shared chromosome, but advancements in sequencing and assembly methods now mean that we can generate contiguous genomes from heterogametic individuals. 48.7% of VGP genomes were generated from the heterogametic individuals. In contrast, only 9.9% of genomes were sequenced from heterogametic individuals for the Zoonomia project (Genereux et al., 2020) and just 6% from the early 44-way mammalian multispecies UCSC genome alignment were heterogametic individuals (2/32 mammals; (Wilson-Sayres et al., 2011).

In addition to knowing the sex determination system, the sex of the individual is critical for ensuring capture of all sex chromosomes. VGP Phase I improves on the reported sex of the reference genome sample, with 83.2% of sample sexes reported in chromosome level genomes compared to only 35.8% (2,116) of the 6,048 vertebrate reference genomes on NCBI as of July 17, 2026 (Fig 1d, Supplementary Table 1). Even in birds and mammals, only 64% and 34% (respectively) of NCBI reference genomes have the sample sex recorded, compared to 100% of VGP Phase I subset of bird and mammal genomes. In addition, most of the species where the sex remains unknown in the VGP Phase I subset are ray-finned fishes (90 unsexed ray-finned fishes/103 total unsexed vertebrate species), which are often difficult to sex outside of the mating season. Finally, 100% of the VGP Phase1 subset genomes are assembled to chromosome level, compared to 29.5% of reference genomes available in NCBI (1,787). Within these genomes, we used SCINKD (Pinto et al., 2026), a kmer-based analysis that can identify divergence between assembled haplotypes, to validate sex chromosome assignment in haplotype resolved genomes (see Supplementary Note) and further identified putatively novel sex chromosomes, as described below. Thus, even if the sex determination system and the sex of the sample are unknown, having a chromosome-level reference gives researchers the best starting material to identify sex chromosomes later.

#### Identification of novel candidate sex chromosome systems

Because we applied SCINKD to all species, not just those with known sex chromosomes, we were able to identify 11 candidate sex chromosome systems (Supplementary Table 1). We first found strong evidence of the ancestral chondrichthyan XX/XY system (Lee et al., 2025; Niwa et al., 2025) in the lesser electric ray (*Narcine bancroftii*) (Pinto et al., 2026). We also identified putatively novel sex chromosome systems in a holostean fish, the spotted gar (*Lepisosteus oculatus*) (Fig. 2), and in a teleost fish, the West Atlantic trumpetfish (*Aulostomus maculatus*) (Extended Data Fig. 1). In the spotted gar assembly, derived from a male individual, we identified the following candidate sex chromosomes using SCINKD: chromosome 14 in haplotype 1 as Y1, chromosome 14 in haplotype 2 as X1, chromosome 18 in haplotype 1 as Y2, chromosome 18 in haplotype 2 as X2. These candidate X/Y assignments are further supported by observed differentiation between haplotypes (Fig. 2c,d) and differences in repeat density (Fig. 2e). In the trumpetfish, we identified chromosome 14 in haplotype 1 as the sex-limited chromosome and chromosome 14 in haplotype 2 as the sex-shared chromosome using the same framework (Extended Data Fig. 1b,c). Several other species in which we identified candidate sex chromosomes lacked metadata about the sex of the sequenced sample. We attempted to resolve this using gene expression data. These species include the aforementioned West Atlantic trumpetfish (*A. maculatus*; Extended Data Fig. 1), the teleost fish rough bullseye (*Pempheris klunzingeri*; Extended Data Fig. 8a, Gable & Jackson, 2025/2026), and several other species that require additional lines of evidence to validate their identity as X and Y or Z and W sex chromosomes (**Supplementary Table** 1). For the West Atlantic trumpetfish, we used transcriptomic data from the unlabeled gonads of the same reference individual [SRR38566169] and found high expression of the necessary ovarian development gene, *foxl2* (Loffler et al., 2003), and the absence of expression of its negative transcriptional regulator, *dmrt1*, strongly suggesting that gonad collected from the reference individual was the ovary (Matson & Zarkower, 2012). Therefore, we were able to infer the sex of the sequenced sample as female and assigned the candidate sex chromosome system as female heterogametic (ZZ/ZW) (Extended Data Fig. 1b,c). In the absence of this type of additional data, it is challenging if not impossible to assign male or female heterogamety to a sample of unknown sex (e.g., the teleost *Echiichthys vipera*), and additional data must be generated to validate novel sex chromosome systems in these lineages. While further validation efforts are ongoing, we found strong evidence of multiple novel sex chromosome systems in diverse taxa using cutting-edge curation tools and show that, in some cases, additional data is necessary to complete sex chromosome assignment.

**Figure 2.**
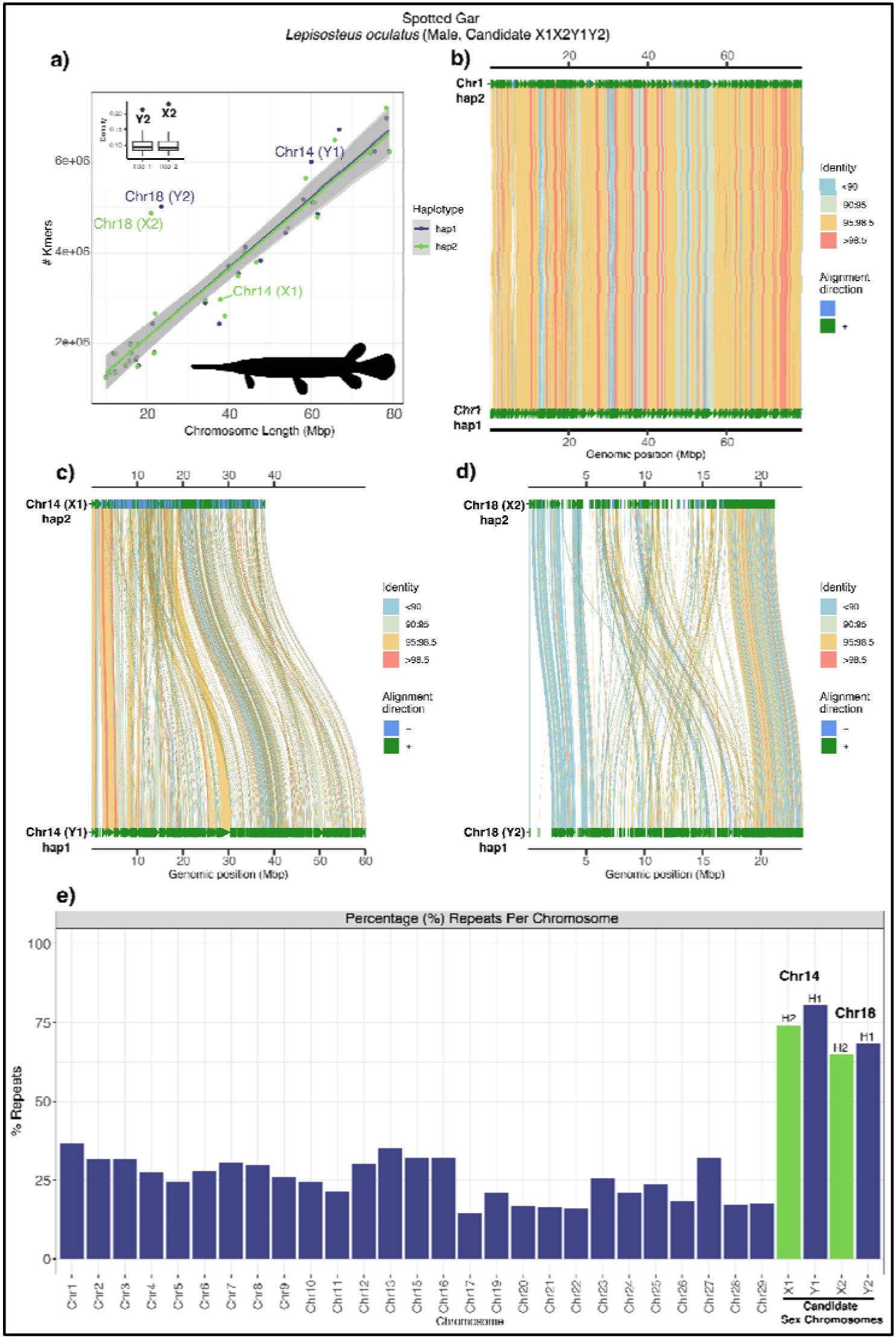
Genomic evidence suggesting previously unidentified sex chromosomes in the spotted gar (*Lepisosteus oculatus*). Here we present evidence from two methods that suggests there may be two previously unknown sex chromosomes identified in the genome assembly from the spotted gar: a) SCINKD dot plot with autosomal trend line for haplotype 1 (blue) and haplotype 2 (green) of the spotted gar. (b) SVbyEye plot of autosome (chromosome 1) pairwise alignment with haplotype 1 on the bottom and haplotype 2 on the top. (c) SVbyEye plot of Y1 and X1 (chromosome 14) and (d) Y2 and X2. (e) Bar chart showing repeat density (%) of each chromosome in the spotted gar genome. H1 = Haplotype 1 (i.e., main haplotype). H2 = Haplotype 2 (i.e., alternate haplotype). Note that we used the reference haplotype designated in GenBank as haplotype 1, and the alternate linked assembly as haplotype 2 for SCINKD analyses. Y vs. X was assigned based on repeat densities (Methods).

### Size variation and repeat density of sex chromosomes

#### How much genomic content resides on vertebrate sex chromosomes?

We found that the percentage of the vertebrate genome contained in sex-shared chromosomes ranges from 0.48% in the small-spotted catshark (*Scyliorhinus canicula*) to 19.3% in a mammal, the greater bilby (*Macrotis lagotis*) (Fig. 3a). The outliers with the highest percentage of genomic content on the sex-shared chromosome in mammals (19.3% in the greater bilby) (Marín-Gual et al., 2025), birds (14% tawny frogmouth, *Podargus strigoides*) (Shakya et al. 2027, in review), squamates (13.2% blind lizard, *Dibamus* cf. *smithi*) (Rovatsos et al., 2022), and cartilaginous fishes (3.1% lesser ray, *Narcine bancroftii*) (Lee et al., 2025; Pinto et al., 2026) are all cases of neo sex chromosomes. In contrast, the X chromosome of 10 shark and ray species occupies <1% of their genome (Fig 3a), the least of any vertebrate clade, owing to a combination of relatively large overall genome sizes (mean genome size = ∼4.00Gb) and the ancestral X chromosome being derived from an ancestral microchromosome (Lee et al., 2025; Niwa et al., 2025). Thus, because sex chromosomes can reveal unique rearrangement history within lineages, and can make up a significant portion of a genome, consideration of their unique biology is critical.

**Figure 3.**
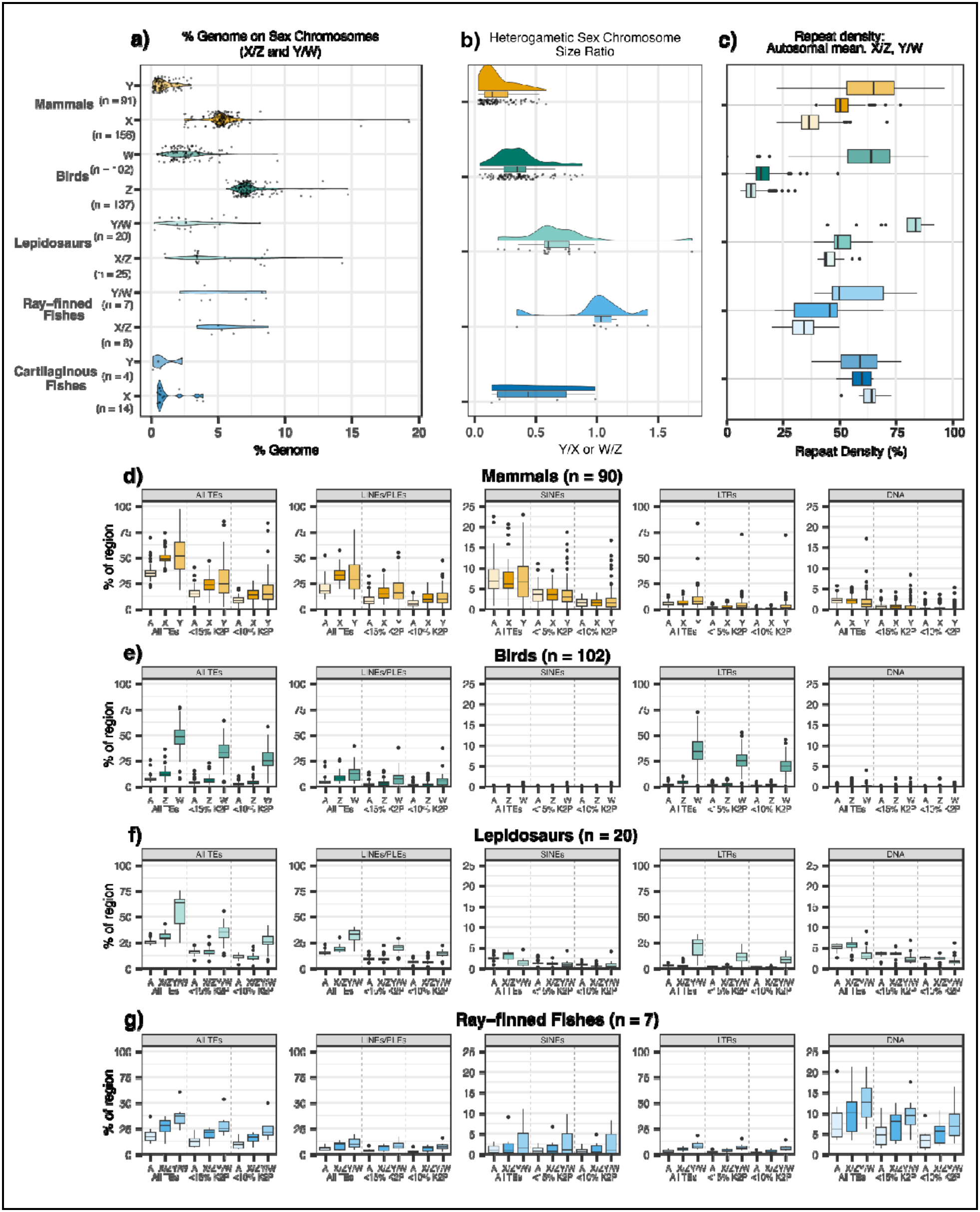
Distribution of sex chromosome proportions, relative sizes, repeat densities, and PAR repeat densities in the VGP Phase I data freeze. (a) Violin plots with jitter showing the percentage of haploid genome content assembled onto the sex-shared chromosome (right) and the sex-limited chromosome (left) of each taxonomic group. (b) The inverse heterogametic size ratio (size of Y/X, W/Z) in Mbp, colored by taxonomic group for 217 vertebrate genomes with heterogametic sex chromosomes. (c) Boxplots showing repeat density distribution between taxonomic groups. For complex systems, the summed length of both sex-limited chromosomes and/or both sex-shared chromosomes was used. VGP taxonomic group color scheme was used for a-c. Box plots of repeat density for all TEs, LINEs/PLEs, SINEs, LTR retrotransposons, and DNA transposons on autosomes and each sex chromosome, plotted with all elements (left), TEs under 15% K2P (Kimura 2-parameter distance) divergence (center), and TEs under 10% K2P divergence (right), for (d) mammals, (e) birds, (f) lepidosaurs, and (g) ray-finned fishes. Cartilaginous fishes are excluded here for limited heterogametic assemblies available. Note in (a) and (b), several VGP mammal and bird assemblies and/or sex-limited chromosomes were not curated until after the first version of the data freeze and therefore do not have repeat annotations. The difference in sample size is denoted in the mammal and bird subsets on (c), (d), and (e). LINEs = long interspersed nuclear elements, PLEs = Penelope elements, SINEs = short interspersed nuclear elements, LTRs = long terminal repeat retrotransposons, DNA = DNA transposons.

#### Size differences between sex chromosomes across vertebrates

Sex-limited chromosomes (e.g. Y or W) are predicted to be the same size or smaller than the sex-shared chromosomes (e.g. X or Z) by a canonical model of degradation and loss after the suppression of homologous recombination (Graves, 2006; Muller, 1918). In-line with this prediction, the sex-limited chromosome is smaller than the sex-shared chromosome in 97.7% (220/225) of vertebrate species with assigned sex chromosomes (Fig. 3b). In contrast, the sex-limited chromosome is larger than the sex-shared chromosome in five species: Bocage’s wall lizard (*Podarcis bocagei*), the teleost fishes trahira (*Hoplias malabaricus*), dark-edged splitfin (*Girardinichthys multiradiatus*), West Atlantic trumpetfish (*Aulostomus maculatus)*, and the holostean fish spotted gar (*Lepisosteus oculatus*) (Fig. 3b). Each of these five cases appears to have different drivers of size variation. For example, in *Podarcis bocagei* (GCA_964188305.1), the W/Z ratio is 1.78, and the W chromosome is twice the size of all other *Podarcis* species W assemblies in the data freeze (W size 96.5 Mbp, others ranged from 22-43 Mbp for sequenced *Podarcis* species), while the Z chromosome is roughly the same size as other *Podarcis* species (Z size is 54.2 Mbp, others range from 50-53 Mbp). We investigated possible cause(s) of the size difference but could not resolve this question with the limited amount of data currently available for *Podarcis bocagei* (see Supplemental Results, Extended Data Fig. 9).

Repeats may also be driving the increase in sex-limited chromosome size. We found significantly higher repeat densities on the sex-limited chromosomes of the West Atlantic trumpetfish, greater argentine (*Argentina silus*), three-spined stickleback (*Gasterosteus aculeatus*), and spotted gar. The relatively larger sex-limited chromosomes of the trumpetfish (candidate ZW) and the spotted gar (candidate X_1_Y_1_) appear to be driven by higher recent repeat activity that has increased the size and differentiation of the W/Y chromosomes (Fig. 2 b,c; Extended Data Fig. 1 b,c, Supplementary Table 2). We found that the sex-limited chromosomes of the trumpetfish, greater argentine, and three-spined stickleback each harbor significantly more recently active TEs than autosomes and the sex-shared chromosome, whereas in the spotted gar, both the sex-shared and sex-limited chromosomes have significantly more recently active TEs (<10% divergence Supplementary Table 2, Figure 3g, Extended Data Figure 4d). In contrast, the sex chromosomes of the dark-edged splitfin and trahira (each with Y/X size ratios >1) show no significant difference from autosomal repeat densities and no significant differentiation based on alignments (Supplementary Table 2), likely due to the young age of both systems. The neo-Y in tahira is larger than the combined X’s (Y/(X_1_+X_2X_) ratio = 1.08). In most of these cases of larger Y chromosomes, we hypothesize that these species may be in an earlier stage of differentiation where sex-limited chromosomes increase in size prior to degeneration (Schartl et al., 2016).

#### TE Accumulation on Sex Chromosomes

Sex chromosomes are more vulnerable to non-adaptive evolutionary forces than autosomes, and in some vertebrate lineages the sex-limited chromosome harbors an excess of active TEs (Benham et al., 2024; Schield et al., 2022; Suh et al., 2018; Zhu et al., 2026). One emergent hypothesis, the “refugium hypothesis”, suggests that the sex-limited chromosome may act as a refuge for active TEs, which could manifest as measurable differences between the sexes (e.g., greater genomic instability, mutational load, and aging in the heterogametic sex) (Peona et al., 2021). We find evidence of accumulation of recently active TEs (using Kimura two-parameter divergence, K2P, as a proxy for insert age), consistent with the refugium hypothesis, in the convergent ZW systems of neognath birds and lacertid lizards, and several independent systems in squamates and ray-finned fishes, but not across mammals (Figure 3d-g, Extended Data Fig. 4d).

Despite the lower relative repeat content of bird genomes compared to all other vertebrates, the W chromosomes of neognath birds show the largest disparity between autosomal and sex-limited chromosome repeat density across all vertebrates (Δ +51.04%, FDR adjusted p < 2.2e-16, n = 99). Most of the autosomal repeat density is made up of the CR1 (chicken repeat 1) family of non-LTR (long terminal repeat) retrotransposons, which mostly exist as degraded copies in bird genomes (Galbraith et al., 2021). W chromosomes show a modest enrichment of CR1s (Δ +6.89%, FDR adjusted p < 2.2e-16). However, we found that most of the increased repeat density on bird W chromosomes is from an accumulation of LTR retrotransposons (Δ +33.34%, FDR adjusted p < 2.2e-16), mainly families of endogenous retroviral (ERV) origin. We also found a significantly higher density of recent LTR retrotransposition activity on neognath bird W chromosomes relative to both autosomes and the Z chromosome (pairwise Wilcoxon comparisons at <15% and <10% K2P divergence, n=99 species, adjusted p-value < 0.00103; Supplementary Table 2). In comparison to the rest of the genome, LTRs occupy a miniscule fraction of neognath bird autosomes (average 2.3%, SD 1.28). While we did not find a significantly higher repeat density on palaeognath W chromosomes (n=3), we did find a significant abundance of recently active LTRs compared to the Z and autosomes (Supplementary Table 2, Figure 3e, Extended Data Figure 4d), similar to results in (Peona et al., 2021) using the emu genome. Therefore, previous work found most of the active TEs in the six bird reference genomes available at the time were LTR retrotransposons, mainly families of ERVs, that exist on the W chromosome (Peona et al., 2021). Here, we expand to 102 heterogametic avian reference genomes and confirm these results in addition to showing relative homogeneity of recent TE activity across the avian tree.

We predicted that the highly differentiated eutherian XY system would also show a refugium pattern of recently active TEs. However, although we observe higher repeat density on the eutherian X and Y chromosomes than the autosomes, we did not observe a pattern shared across mammals of recently active TEs accumulating on the Y or X (Supplementary Table 2, Figure 3d, Extended Data Figure 4d). The eutherian X harbors an average of ∼13.97 percentage points (effect size Δ +13.97%, FDR adjusted p < 2.2e-16, n = 146) more total repeat content than the autosomal median of each mammalian species, and the Y harbors an average of ∼24.9 percentage points more total repeat content (FDR adjusted p < 2.2e-16, n = 90). This is in part driven by LINE (long interspersed nuclear element) retrotransposons, specifically L1 enrichment, which is suggested to play a role in X-inactivation (Bailey et al., 2000). LINE/PLE enrichment is slightly more pronounced on the eutherian X (+13.4%; FDR adjusted p < 2.2e-16) than the Y chromosome (LINE/PLE +11.9%; FDR adjusted p < 2.2e-16). We note lineage-specific patterns of greater recent Y chromosome LTR activity observed in some mammal families, including Molossidae, Vespertilionidae, Mustelidae, and most rodents (Extended Data Figure 4d).

To test whether an abundance of recent TE-activity on sex-limited chromosomes was a feature unique to female heterogamety, we conducted the same analyses across multiple independent sex chromosome systems in squamates and found similar patterns of accumulation. Interestingly, we found evidence of sex-specific TE activity and accumulation of only autonomous TEs, meaning elements that encode all of the necessary machinery for their own movement (e.g., LINEs, ERVs). In lacertids, we found a higher density of both LTR retrotransposons (Δ +23.1%, FDR adjusted p < 2.2e-16) and LINEs (Δ +20.1%, p < 2.2e-16) on the W chromosomes (n=14 species). The lacertid W is composed of ∼83.7% repeats on average and harbors significantly more recently active LTRs and LINEs (10%, and 15% K2P divergence, pairwise Wilcoxon tests, Extended Data Figure 4f, Supplementary Table 2). The general patterns observed in lacertids were mirrored by the W chromosomes of advanced snakes (LTRs +12.5 %, FDR adjusted p < 0.006, LINEs/PLEs + 7.72%, FDR adjusted p < 0.006), although our dataset is limited to the three caenophidian snake species with assembled W chromosomes (*Vipera berus*, *Vipera ursinii*, *Natrix helvetica*). Recent work from the advanced snake genome *Crotalus adamanteus* found evidence of LTR and LINE enrichment on the W chromosome (Nachtigall et al., 2025), and recent L1 and ERV activity was observed on the *Crotalus viridis* W chromosome (Schield et al., 2022). A recent paper on the anguimorph genome *Varanus acanthurus* reported W enrichment for multiple recently active LINE families (Zhu et al., 2026), suggesting a refugium pattern is not limited to “ancient” sex chromosome systems. In advanced snakes, the W is made up of an average of 85.2% repeats and show significantly higher densities of putatively recently active (<10% and <15% K2P divergence) LINEs (Wilcoxon rank tests; adjusted p-value < 0.006) and LTRs (adjusted p-value < 0.0054) compared to autosomes and the Z chromosome. Therefore, we show that multiple independent origins of ZW systems display a similar pattern of recent autonomous retrotransposon TE activity to what has been observed in birds.

Low sample sizes limit our power to identify generalized patterns in additional systems within this dataset. However, beyond the independently evolved ZW systems in lacertids and advanced snakes, we found similar patterns across multiple independently evolved sex chromosome systems across lizards and ray-finned fish. Indeed, we observed significantly higher densities of recently active (<15% K2P divergence) LTRs, LINEs, and DNA transposons on the X and Y chromosome in the blind skink *Dibamus smithi* (adjusted p-value < 0.006). In the two species with the ancestral pleurodont XY system (*Anolis sagrei* and *Cyclura pinguis*), we found higher densities of recently active LINEs on both the X and Y (Supplementary Table 2, Extended Data Figure 4f). Similarly, in multiple independent ray-finned fish sex chromosome systems, we observe an abundance of recently active autonomous TEs in multiple independently derived XY and ZW systems; including the greater argentine, three-spined stickleback, trahira, West Atlantic trumpetfish, and spotted gar (Extended Data Figure 4g). Thus, we find evidence of a refugium pattern in the multiple independent systems of squamate and ray-finned fish sex chromosome systems.

We leveraged the largest sample of assembled vertebrate sex chromosomes and showed that this is a pattern that can emerge on sex chromosomes, but is lineage-dependent and does not follow a generalized rule. All recently active TE families found in abundance on sex-limited chromosomes are autonomous elements, meaning they encode all of the necessary machinery for their own movement. The accumulation of autonomous elements only is likely due to a combination of relaxed selection on long insertions and insertion-site preferences of autonomous TEs. If sex-limited chromosomes harbor a high load of active autonomous TEs, sex-specific differences in phenotype could potentially be traced back to retrotransposition onto the sex-limited chromosome (Peona et al., 2021), assuming it is driving physiological differences. However, because lepidosaur and ray-finned fish repeat annotations contain many unclassified elements due to a lack of manually curated repeat libraries (Gable et al., 2023; Goubert et al., 2022), our results are likely a conservative estimate of accumulation in these groups. Broader taxonomic representation of sex chromosome systems in amphibians, squamates, and ray-finned fishes will be key to understanding the role of sex-specific TE activity across vertebrates.

Here we are also able to test previous hypotheses about how repeat activity impacts aspects of genome biology. First, previous work suggested that smaller sex-limited chromosomes are more repetitive in tetrapods (i.e., a negative relationship between sex-limited chromosome size and repeat density; Sultanova et al., 2023), yet we find a weak positive association between sex-limited chromosome size and repeat density after accounting for phylogenetic relatedness in our vertebrate dataset (PGLS slope = 8, *R*^2^ = 0.029, *p* = 0.011; Extended Data Fig. 4b). Proposed relationships between repeats and sex-limited chromosome size have formed the basis of hypotheses related to the survival, lifespan, and ageing of the heterogametic sex (Delanoue et al., 2023; Nguyen & Bachtrog, 2021; Sultanova et al., 2023). Here, we focus on the entire sex chromosome because we lack the ability to identify PARs in most species (Figure 1). However, another expectation of repeat biology is that there should be a higher accumulation of repetitive elements in the nonPAR regions of the sex-shared chromosomes, because of the lower rate of recombination in the nonPAR region (Sniegowski & Charlesworth, 1994). To assess this, for a subset of mammals and birds where we could define PARs (see below), we do observe that repeat content is consistently higher in the nonPAR region than the PAR region (Extended Data Figure 6), and LINE density is on average higher in the nonPAR regions of mammals and birds (Extended Data Figure 6). This has previously been observed only in individual taxa, like humans (Ross et al., 2005) and flycatchers (Smeds et al., 2014). Thus, with the expanded species representation, we are able to both refute, and confirm, previous conjectures about accumulations of repetitive elements on sex-shared and sex-limited chromosomes.

### Evolution of pseudoautosomal regions in mammals and birds

Mammals and birds have sufficient species representation to study convergent and divergent patterns of the loss of recombination between the sex chromosomes. Eutherian mammals and birds carry independently derived sex chromosomes: the eutherian X and Y descend from the ancestral chromosome with orthology to parts of chicken autosomal chromosomes 1 and 4, whereas the avian Z and W descend from a chromosome with orthology to parts of human autosomal chromosomes 5, 9, and 18 (Bellott et al., 2010; Fridolfsson et al., 1998). We asked two questions within each independent clade: (1) is the PAR boundary phylogenetically conserved and (2) does PAR gene content predict PAR length? To address these, we first needed to identify a set of confidently assembled PARs. We screened genome assemblies of heterogametic individuals from eutherian mammals (N=164) and birds (N=137) with HalfDeep (see Methods) for evidence of incomplete PAR assembly. Most of these genomes exhibited PAR collapse onto a single sex chromosome (Methods; Extended Data Fig. 5A), and we identified five further classes of PAR misassembly (Extended Data Fig. 5B-F). After filtering, we retained 41 mammalian and 31 avian genomes with assembled PARs in each group, spanning 10 and 19 orders, respectively. Although there are known additions to the sex chromosomes in individual species or lineages resulting in new PARs, here, we focus on the ancestral PARs inherited from a common ancestor within each clade to characterize evolutionary patterns of recombination suppression since the origin of the sex chromosome system.

#### Mammals exhibit a conserved PAR boundary with variable length, independent of gene content

Within most sampled mammalian clades, the gene at the PAR boundary is conserved, with differences clustering by shared ancestry. Confirming previous work, we observe that the boundary intersected the gene *XG* in all but one primate (Makova et al., 2024, Y. Zhou et al., 2023, C. Yang et al., 2021). Across all other 30 sampled Euarchontroglires (Afrotheria, Xenarthra, and Laurasiatheria), the PAR boundary lay in or within five genes of *SHROOM2*; 13 have the boundary at *SHROOM2* itself (Fig. 4b). This suggests that a SHROOM2 boundary predates the placental radiation and has been largely retained, with lineage-specific shifts in primates and Marmotini.

**Figure 4.**
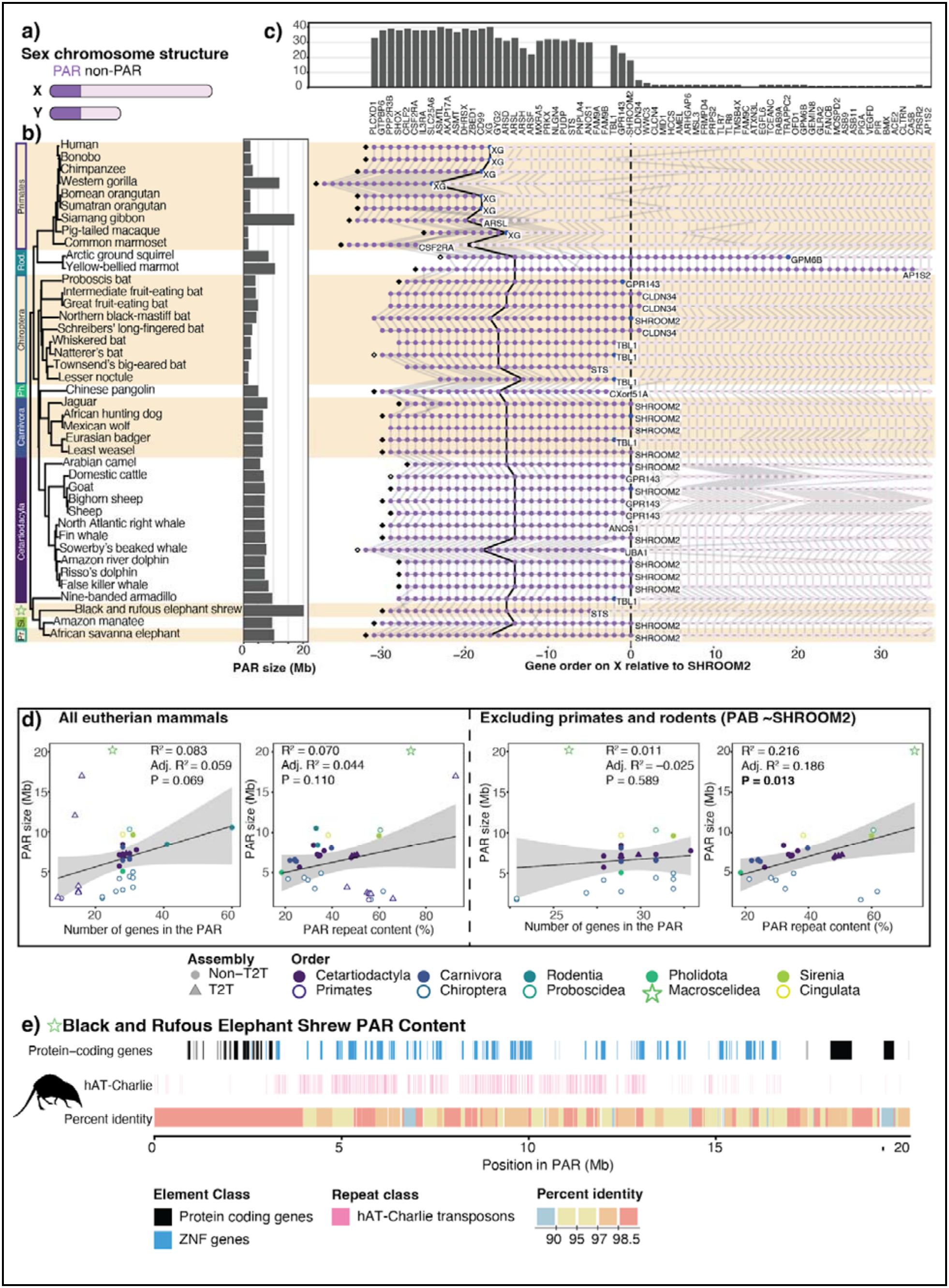
Evolution of the pseudoautosomal region boundary in mammals. **a)** A schematic of the PAR and non-PAR regions of a sex chromosome. **b)** A plot of the genes along the X chromosome highlighting the genes in the PAR. The leftmost plot shows the pruned VGP Roadies tree v1.1.16b, with alternating colors to distinguish between genomes from different Orders which are labelled in shorthand on the left with associated color schemes for the linear models. From top to bottom, the represented orders are Primates, Rodentia, Chiroptera, Pholidota, Carnivora, Cetartiodactyla, Cingulata, Macroscelidea, Sirenia and Proboscidea. The middle plot shows the inferred size of each PAR, and the rightmost plot shows the gene order from each chromosome’s end through the PAR/non-PAR boundary for each species. The bold dashed line represents the putatively ancestral PAR boundary across eutherian mammals at *SHROOM2*. **c)** Counts of species in which each gene was annotated in the PAR. **d)** Linear models of the relationship between the the size of the PAR and the number of conserved genes (left) or separately the percentage of repetitive elements (right), with two subsets of species analysed: all eutherian mammals (left) and the Afrotherian and Laurasiatherian clade (right). Each subset was analyzed with ordinary least squares (OLS) and phylogenetic generalized least squares (PGLS) models (see Supplement). **e)** Elements of each of the largest PAR, the black and rufous elephant shrew (*Rhynchocyon petersi*), which was an outlier in all four linear models, with zinc-finger genes (ZNF), hAT-Charlie repeat elements, and percent identity between X and Y chromosomes. This species is denoted with a green star in all plots to emphasize its unique PAR size to gene count ratio.

Two rodent species within Marmotini, the Arctic ground squirrel (*Urocitellus parryii*) and yellow-bellied marmot (*Marmota flaviventris*), exhibit the most extreme PAR gene content differences from other sampled taxa. Their PAR boundaries lie at *Gpm6b* and *Ap1s2,* 15 genes apart in the human reference, and both distal to *SHROOM2*, giving them the most PAR genes of any mammal sampled (41 and 60 genes compared to a range of 9–32, excluding zinc-finger gene (ZNF) arrays and duplicate annotations). Both PAR boundaries fall within the previously described eutherian stratum 3, and are 2.5-4.5 Mb distal to the proposed stratum 3/4 stratum boundary (Raudsepp & Chowdhary, 2015). At the opposite extreme, no ancestral PAR was recovered from the sole muroid (eastern meadow vole, *Microtus pennsylvanicus*), the sole lagomorph (American pika, *Ochotona princeps*), or the sole castorimorph (Botta’s pocket gopher, *Thomomys bottae*). Rodents were hypothesized to have the smallest eutherian PARs (Raudsepp & Chowdhary, 2015b), and muroids are now known to have lost the ancestral PAR and gained a new gene-poor PAR by translocation of Y-specific sequence to the X (Bellott et al., 2025). Independent X-Y gene pair diversification in muroids and lagomorphs suggests that losses occurred separately in each (Maxeiner et al., 2022).

Although the boundary gene is largely conserved, total PAR size is not. Among the three orders with five or more well-assembled PARs, size differed significantly (Cetariodactyla mean = 7.14 Mb [*n* = 11], Carnivora mean = 6.84 Mb [*n* = 6], Chiroptera mean = 3.26 Mb [*n* = 9]; one-way ANOVA: *F*, = 52.92, *P* = 3.92 × 10). Tukey-adjusted pairwise comparisons showed that both cetartiodactylans and carnivorans had significantly larger PAR sizes than chiropterans (mean differences = 3.89 Mb and 3.58 Mb, respectively; both *P* < 0.0001). Cetartiodactylans and carnivorans did not differ significantly from one another (mean difference = 0.30 Mb, *P* = 0.803). Gene count explained little to none of this variation (Fig. 4d), whether across all mammals using ordinary least squares (OLS) and phylogenetic generalized least squares (PGLS) (OLS: adjusted *R*^2^ = 0.059, *P* = 0.0685; PGLS: adjusted *R*^2^ = 0.046 *P* = 0.095) or restricted to taxa with boundaries near *SHROOM2* (OLS: adjusted *R*^2^ = –0.025, *P* = 0.589, PGLS: adjusted *R*^2^ = –0.025, *P* = 0.595). However, some of the variation in mammalian PAR size can be explained by transposable elements. Excluding the gorilla, whose PAR repeats are under-annotated by generic repeat libraries (Makova et al., 2024), PAR transposable element content explained a modest share of variation in PAR size across mammals with a shared PAR boundary of approximately SHROOM2, but not for all mammals (Fig. 4; OLS: all mammals: adjusted *R*² = 0.044, *P* = 0.109; mammal taxa subset: adjusted *R*² = 0.186, *P* = 0.013). After accounting for phylogeny, the pattern reversed: PAR repeat content explained a more substantial share of variation in PAR size across all mammals considered together (Supplementary Materials; PGLS: adjusted *R*² = 0.380, *P* = 2.23 × 10), but not among the subset of taxa with boundaries near SHROOM2 (PGLS: adjusted *R*² = 0.021, *P* = 0.218), indicating that repeat-associated PAR expansion occurs as independent, lineage-specific events rather than as a general trend across mammals. The largest PARs relative to their clades – the gorilla and siamang in primates (Makova et al., 2024), and the black and rufous elephant shrew among afrotherians (below) – are each associated with repeat expansion.

We further investigated the black and rufous elephant shrew (*Rhynchocyon petersi*; Afrotheria), which has a PAR boundary at *SHROOM2*, yet its ∼20-Mb PAR is twice the size of other afrotherians (African savanna elephant ∼10Mb, Amazon manatee ∼7Mb), and is the largest sampled. Its PAR contains a cluster of hAT-Charlie DNA transposons interleaved with ZNFs (Figure 4e). The co-localization of ZNF exons with highly diverged hAT Charlie elements (>=20% K2P divergence) is consistent with transposase capture generating novel ZNFs (Cosby et al., 2021). Repeat-driven PAR expansions have been reported in gorilla (subterminal pCht/StSat), and in siamang (alpha satellite in siamang) (Koga et al., 2012; Makova et al., 2024; Ventura et al., 2011); these two primates share the PAR boundary with other primates at *XG*, but their PARs are 12.0Mb and 17.0Mb, respectively, compared to a range of 1.64–3.17Mb in the other primates. Overall, in the eutherian mammals sampled here, we find that the position at which X-Y recombination stops is relatively stable, while the length of the recombining region is not.

#### Birds show a labile boundary with gene-driven PAR length

In contrast to mammals, sampled birds did not show a widely-conserved PAR boundary. Instead, a very similar boundary gene recurs in independent phylogenetic lineages (Fig. 5b). For example, *DYM* marks the boundary in all six sampled Anseriformes, and in both species of Columbiformes (rock dove at *DYM*, band-tailed pigeon at neighboring gene *LIPG*), suggesting a shared recombination suppression event leading to the PAR boundary in these two clades; *DYM* is also the inferred PAR boundary one species of Charadriiformes (Eurasian curlew), while the two other sampled Charadriiformes species shared a PAR boundary at a gene proximal to *DYM*, i.e. *RNF165*. Another example is *CELF4*, which marks the boundary in the two species from the sister orders of Cathartiformes (king vulture) and Accipitriformes (crested eagle) and, separately, in Phaethontiformes (red-billed tropicbird). Three additional genes mark the PAR boundary in three other orders (*TCF4* in Passeriformes; *St8sia3* in Psittaciformes; and *RNF165* in the family Laridae within Charadriiformes).

**Figure 5.**
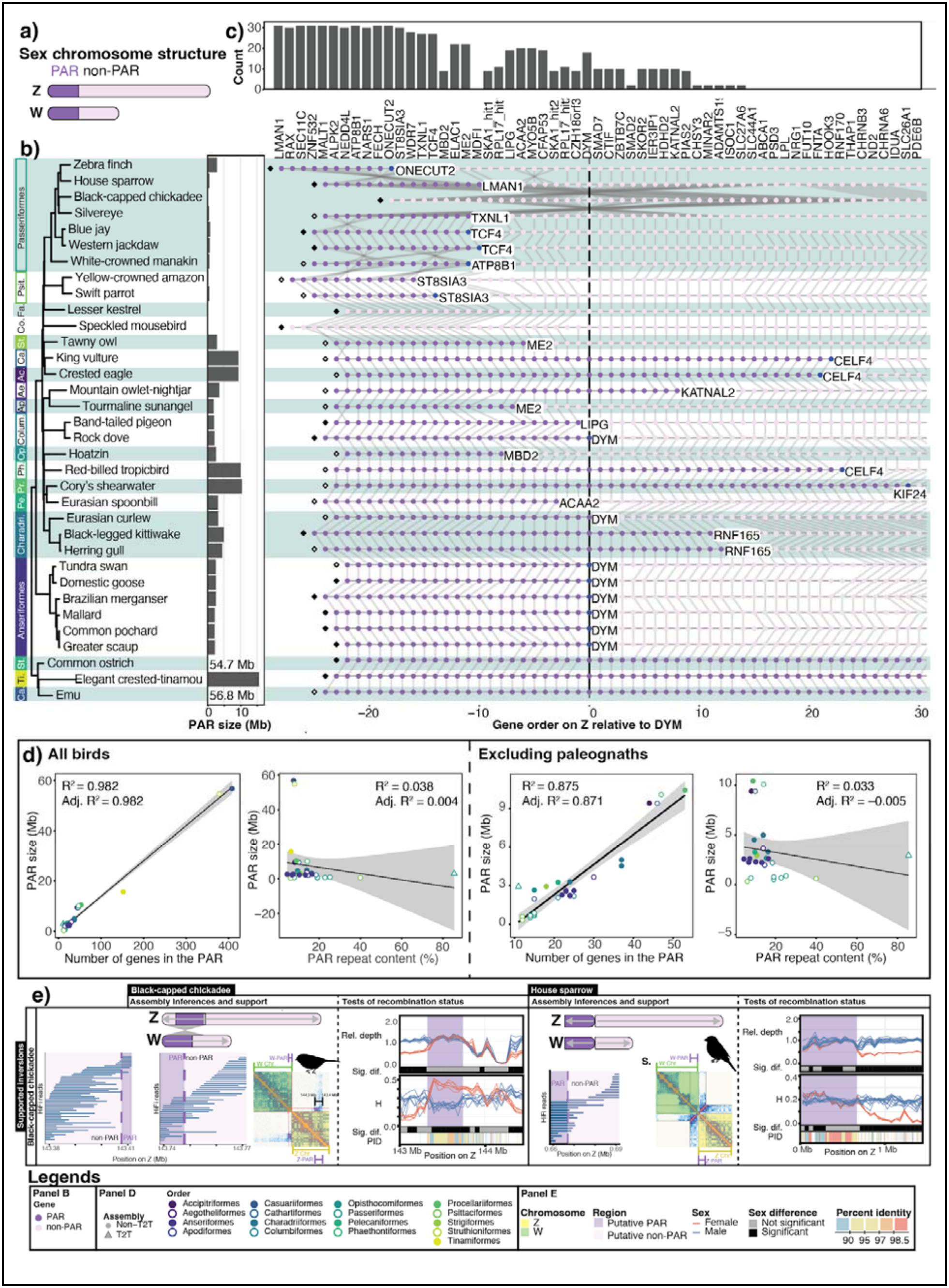
Evolution of the pseudoautosomal region boundary in birds. **a)** A schematic of the PAR and non-PAR regions of a sex chromosome. **b)** A plot of the genes along the Z chromosome with genes within the PAR in dark purple. Genes that intersect the PAR boundary are in blue. The leftmost plot shows the pruned VGP Roadies tree v1.1.16b, with alternating colors to distinguish between genomes from different Orders which are labelled in shorthand on the left with associated color schemes for the linear models. From top to bottom, the represented orders are Passeriformes, Psittaciformes, Falconiformes, Coliiformes, Strigiformes, Cathariformes, Accipitriformes, Caprimulgiformes, Trochiliformes, Columbiformes, Opisthocomiformes, Phaethontiformes, Procellariiformes, Pelicaniformes, Charadriiformes, Anseriformes, Struthioniformes, Tinamiformes, and Casuariiformes. Orders with no recovered PARs were not given a color scheme (Falconiformes and Coliiformes). The middle plot shows the inferred size of each PAR, and the rightmost plot shows the gene order from each chromosome’s end through the PAR/non-PAR boundary for each species, excluding Palaeognathae species which contain hundreds of annotated genes and are cut off. The bold dashed line represents the most frequently observed PAR boundary across Neognathae at *DYM*. **c)** Counts of species in which each gene was annotated in the PAR. **d)** Linear models of PAR size by gene content using both ordinary least squares (OLS; no phylogenetic correction) and phylogenetic generalized least squares (PGLS) of all birds (left) and neognaths (right). **e)** Investigations of the validity of two putative inversions inferred from genome assemblies. In the Z of the black-capped chickadee genome, we identified patterns consistent with an inversion of the PAR on the Z chromosome only, and not the W. This was identified by an inverted gene order in the assembly and by the W to Z alignment and supported by read alignment and Hi-C interactions. Short-read genomic data of male and female birds demonstrate no differences in depth (above) but significant differences in heterozygosity (middle) as well as moderate but inconsistent percent shared identity between the Z and W chromosomes (below). In the house sparrow genome, we identified a pattern consistent with the inversion of the entire PAR, and only the PAR, on the Z and W chromosomes. A schematic of the inversion of the PAR in the Z and W of the house sparrow genome, inferred from an inverted gene order in the assembly, supported by read alignment and Hi-C interactions. Short-read genomic data of male and female birds demonstrate no difference in depth (top), minor and inconsistent differences in heterozygosity (middle), and variable regions of low and high shared percent identity between Z and W chromosomes (bottom).

As in mammals, recurrence of a boundary gene across distant lineages is compatible with either convergent suppression or re-expansion, but the two hypotheses require different numbers of events. If *DYM* is the ancestral neognath boundary, every lineage with a boundary proximal to it (*CELF4*, *RNF165*, *KATNAL2*, *KIF24*; Fig. 5b) must have re-established Z-W recombination, requiring at least three independent PAR expansions. If instead the ancestral neognath boundary was at or proximal to *KIF24*, all subsequent changes are contractions of the PAR, with at least three independent events suppressing Z-W recombination up to *DYM*. The paleognath PARs, which span hundreds of genes (Fig. 5b; Extended Data Fig. 5), establish that the ancestral avian boundary lay far proximal to any neognath boundary in either possible scenario. Whether particular genes such as *DYM*, *CELF4*, and *ME2* represent preferred stopping points for Z-W recombination suppression, and what functional or structural features may drive this, is an exciting future direction. Unlike in mammals, PAR gene count was strongly associated with PAR length in birds (Fig. 5d), both across all birds (OLS: adjusted *R*² = 0.982, *P* < 0.001; PGLS: adjusted *R*² = 0.972, *P* < 0.001) and within Neognathae alone (OLS: adjusted *R*² = 0.871, *P* < 0.001; PGLS: adjusted *R*² = 0.859, *P* < 0.001). Thus, variation in avian PAR length is largely driven by instances of Z-W recombination suppression rather than repeat expansion within the PAR.

Inversions on the sex-limited chromosome are believed to be a common mechanism of recombination suppression between sex chromosomes (Lahn & Page, 1999), but here we report several avian PARs that exhibit structural rearrangements involving the Z chromosome, though not all are expected to impact Z-W recombination. First, we found intra-PAR inversions on both the Z and W of the silvereye (*Zosterops lateralis*) and white-crowned manakin (*Dixiphia pipra*), which are not expected to disrupt Z-W recombination. Next, we found evidence for a well-supported recent loss of the ancestral PAR in the black-capped chickadee (*Poecile atricapillus*) and putative loss in two other birds, all expected to result in suppression of Z-W recombination. The black-capped chickadee has a Z-specific inversion spanning all the genes that are pseudoautosomal in other passerines and adjacent non-PAR genes, supported by junction-spanning reads and Hi-C contacts (Figure 5e). Heterozygosity in this region differs significantly between males and females (Figure 5e), demonstrating that Z-W recombination has ceased. Of note, read depth does not differ between the sexes, suggesting a very recent suppression event. In studying PARs, specifically in the avian genomes, we identified multiple cases where we could not explicitly distinguish technical artifacts from supported hypotheses (Extended Data Figure 6; Supplementary Note).

In summary, eutherian mammals and birds differ on both of our original questions. Consistent with previous work, the PAR boundary is conserved across most eutherian orders but labile across avian orders (Zhou et al., 2014). We extend these observations across the VGP Phase 1 sampling using chromosome-level genomes from 41 eutherian species in 10 orders and 32 bird species in 17 orders. These include six eutherian orders (Chiroptera, Cingulata, Macroscelidea, Pholidota, Proboscidea, and Sirenia) and seven avian orders (Accipitriformes, Aegotheliformes, Cathartiformes, Columbiformes, Opisthocomiformes, Procellariiformes, and Psittaciformes) not represented in previous comparative analyses of the PAR (Zhou et al., 2014). We also show that PAR size follows different rules in the two clades. In birds, PAR size is strongly predicted by gene content and not by repetitive content, while mammalian PAR size is decoupled from gene content, while repetitive sequence explains some of the variation. The largest mammalian PARs reflect independent, lineage-specific repeat expansion events. Therefore, different processes underlie PAR size variation in the two clades: the position of recombination suppression in birds, and the maintenance of a stable gene boundary, but gain of sequence, mainly through repeat expansion, in mammals. We also show the utility of chromosome level and haplotype resolved genomes in determining the mechanism of recombination suppression, as we demonstrate complete Z-W recombination suppression resulting from an inversion on the Z chromosome of the black-capped chickadee.

### Recommendations for Incorporating Sex as a Biological Variable (SABV) in Biodiversity Genomics

The majority of the genome for most vertebrate species fits the diploid graph model(s) used to construct genome assemblies and tend to require little additional data (e.g. Antipov et al., 2025; Cheng et al., 2022), aside from certain problematic regions such as rDNA arrays (Nurk et al., 2022). In contrast, sex chromosomes *always* require additional data to support their identification, including paired metadata for the phenotypic sex of the sample(s) (Carey et al., 2022; Gamble & Zarkower, 2014; Pinto et al., 2026), necessitating the intentional inclusion of sex as a biological variable (SABV) at multiple steps in the process. With sequencing consortia ramping up production (e.g., EBP’s Phase II plan to sequence 150,000 species in the next four years; Blaxter et al., 2025), procedural standards are more important now than ever (Howe et al., 2026). Therefore, we present a series of recommendations for better incorporation of SABV by developing intentional practices in (1) Sampling, (2) Sequencing, (3) Assembling, (4) Annotating, and (5) Representing genome assemblies with sex chromosomes. When considered before and during the assembly process, these recommendations provide the framework for more complete and accurate genome characterization that pushes towards a more robust incorporation of SABV in biodiversity genomics.

#### 1. Sampling

a. *Issue*: Lack of recorded sex in metadata limits the utility of a reference genome and makes identifying less differentiated sex chromosomes near impossible (e.g., *Gastrophryne carolinensis*, *Rhinophrynus dorsalis*, *Pempheris klunzingeri;* **Extended Data Figure 7; Supplementary Table 1**). Even in cases where putative sex chromosomes can be identified from a single diploid genome (Pinto et al., 2026), it is impossible to assign heterogamety (i.e. XX/XY or ZZ/ZW) without recording the sex of the sample (e.g. *Echiichthys vipera* [GCA_963691815.1]).
b. *Recommendation*: Identify and denote the phenotypic sex of the sample and sequence the heterogametic sex. In instances where sacrifice is necessary, gonads of the individual should be dissected, assessed, documented (e.g., high-resolution images), and collected for RNA sequencing. Regardless of how sex is assessed, the information used to assess the sex of the sample should be clearly documented in the genome notes and Biosample metadata.
c. *Rationale*: Phenotypic diversity within a species is often greatest between the sexes. Thus, record of the phenotypic sex of the sample can be as important to a sample’s metadata as recording the sampling location. Because accurate metadata is a vital component for myriad genomics applications (Crandall et al., 2023), every possible effort should be made to accurately record the sex of the reference individual. Further, the criteria used for assessing phenotypic sex should also be recorded and published in the metadata for the assembly to prevent downstream issues such as phenotypic/genotypic mismatch in various samples (Boulanger et al., 2014; Carey et al., 2022).

Large-scale community-resource sequencing initiatives should require samples (especially gonadal tissues) from sexed, heterogametic individuals when the sex chromosome system is known. Setting this as a requirement focuses the prioritization of limited resources towards samples that will capture representation of the entire genome in the assembly and reduce the need to re-generate reference sequences, especially for taxa where re-collection is impractical or impossible. Thus, we implore leaders in the genomics field—including ERGA (European Reference Genome Atlas), Darwin Tree of Life (DToL), and EBP (Earth BioGenome Project), among others—to incorporate this recommendation in their sample submission guidelines (Böhne et al., 2024; Lawniczak et al., 2022, 2025).

#### 2. Sequencing

a. *Issue*: Increased repeat content (Figure 3) and sequence dropout (Extended Data Fig. 2, 5) on the sex-limited chromosome is a prevalent occurrence across taxa, causing frequent misorientation of contigs even in otherwise well-supported genome assemblies (e.g. *Dibamus* cf. *smithi* [GCA_046126795.1] and *Podarcis bocagei* [GCA_964188305.1]; **Extended Data Fig. 8**).
b. *Recommendation*: Sequencing depth for PacBio should approach or exceed 20x per haplotype (40x for a diploid genome) and deeper coverage for ONT-only assemblies (Pinto et al., 2026). When possible, ultra-long ONT sequencing should be paired with PacBio to support contig orientation across the genome.
c. *Rationale*: Hemizygosity in the sex-limited region of the sex chromosomes violates the diploid assumption of the assembly graph. This model violation causes predictably worse resolution of this region that is difficult to overcome bioinformatically, and is exacerbated by low coverage. Compounding this challenge, emerging T2T genomics data suggest that sequence composition of non-canonical DNA structures (i.e. non-B DNA, Smeds et al., 2025) on the sex chromosomes (as well as other chromosomes) may necessitate the inclusion of robust UL-ONT data and of multiple long-read sequencing technologies to accurately assemble these regions. Modestly deeper sequencing effort (e.g. from 30x to 40x) can be helpful in preventing these issues by increasing sizes of phase block and helping to resolve repeat-rich areas within hemizygous regions. This is especially important for species with unknown sex chromosome systems, as failure to sufficiently resolve haplotypes can preempt attempts to identify them. In the modern genomics age, sequencing has become exponentially cheaper and faster (Check Hayden, 2014), while costs of sample acquisition, library preparation, human time and expertise have remained relatively stable or increased with inflation. Higher coverage sequencing data consistently produces higher quality results and reduces hands-on time for curators and data analysts.

#### 3. Assembling

a. *Issue*: Misidentification of sex chromosomes across diverse taxa hinders accuracy of downstream analyses (e.g., the rifleman, *Acanthisitta chloris*, Z and W were mis-assigned in original assembly [GCA_016904835.1, corrected in GCA_016904835.3]; the original cape dwarf chamelion, *Bradypodion pumilium* [GCA_047715975.1, corrected in [GCA_047715975.2], and the Southern California legless lizard, *Anniella stebbinsi* [GCA_051312515.1, corrected in GCA_051312515.2] assemblies both misidentified the sex chromosomes by using alignment and assuming orthology to a distant relative that did not have a shared sex chromosome system).
b. *Recommendation*: Assess putative sex chromosomes throughout the assembly process using multiple approaches.

i. Assemble the genome using haplotype-aware settings in Hifiasm (i.e., using HiC or parental trio data).
ii. Scaffold both haplotypes with HiC and use dual/diploid (ploidy-aware) curation, when possible.
iii. Run SCINKD to assess haplotype phasing quality and identify candidate sex chromosomes, complement this approach using alignments to related species with known sex chromosome systems to identify putatively homologous sex chromosomes, when applicable (see Supplemental Results) (Pinto et al., 2026).
iv. Compare per chromosome repeat density between haplotypes to identify chromosomes with elevated repeat content (e.g., Fig 2e, Extended Data Fig. 1e), with sex-limited and sometimes sex-shared chromosomes expected to show higher repeat density than autosomes in most species.
v. Use HalfDeep to validate and detect potential PAR collapse in species with degenerated sex chromosomes (Ko et al., 2026/2026).
vi. Generate whole-genome short-read sequence (WGS) data from at least two individuals of each sex (optimally using gonadal sex) and apply established approaches, such as M/F read depth, F_ST_, π, and k-mer analyses during assembly QC and annotation (Carey et al., 2024; Palmer et al., 2019; Pinto et al., 2022, 2026; Schield et al., 2019).
c. *Rationale*: Reference genomes assembled from older sequencing technologies were largely assembled without graph models and were unable to resolve haplotypes. In these cases, it is often not clear from the metadata how the sex chromosomes were assembled because the alternate pseudohaplotypes are often left unscaffolded. Modern graph-based assemblies bypass these limitations and allow for significant improvements across the whole genome. Assembling both haplotypes ultimately reduces curation time by presenting all relevant data to the curator, allowing for intragenomic analysis of misassemblies and potential regions of interest (Larivière et al. 2026; Pinto et al., 2026). This is especially apparent when assembling sex chromosomes, which do not fit expectations for assembling autosomes; including the presence of homologous regions (PARs), hemizygous sequence, highly repetitive content, and non-B DNA structures. Further, correctly annotating the sex chromosomes at the time of assembly avoids confusion in chromosome numbering, such as in the chorus frog, *Pseudacris triseriata* [GCA_053478255.2], where an updated version was submitted to label chromosome 1 as the sex chromosome pair, but the chromosome names are now nonsequential to avoid relabeling all chromosomes.

#### 4. Annotation

a. *Issue*: The homologous nature of sex chromosomes interferes with gene annotation because the software assumes haploid input sequence. Breaking assumptions introduces diploid orthologs (i.e. in PARs or less differentiated non-PAR regions) as false paralogs or, in the case of mammals, X and Y gametologs are often mislabeled,requiring time-consuming manual curation to resolve (Makova et al., 2024).
b. *Recommendation*: Annotate genes on both haplotypes 1 and 2 independently and merge per-chromosome annotations corresponding to what is present in the reference assembly into a final annotation set.
c. *Rationale*: Most gene annotation pipelines (e.g. NCBI’s Eukaryotic Genome Annotation Pipeline [EGAP] (NCBI - National Center for Biotechnology Information/NLM/NIH, 2024/2026)) assume haploid input sequence. In regions that present as diploid within a genome assembly (i.e., PAR regions and lower divergence areas of the non-PAR—such as recently evolved strata), annotation completeness and consistency can suffer by labeling these false duplicates as paralogs (**Extended Data Fig. 5e**; Makova et al., 2024). Enforcing these regions as haploid (i.e. annotating haplotypes separately) can help avoid these artefacts, producing more comparable gene annotations between sex-shared and sex-limited chromosomes and across taxa.

#### 5. Representing

a. *Issue*: Inconsistent representation of sex chromosomes in genome assemblies hinders reference genome utility by increasing data preprocessing time and fostering misrepresentation of the sex chromosomes in large-scale analyses (e.g., known sex chromosome systems are commonly left unassigned in some taxa, (*Bombina* frog XY systems GCA_027579735.1 (*B. bombina*), GCA_964205295.1 (*B. variegata*) (Nürnberger et al., 2021); or sex chromosomes placed in the non-reference haplotype, e.g. jaguar (*Panthera onca* [GCF_046562885.1, corrected in GCA_046562875.2]).
b. *Recommendation*: For diploid organisms, release: (1) a final reference assembly including all of “haplotype 1”, with autosomes numbered by length, and all sex chromosomes annotated (e.g. X and Y, or X_1_X_2_Y, etc) with the PAR coordinates provided in the assembly comments (allowing for the hard-masking of the PAR on the sex-limited chromosome(s) during analysis) and (2) haplotype 2 with chromosome numbers matching those of haplotype 1. Nothing, aside from foreign contaminants, should be removed from either haplotypes’ assembly. For ploidy greater than diploid, incorporate these guidelines as best fit the data.

i. In cases where sex chromosome differentiation is minuscule and masking the PAR would be generally impractical, genetic differences between sexes can be represented in a standard VCF file format, e.g., a single SNP (Kamiya et al., 2012). We recommend annotating the sex chromosomes in each haplotype and establishing the haplotype containing the sex-shared chromosome as the reference haplotype.
c. *Rationale*: We observe sex chromosomes on a spectrum of differentiation from ancestral autosomal pairs. Including all sex chromosomes in a reference genome assembly is to include representation of the entire genome for all individuals and more readily enables SABV in Biodiversity Genomics. Moreover, masking PARs avoids duplicating representation of identical genomic regions that adversely affect short read mapping and gene annotation (Makova et al., 2024; Pinto et al., 2023; Webster et al., 2019). Downstream users of a given reference genome should consider how the representation of sex chromosomes in the assembly may affect their downstream analyses and how this might interact with the sex of their samples and develop approaches that capture this intersection between bioinformatics and biology (Olney et al., 2020; Webster et al., 2019).

### On the current state of sex chromosome variation across vertebrate genome assemblies

The chromosome-level genome assemblies generated by the VGP can be tremendously impactful for studying sex chromosomes and sex determination. Identifying sex chromosomes not only bolsters genomics research broadly, but can have practical uses for researchers studying individual taxa as model organisms (e.g., Gamble, 2016). The spotted gar (*Lepisosteus oculatus*), for example, cannot be reliably sexed externally based on morphology (Love, 2002), so the only option currently is euthanasia and gonad dissection. In other systems, sex chromosome identification enables conservation measures like captive breeding programs (Purwaningrum et al., 2019). Once sex chromosomes are identified, further work enables genetic sex-specific marker development to sex lab animals non-lethally (e.g. Gamble & Zarkower, 2014). This work is critical because mechanisms determining sex in the >70,000 living vertebrate species vary widely across taxa (Burgin et al., 2025), but the Tree of Sex Database lists known sex determination systems for just 2,145 of these >70,000 species (Jeffries et al., 2025). Furthermore, when birds and mammals are excluded, this leaves only 691 ray-finned fishes, 11 cartilaginous fishes, 173 amphibians, and 593 non-avian reptiles with known sex determination of the 54,068 currently described species in these groups (AmphibiaWeb, 2026; Froese, R & D. Pauly, 2026; Jeffries et al., 2025; Uetz et al., 2023). Thus, there is still significant work to be done to understand known sex determination systems across vertebrates. We are confident that chromosome-level genome assemblies with sufficient sample metadata are a vital tool to facilitate a more comprehensive understanding of the tree of life.

## Methods

### Novel sex chromosome identification

Of the 579 species in the Data Freeze, 180 species had unidentified sex chromosomes (excluding species that do not exhibit GSD). Using methods described in Pinto et al. 2026 (Pinto et al., 2026) and applied in Formenti et al. 2026 (Formenti et al., 2026), we used two complementary methods of sex chromosome validation, SCINKD (Sex Chromosome Identification by Negating Kmer Densities) and HalfDeep (see Supplementary Methods), to analyze 32 species in the VGP Data Freeze with unannotated sex chromosomes and chromosome-level, haplotype-resolved genome assemblies. SCINKD compares k-mer densities within and between haplotypes to then negate all identical k-mers, leaving only hap-mers (haplotype-specific k-mers). Because we expect higher densities of genetic differences on the sex-limited region of heterogametic sex chromosomes (Zhu et al., 2025), isolating regions of high hap-mer density can identify sex chromosomes. We filtered out any unplaced scaffolds to only analyze assembled chromosomes. Using data visualizations outlined by SCINKD (Pinto et al., 2026) (https://github.com/DrPintoThe2nd/SCINKD), we identified outlier assembled chromosomes with an abundance or dearth of hap-mers that did not appear to be the result of assembly errors in 14 species (Supplementary Table 1). We then generated all-versus-all pairwise whole genome alignments to align the haplotypes of each species using minimap2 (Li, 2018) and created visualizations of each chromosome alignment using the R package SVbyEye (Porubsky et al., 2025). For all comparative analyses, we used the VGP ROADIES v1.1.16b tree (https://github.com/VGP/vgp-trees/tree/main/phase-1).

### HalfDeep For Sex Chromosome Assignment Validation

For cases where the alternate haplotype was not assembled to chromosome-level or was not phased, we used HalfDeep (https://github.com/makovalab-psu/HalfDeep), a method to calculate haploid-level sequencing depth across representative haploid assemblies generated from diploid individuals. Briefly, PacBio reads were mapped to the representative haplotype assembly using minimap2 (Li, 2018), with the “map-hifi” preset for HiFi reads and the “map-pb” preset for CLR reads. Per-base read depth was then calculated using “samtools depth -Q 1”. HalfDeep used GenoDSP (https://github.com/rsharris/genodsp) to smooth read depth by averaging across 1-kb windows, calculate genome-wide depth percentiles, and identify half-depth intervals. The haploid-depth range was defined by halving the 40th and 60th percentiles of the genome-wide sequencing depth distribution, which were used as the lower and upper bounds, respectively. The 1-kb windows within this range were marked as candidate half-depth bases. HalfDeep then calculated the proportion of candidate half-depth 1-kb windows within each 100-kb window, retained 100-kb windows with a proportion greater than 10%, and closed gaps up to 500 kb between retained intervals.

We applied HalfDeep to assemblies for 578 species (excluding *Ambystoma mexicanum*) in order to validate sex chromosome assignments by detecting chromosomes with regions exhibiting haploid-level sequencing depth in heterogametic individuals (see scripts at (Ko et al., 2026/2026)). For each species, chromosome-wide HalfDeep proportions were calculated as the fraction of regions exhibiting haploid-level depth. This data was used to validate sex chromosome assignment, including putatively unannotated sex chromosomes and to investigate PAR dropout.

### Repeat Analyses

To examine repeat content and density on vertebrate sex chromosomes, we downloaded repeat annotations for all 579 species in the data freeze from GenArk in the UCSC Genome Browser (Clawson et al., 2023). We calculated the percentage of each autosome and sex chromosome (including any unlocalized scaffolds) occupied by repetitive sequence using bedops (Neph et al., 2012), bedtools (Quinlan & Hall, 2010), and custom Python scripts (Gable & Jackson, 2025/2026). We also calculated the percentage occupied by 10 main repeat types and TE superfamilies within these types: LINEs (long interspersed nuclear elements) and PLEs (Penelope elements), SINEs (short interspersed nuclear elements), LTR (long terminal repeats) retrotransposons, DNA transposons, RC (rolling circles), structural RNAs, low complexity regions, satellites, and simple repeats, and unclassified (“Unknown”) repeats. To account for differences in quality of sex chromosome assembly and repeat annotation in these regions we applied filtering steps outlined in Supplemental Methods.

With these repeats-per-chromosome densities, we conducted permutation tests to determine whether sex chromosome repeat densities are significantly different from autosomal densities. First, for each species we calculated the median autosomal repeat density for each repeat category. We then calculated a median difference statistic (i.e., effect size) we will call effect size Δ, which is the difference of the sex chromosome repeat density and the autosomal median density. Then, we performed permutation tests to randomly assign a sex chromosome and autosomes for each permutation, with a null hypothesis that any chromosomal repeat density could be the sex chromosome density. We conducted 2,000 permutations per sex chromosome and performed Benjamini & Hochberg p-value correction (Benjamini & Hochberg, 1995) for multiple testing. To test whether species-level differences in sex chromosome repeat densities are consistent across taxonomic groups, we used our permutation test results to calculate directional Stouffer’s Z statistics for mammals, birds, squamates, ray-finned fishes, and cartilaginous fishes. We again performed Benjamini & Hochberg p-value correction (Benjamini & Hochberg, 1995) for multiple testing.

#### Calculating Repeat Density in PARs vs Sex-Limited Regions

With our inferred PAR boundaries, we estimated the repeat density in the PAR and sex-limited region of the sex-shared chromosomes in 60 bird and mammal species with assembled PARs (see GitHub repo). We calculated the autosomal repeat density using all assembled autosomes and unlocalized autosomal scaffolds for comparison. To visualize hotspots of repeat density along the sex-shared chromosome, we also calculated repeat density of the PAR, non-PAR, and autosome 1 in 25 kbp windows.

#### Estimating TE Activity on Sex Chromosomes

To estimate relative amounts of recent activity of TEs, we generated repeat landscapes of five categories of mobile elements on autosomal regions, sex-shared chromosomes, and sex-limited chromosomes for each species with heterogametic sex chromosomes assigned. The categories used include LINEs/PLEs, SINEs, LTRs, DNA transposons, and a total category of all TEs. We excluded non-mobile repeat types (e.g., satellites, low complexity regions, simple repeats, structural RNAs) that do not originate from a single ancestral copy, and any unclassified repeats. Analyses of each genomic region (autosomal, sex-shared chromosome, sex-limited chromosome) were limited to the assembled chromosomes plus any unlocalized scaffolds. We used the K2P divergence estimate from RepeatMasker annotations as a proxy for repeat activity. To filter out genomes with lower quality sex-limited chromosome assemblies, we filtered out 9 reference assemblies with sex-limited chromosomes <4Mbp, most of which were sequenced using older PacBio CLR technology (see **Supplementary Table 1**). We then compared the landscapes of recently active elements between each of the three genomic regions at <5%, <10%, and <15% divergence using paired Wilcoxon tests implemented in R with Benjamini & Hochberg p-value correction (Benjamini & Hochberg, 1995) for multiple testing. We tested differences in estimated activity for all TEs as well as each of the four subclasses for 212 species with assigned heterogametic sex chromosomes and repeat annotations available.

### Pseudoautosomal boundary assessment

To curate a dataset of high-quality PAR assemblies for analysis, we first screened all genomes with identified sex chromosomes for correct assembly of the PAR. We first assessed a feature that we refer to as PAR collapse, where the PAR is assembled to only one of the two sex chromosomes. In such cases, the read mapping depth will be twice what is expected if both PARs were assembled. Using HalfDeep, we assessed genomic read depth profiles across each sex chromosome and identified terminal segments with read depth consistent with reads from unassembled PAR homologs mapping to the retained counterpart on another sex chromosome. Genomes with evidence of PAR collapse were excluded from downstream analysis (Supplementary Table XX). Next, to assess cases where a PAR was assembled but not added to either sex chromosome, we curated lists of putatively conserved PAR genes across each clade, and extracted fasta files of each gene from reference genomes for each clade using gene coordinates from the NCBI annotations (birds: *Taeniopygia guttata*; GCF_048771995.1; *Colius striatus*; GCF_028858725.1; mammals: *Homo sapiens*; GCF_009914755.1) and used blastn (-max_target_seqs 5, -evalue 1e-20) to identify locations of orthologous conserved PAR genes in each genome. Genomes with all PAR genes found on non-sex chromosomes or on non-terminal ends of the sex chromosomes were further investigated for potential PAR misassembly using Hi-C interaction maps, and five were excluded from downstream analyses (**Extended Data Figure 6**).

For the remaining 41 mammalian and 34 avian genomes, we aligned the sex-limited chromosome(s) to the sex-shared chromosome(s) (e.g. Y-to-X and W-to-Z) using minimap2 (Li, 2018). To infer the PAR boundary we: (1) filtered the pairwise alignments to isolate contiguous regions of alignment between the sex chromosomes that were at least 10 kb in length with >98.5% shared sequence identity using paftools (Li, 2018), (2) classified 10-kb blocks as putative PAR sequence when adjacent blocks were separated by gaps of less than 1 Mb; and (3) inferred the distal PAR boundary as the end of the final aligned block. The siamang gibbon, *Symphalangus syndactylus*, had a single window at the distal end of the X-PAR aligned to the non-PAR end of the Y chromosome, and we therefore excluded that window from the inferred PAR.

## Data Availability

We downloaded the genome assemblies for 579 species in the VGP Phase I data freeze from the National Center for Biotechnology Information (NCBI) (Sayers et al., 2022), grouped under the VGP umbrella NCBI BioProject PRJNA489243 with specific accession numbers listed in **Supplementary Table 1**. We also downloaded translated protein and annotation files for 39 species from NCBI RefSeq (O’Leary et al., 2016). Information regarding sex determination, sex chromosome system, and karyotype was sourced from either the Tree of Sex (ToS) database (Jeffries et al., 2025), or relevant literature sources listed in **Supplementary Table 1** in cases where no entry in ToS existed.

## Code Availability

All scripts can be found in the corresponding GitHub repositories https://github.com/dannyjackson/SexChromosomeVGP. HalfDeep is available at https://github.com/makovalab-psu/HalfDeep, and the analysis pipeline used in this study is available at https://github.com/makovalab-psu/halfdeep-vgp-sexchr. Scripts used to generate analyses for cartilaginous fishes can be found at https://github.com/AdrianSHL/VGPCompanionSexChromSharks/. Analyses were completed using the computational resources of the National Institute of Health HPC Biowulf cluster (https://hpc.nih.gov), Arizona State University’s Sol and Phx clusters, and the Roar Core Facility of Penn State Institute for Computational and Data Sciences.

## Author Information

## Acknowledgements

The authors acknowledge Nil Mu and Research Computing at Arizona State University for providing high performance computing resources that have contributed to the research results reported within this paper. The authors thank Harris Lewin for helpful comments. This research was supported by the Intramural Research Program of the National Institutes of Health (NIH). The contributions of the NIH author(s) are considered Works of the United States Government. The findings and conclusions presented in this paper are those of the author(s) and do not necessarily reflect the views of the NIH or the U.S. Department of Health and Human Services. This work utilized the computational resources of the NIH HPC Biowulf cluster (https://hpc.nih.gov).

## Contributions

Project conception: SMG, DJ, BK, KDM, BJP, MAW

Computational analysis: SMG, DJ, BK, BJP

Manuscript drafting: SMG, DJ, BJP, MAW

Manuscript editing: All authors

## Additional Information

### Extended data figures and tables

### Supplementary Note

#### Supplementary Tables

Supplementary Table 1

Supplementary Table 2

Note all tables are also available in TSV format in the corresponding GitHub repository.

## References

Antipov, D., Rautiainen, M., Nurk, S., Walenz, B. P., Solar, S. J., Phillippy, A. M., & Koren, S. (2025). Verkko2 integrates proximity-ligation data with long-read De Bruijn graphs for efficient telomere-to-telomere genome assembly, phasing, and scaffolding. Genome Research, 35(7), 1583–1594. 10.1101/gr.280383.124

Bellott, D. W., Skaletsky, H., Hughes, J. F., Brown, L. G., Pyntikova, T., Cho, T.-J., Koutseva, N., Zaghlul, S., Kizghin, D., Mendoza, M., Raudsepp, T., Dugan, S., Khan, Z., Wang, Q., Watt, J., Worley, K. C., Scherer, S., Muzny, D. M., Gibbs, R. A., & Page, D. C. (2025). The SHR/Akr Y chromosome reveals repeated turnover of the rat pseudoautosomal region. Genomics. 10.1101/2025.05.28.656580

Bellott, D. W., Skaletsky, H., Pyntikova, T., Mardis, E. R., Graves, T., Kremitzki, C., Brown, L. G., Rozen, S., Warren, W. C., Wilson, R. K., & Page, D. C. (2010). Convergent evolution of chicken Z and human X chromosomes by expansion and gene acquisition. Nature, 466(7306), 612–616. 10.1038/nature09172

Benham, P. M., Cicero, C., Escalona, M., Beraut, E., Fairbairn, C., Marimuthu, M. P. A., Nguyen, O., Sahasrabudhe, R., King, B. L., Thomas, W. K., Kovach, A. I., Nachman, M. W., & Bowie, R. C. K. (2024). Remarkably High Repeat Content in the Genomes of Sparrows: The Importance of Genome Assembly Completeness for Transposable Element Discovery. Genome Biology and Evolution, 16(4), evae067. 10.1093/gbe/evae067

Benjamini, Y., & Hochberg, Y. (1995). Controlling the False Discovery Rate: A Practical and Powerful Approach to Multiple Testing. Journal of the Royal Statistical Society Series B: Statistical Methodology, 57(1), 289–300. 10.1111/j.2517-6161.1995.tb02031.x

Bista, B., González-Rodelas, L., Álvarez-González, L., Wu, Z., Montiel, E. E., Lee, L. S., Badenhorst, D. B., Radhakrishnan, S., Literman, R., Navarro-Dominguez, B., Iverson, J. B., Orozco-Arias, S., González, J., Ruiz-Herrera, A., & Valenzuela, N. (2024). De novo genome assemblies of two cryptodiran turtles with ZZ/ZW and XX/XY sex chromosomes provide insights into patterns of genome reshuffling and uncover novel 3D genome folding in amniotes. Genome Research, 34(10), 1553–1569. 10.1101/gr.279443.124

Boulanger, L., Pannetier, M., Gall, L., Allais-Bonnet, A., Elzaiat, M., Le Bourhis, D., Daniel, N., Richard, C., Cotinot, C., Ghyselinck, N. B., & Pailhoux, E. (2014). FOXL2 Is a Female Sex-Determining Gene in the Goat. Current Biology, 24(4), 404–408. 10.1016/j.cub.2013.12.039

Carey, S. B., Aközbek, L., Lovell, J. T., Jenkins, J., Healey, A. L., Shu, S., Grabowski, P., Yocca, A., Stewart, A., Jones, T., Barry, K., Rajasekar, S., Talag, J., Scutt, C., Lowry, P. P., Munzinger, J., Knox, E. B., Soltis, D. E., Soltis, P. S., … Harkess, A. (2024). ZW sex chromosome structure in Amborella trichopoda. Nature Plants, 10(12), 1944–1954. 10.1038/s41477-024-01858-x

Carey, S. B., Lovell, J. T., Jenkins, J., Leebens-Mack, J., Schmutz, J., Wilson, M. A., & Harkess, A. (2022). Representing sex chromosomes in genome assemblies. Cell Genomics, 2(5), 100132. 10.1016/j.xgen.2022.100132

Cheng, H., Jarvis, E. D., Fedrigo, O., Koepfli, K.-P., Urban, L., Gemmell, N. J., & Li, H. (2022). Haplotype-resolved assembly of diploid genomes without parental data. Nature Biotechnology, 40(9), 1332–1335. 10.1038/s41587-022-01261-x

Clawson, H., Lee, B. T., Raney, B. J., Barber, G. P., Casper, J., Diekhans, M., Fischer, C., Gonzalez, J. N., Hinrichs, A. S., Lee, C. M., Nassar, L. R., Perez, G., Wick, B., Schmelter, D., Speir, M. L., Armstrong, J., Zweig, A. S., Kuhn, R. M., Kirilenko, B. M., … Haeussler, M. (2023). GenArk: Towards a million UCSC genome browsers. Genome Biology, 24(1), 217. 10.1186/s13059-023-03057-x

Delanoue, R., Clot, C., Leray, C., Pihl, T., & Hudry, B. (2023). Y chromosome toxicity does not contribute to sex-specific differences in longevity. Nature Ecology & Evolution, 7(8), 1245–1256. 10.1038/s41559-023-02089-7

Dufresnes, C., & Crochet, P.-A. (2022). Sex chromosomes as supergenes of speciation: Why amphibians defy the rules? Philosophical Transactions of the Royal Society B, 377(1856), 20210202. 10.1098/rstb.2021.0202

Formenti, G., Absolon, D. E., Abueg, L. A. L., Ackerman, F., Al-Ajli, F. O., Aleixo, A., Antunes, A., Arcila, D., Audet, J.-N., Balacco, J. R., Beavan, A. J. S., Belov, K., Betancur-R., R., Bidwell, S. L., Biegler, M. T., Bista, I., Blaxter, M., Boyer, K., Braasch, I., … Vertebrate Genomes Project Consortium Phase I. (2026). The Vertebrate Genomes Project Phase I: A global reference genome resource. Genomics. 10.64898/2026.06.24.732306

Fridolfsson, A.-K., Cheng, H., Copeland, N. G., Jenkins, N. A., Liu, H.-C., Raudsepp, T., Woodage, T., Chowdhary, B., Halverson, J., & Ellegren, H. (1998). Evolution of the avian sex chromosomes from an ancestral pair of autosomes. Proceedings of the National Academy of Sciences, 95(14), 8147–8152. 10.1073/pnas.95.14.8147

Gable, S. M., & Jackson, D. (2026). Dannyjackson/SexChromosomeVGP [R]. https://github.com/dannyjackson/SexChromosomeVGP (Original work published 2025)

Gable, S. M., Mendez, J. M., Bushroe, N. A., Wilson, A., Byars, M. I., & Tollis, M. (2023). The State of Squamate Genomics: Past, Present, and Future of Genome Research in the Most Speciose Terrestrial Vertebrate Order. Genes, 14(7), 1387. 10.3390/genes14071387

Galbraith, J. D., Kortschak, R. D., Suh, A., & Adelson, D. L. (2021). Genome Stability Is in the Eye of the Beholder: CR1 Retrotransposon Activity Varies Significantly across Avian Diversity. Genome Biology and Evolution, 13(12), evab259. 10.1093/gbe/evab259

Gamble, T., & Zarkower, D. (2014). Identification of sex specific molecular markers using restriction site associated DNA sequencing. Molecular Ecology Resources, 14(5), 902–913. 10.1111/1755-0998.12237

Genereux, D. P., Serres, A., Armstrong, J., Johnson, J., Marinescu, V. D., Murén, E., Juan, D., Bejerano, G., Casewell, N. R., Chemnick, L. G., Damas, J., Di Palma, F., Diekhans, M., Fiddes, I. T., Garber, M., Gladyshev, V. N., Goodman, L., Haerty, W., Houck, M. L., … Zoonomia Consortium. (2020). A comparative genomics multitool for scientific discovery and conservation. Nature, 587(7833), Article 7833. 10.1038/s41586-020-2876-6

Goubert, C., Craig, R. J., Bilat, A. F., Peona, V., Vogan, A. A., & Protasio, A. V. (2022). A beginner’s guide to manual curation of transposable elements. Mobile DNA, 13(1), 7. 10.1186/s13100-021-00259-7

Graves, J. A. M. (2006). Sex Chromosome Specialization and Degeneration in Mammals. Cell, 124(5), 901–914. 10.1016/j.cell.2006.02.024

Howe, K., Agius, D. R., Alioto, T., Aury, J.-M., Biello, R., Blaxter, M., Brown, M. W., Brown, T., Burriel-Carranza, B., Cheng, H., Copetti, D., Correard, S., Cruz, F., Davis, P., Denisova, A., Formenti, G., Galante, P. A. F., Howard, C., Jaron, K. S., … Durbin, R. (2026). Generating eukaryotic reference genome assemblies: Earth BioGenome Project quality standards and recommendations (arXiv:2610.03075v1). ArXiv.

Kamiya, T., Kai, W., Tasumi, S., Oka, A., Matsunaga, T., Mizuno, N., Fujita, M., Suetake, H., Suzuki, S., Hosoya, S., Tohari, S., Brenner, S., Miyadai, T., Venkatesh, B., Suzuki, Y., & Kikuchi, K. (2012). A Trans-Species Missense SNP in Amhr2 Is Associated with Sex Determination in the Tiger Pufferfish, Takifugu rubripes (Fugu). PLOS Genetics, 8(7), e1002798. 10.1371/journal.pgen.1002798

Ko, B., Makova, K. D., & Harris, R. S. (2026). HalfDeep [Shell]. makovalab-psu. https://github.com/makovalab-psu/halfdeep-vgp-sexchr (Original work published 2026)

Koga, A., Hirai, Y., Hara, T., & Hirai, H. (2012). Repetitive sequences originating from the centromere constitute large-scale heterochromatin in the telomere region in the siamang, a small ape. Heredity, 109(3), 180–187. 10.1038/hdy.2012.28

Lahn, B. T., & Page, D. C. (1999). Four Evolutionary Strata on the Human X Chromosome. Science, 286(5441), 964–967. 10.1126/science.286.5441.964

Lee, S.-H., Fedrigo, O., Soler-Clavel, L., Humble, E., Lesturgie, P., Balacco, J., O’Toole, B., Mountcastle, J., Haase, B., Brajuka, N., Jain, N., Tracey, A., Absolon, D. E., Pelan, S., Pointon, D.-L., Wood, J. M. D., Rhie, A., Macqueen, D. J., Howe, K., … Naylor, G. J. P. (2025). Insights into the Evolution of Ancient Shark and Ray Sex Chromosomes (p. 2025.02.26.637739). bioRxiv. 10.1101/2025.02.26.637739

Li, H. (2018). Minimap2: Pairwise alignment for nucleotide sequences. Bioinformatics, 34(18), 3094–3100. 10.1093/bioinformatics/bty191

Love, J. W. (2002). Sexual Dimorphism in Spotted Gar Lepisosteus oculatus from Southeastern Louisiana. The American Midland Naturalist, 147(2), 393–399. 10.1674/0003-0031(2002)147%5B0393:SDISGL%5D2.0.CO;2

Makova, K. D., Pickett, B. D., Harris, R. S., Hartley, G. A., Cechova, M., Pal, K., Nurk, S., Yoo, D., Li, Q., Hebbar, P., McGrath, B. C., Antonacci, F., Aubel, M., Biddanda, A., Borchers, M., Bornberg-Bauer, E., Bouffard, G. G., Brooks, S. Y., Carbone, L., … Phillippy, A. M. (2024). The complete sequence and comparative analysis of ape sex chromosomes. Nature, 630(8016), 401–411. 10.1038/s41586-024-07473-2

Marín-Gual, L., Hogg, C. J., Chang, J. K., Pask, A. J., Renfree, M. B., Waters, P. D., & Ruiz-Herrera, A. (2025). Meiotic dynamics in a unique Australian marsupial provide new insights into the evolution of neo-sex chromosomes in the early stages of differentiation. Frontiers in Cell and Developmental Biology, 13. 10.3389/fcell.2025.1562403

Mazzoleni, S., Augstenová, B., Clemente, L., Auer, M., Fritz, U., Praschag, P., Protiva, T., Velenský, P., Kratochvíl, L., & Rovatsos, M. (2019). Turtles of the genera Geoemyda and Pangshura (Testudines: Geoemydidae) lack differentiated sex chromosomes: the end of a 40-year error cascade for Pangshura. PeerJ, 7, e6241. 10.7717/peerj.6241

Muller, H. J. (1918). GENETIC VARIABILITY, TWIN HYBRIDS AND CONSTANT HYBRIDS, IN A CASE OF BALANCED LETHAL FACTORS. Genetics, 3(5), 422–499. 10.1093/genetics/3.5.422

Nachtigall, P. G., Nystrom, G. S., Broussard, E. M., Wray, K. P., Junqueira-de-Azevedo, I. L. M., Parkinson, C. L., Margres, M. J., & Rokyta, D. R. (2025). A Segregating Structural Variant Defines Novel Venom Phenotypes in the Eastern Diamondback Rattlesnake. Molecular Biology and Evolution, 42(4), msaf058. 10.1093/molbev/msaf058

NCBI - National Center for Biotechnology Information/NLM/NIH. (2026). Ncbi/egapx [Nextflow]. https://github.com/ncbi/egapx (Original work published 2024)

Neph, S., Kuehn, M. S., Reynolds, A. P., Haugen, E., Thurman, R. E., Johnson, A. K., Rynes, E., Maurano, M. T., Vierstra, J., Thomas, S., Sandstrom, R., Humbert, R., & Stamatoyannopoulos, J. A. (2012). BEDOPS: High-performance genomic feature operations. Bioinformatics, 28(14), 1919–1920. 10.1093/bioinformatics/bts277

Nguyen, A. H., & Bachtrog, D. (2021). Toxic Y chromosome: Increased repeat expression and age-associated heterochromatin loss in male Drosophila with a young Y chromosome. PLOS Genetics, 17(4), e1009438. 10.1371/journal.pgen.1009438

Niwa, T., Uno, Y., Ohishi, Y., Kadota, M., Aburatani, N., Kiyatake, I., Katooka, D., Yorozu, M., Tsuzuki, N., Toyoda, A., Takagi, W., Nakamura, M., & Kuraku, S. (2025). Sharks and rays have the oldest vertebrate sex chromosome with unique sex determination mechanisms. Proceedings of the National Academy of Sciences, 122(30), e2513676122. 10.1073/pnas.2513676122

Nurk, S., Koren, S., Rhie, A., Rautiainen, M., Bzikadze, A. V., Mikheenko, A., Vollger, M. R., Altemose, N., Uralsky, L., Gershman, A., Aganezov, S., Hoyt, S. J., Diekhans, M., Logsdon, G. A., Alonge, M., Antonarakis, S. E., Borchers, M., Bouffard, G. G., Brooks, S. Y., … Phillippy, A. M. (2022). The complete sequence of a human genome. Science, 376(6588), 44–53. 10.1126/science.abj6987

Nürnberger, B., Baird, S. J. E., Čížková, D., Bryjová, A., Mudd, A. B., Blaxter, M. L., & Szymura, J. M. (2021). A dense linkage map for a large repetitive genome: Discovery of the sex-determining region in hybridizing fire-bellied toads ( Bombina bombina and Bombina variegata). G3 Genes|Genomes|Genetics, 11(12), jkab286. 10.1093/g3journal/jkab286

Olney, K. C., Brotman, S. M., Andrews, J. P., Valverde-Vesling, V. A., & Wilson, M. A. (2020). Reference genome and transcriptome informed by the sex chromosome complement of the sample increase ability to detect sex differences in gene expression from RNA-Seq data. Biology of Sex Differences, 11(1), 42. 10.1186/s13293-020-00312-9

Palmer, D. H., Rogers, T. F., Dean, R., & Wright, A. E. (2019). How to identify sex chromosomes and their turnover. Molecular Ecology, 28(21), 4709–4724. 10.1111/mec.15245

Peona, V., Palacios-Gimenez, O. M., Blommaert, J., Liu, J., Haryoko, T., Jønsson, K. A., Irestedt, M., Zhou, Q., Jern, P., & Suh, A. (2021). The avian W chromosome is a refugium for endogenous retroviruses with likely effects on female-biased mutational load and genetic incompatibilities. Philosophical Transactions of the Royal Society B: Biological Sciences, 376(1833), 20200186. 10.1098/rstb.2020.0186

Pinto, B. J., Gable, S. M., Keating, S. E., Smith, C. H., Gamble, T., Nielsen, S. V., & Wilson, M. A. (2026). Sex chromosome identification and genome curation from a single individual with SCINKD. Molecular Biology and Evolution, 43(4), msag067. 10.1093/molbev/msag067

Pinto, B. J., Gamble, T., Smith, C. H., & Wilson, M. A. (2023). A lizard is never late: Squamate genomics as a recent catalyst for understanding sex chromosome and microchromosome evolution. Journal of Heredity, esad023. 10.1093/jhered/esad023

Pinto, B. J., Keating, S. E., Nielsen, S. V., Scantlebury, D. P., Daza, J. D., & Gamble, T. (2022). Chromosome-Level Genome Assembly Reveals Dynamic Sex Chromosomes in Neotropical Leaf-Litter Geckos (Sphaerodactylidae: Sphaerodactylus). Journal of Heredity, 113(3), 272–287. 10.1093/jhered/esac016

Porubsky, D., Guitart, X., Yoo, D., Dishuck, P. C., Harvey, W. T., & Eichler, E. E. (2025). SVbyEye: A visual tool to characterize structural variation among whole-genome assemblies. Bioinformatics, 41(6), btaf332. 10.1093/bioinformatics/btaf332

Quinlan, A. R., & Hall, I. M. (2010). BEDTools: A flexible suite of utilities for comparing genomic features. Bioinformatics, 26(6), 841–842. 10.1093/bioinformatics/btq033

Raudsepp, T., & Chowdhary, B. P. (2015). The Eutherian Pseudoautosomal Region. Cytogenetic and Genome Research, 147(2–3), 81–94. 10.1159/000443157

Ross, M. T., Grafham, D. V., Coffey, A. J., Scherer, S., McLay, K., Muzny, D., Platzer, M., Howell, G. R., Burrows, C., Bird, C. P., Frankish, A., Lovell, F. L., Howe, K. L., Ashurst, J. L., Fulton, R. S., Sudbrak, R., Wen, G., Jones, M. C., Hurles, M. E., … Bentley, D. R. (2005). The DNA sequence of the human X chromosome. Nature, 434(7031), 325–337. 10.1038/nature03440

Rovatsos, M., Galoyan, E., Spangenberg, V., Vassilieva, A., & Kratochvíl, L. (2022). XX/XY sex chromosomes in a blind lizard (Dibamidae): Towards understanding the evolution of sex determination in squamates. Journal of Evolutionary Biology, 35(12), 1791–1796. 10.1111/jeb.14123

Rovatsos, M., Vukić, J., Lymberakis, P., & Kratochvíl, L. (2015). Evolutionary stability of sex chromosomes in snakes. Proceedings of the Royal Society B: Biological Sciences, 282(1821), 20151992. 10.1098/rspb.2015.1992

Schield, D. R., Card, D. C., Hales, N. R., Perry, B. W., Pasquesi, G. M., Blackmon, H., Adams, R. H., Corbin, A. B., Smith, C. F., Ramesh, B., Demuth, J. P., Betrán, E., Tollis, M., Meik, J. M., Mackessy, S. P., & Castoe, T. A. (2019). The origins and evolution of chromosomes, dosage compensation, and mechanisms underlying venom regulation in snakes. Genome Research, 29(4), 590–601. 10.1101/gr.240952.118

Schield, D. R., Perry, B. W., Card, D. C., Pasquesi, G. I. M., Westfall, A. K., Mackessy, S. P., & Castoe, T. A. (2022). The Rattlesnake W Chromosome: A GC-Rich Retroelement Refugium with Retained Gene Function Across Ancient Evolutionary Strata. Genome Biology and Evolution, 14(9), evac116. 10.1093/gbe/evac116

Smeds, L., Kamali, K., Kejnovská, I., Kejnovský, E., Chiaromonte, F., & Makova, K. D. (2025). Non-canonical DNA in human and other ape telomere-to-telomere genomes. Nucleic Acids Research, 53(7), gkaf298. 10.1093/nar/gkaf298

Smeds, L., Kawakami, T., Burri, R., Bolivar, P., Husby, A., Qvarnström, A., Uebbing, S., & Ellegren, H. (2014). Genomic identification and characterization of the pseudoautosomal region in highly differentiated avian sex chromosomes. Nature Communications, 5(1), 5448. 10.1038/ncomms6448

Sniegowski, P. D., & Charlesworth, B. (1994). Transposable element numbers in cosmopolitan inversions from a natural population of Drosophila melanogaster. Genetics, 137(3), 815–827. 10.1093/genetics/137.3.815

Suh, A., Smeds, L., & Ellegren, H. (2018). Abundant recent activity of retrovirus-like retrotransposons within and among flycatcher species implies a rich source of structural variation in songbird genomes. Molecular Ecology, 27(1), 99–111. 10.1111/mec.14439

Sultanova, Z., Downing, P. A., & Carazo, P. (2023). Genetic sex determination, sex chromosome size and sex specific lifespans across tetrapods. Journal of Evolutionary Biology, 36(2), 480–494. 10.1111/jeb.14130

Ventura, M., Catacchio, C. R., Alkan, C., Marques-Bonet, T., Sajjadian, S., Graves, T. A., Hormozdiari, F., Navarro, A., Malig, M., Baker, C., Lee, C., Turner, E. H., Chen, L., Kidd, J. M., Archidiacono, N., Shendure, J., Wilson, R. K., & Eichler, E. E. (2011). Gorilla genome structural variation reveals evolutionary parallelisms with chimpanzee. Genome Research, 21(10), 1640–1649. 10.1101/gr.124461.111

Wang, J., Tao, W., Kocher, T. D., & Wang, D. (2024). Sex chromosome turnover and biodiversity in fishes. Journal of Genetics and Genomics, 51(12), 1351–1360. 10.1016/j.jgg.2024.08.008

Webster, T. H., Couse, M., Grande, B. M., Karlins, E., Phung, T. N., Richmond, P. A., Whitford, W., & Wilson, M. A. (2019). Identifying, understanding, and correcting technical artifacts on the sex chromosomes in next-generation sequencing data. GigaScience, 8(7), giz074. 10.1093/gigascience/giz074

Wilson-Sayres, M. A., Venditti, C., Pagel, M., & Makova, K. D. (2011). DO VARIATIONS IN SUBSTITUTION RATES AND MALE MUTATION BIAS CORRELATE WITH LIFE-HISTORY TRAITS? A STUDY OF 32 MAMMALIAN GENOMES: LIFE HISTORY TRAITS AND GENOME EVOLUTION. Evolution, 65(10), 2800–2815. 10.1111/j.1558-5646.2011.01337.x

Zhou, Q., Zhang, J., Bachtrog, D., An, N., Huang, Q., Jarvis, E. D., Gilbert, M. T. P., & Zhang, G. (2014). Complex evolutionary trajectories of sex chromosomes across bird taxa. Science, 346(6215), 1246338. 10.1126/science.1246338

Zhu, Z., Dobry, J., Wapstra, E., Zhou, Q., & Ezaz, T. (2026). Gene traffic mediated by transposable elements shaped the dynamic evolution of ancient sex chromosomes of varanid lizard. Journal of Genetics and Genomics, 53(3), 497–509. 10.1016/j.jgg.2025.08.002

Zhu, Z., Younas, L., & Zhou, Q. (2025). Evolution and regulation of animal sex chromosomes. Nature Reviews Genetics, 26(1), 59–74. 10.1038/s41576-024-00757-3

