## Extended Data Figures 1-9 for "Sex chromosome variation across 500 million years of vertebrate evolution"



Extended Data Figure 1: Trumpetfish candidate sex chromosome system and bioinformatically sexed sample. 2

Extended Data Figure 2. Female-to-male ratios of genomic sequence remapping depth in cartilaginous fish. 3

Extended Data Figure 3. Repeat density across taxonomic groups 5

Extended Data Figure 4: Linear regression and PGLS of repeat density vs. sex chromosome length and ratio 7

Extended Data Figure 5. Forms of PAR misassembly and supporting evidence. 9

Extended Data Figure 6. Repeat densities across pseudoautosomal (PAR) and non-PAR regions. 11

Extended Data Figure 7: Cases of ambiguous results from SCINKD 12

Extended Data Figure 8: Example taxa lacking sex metadata with candidate sex chromosomes. 13

Extended Data Figure 9: Exemplar cases of unresolved sex chromosome orientation 15

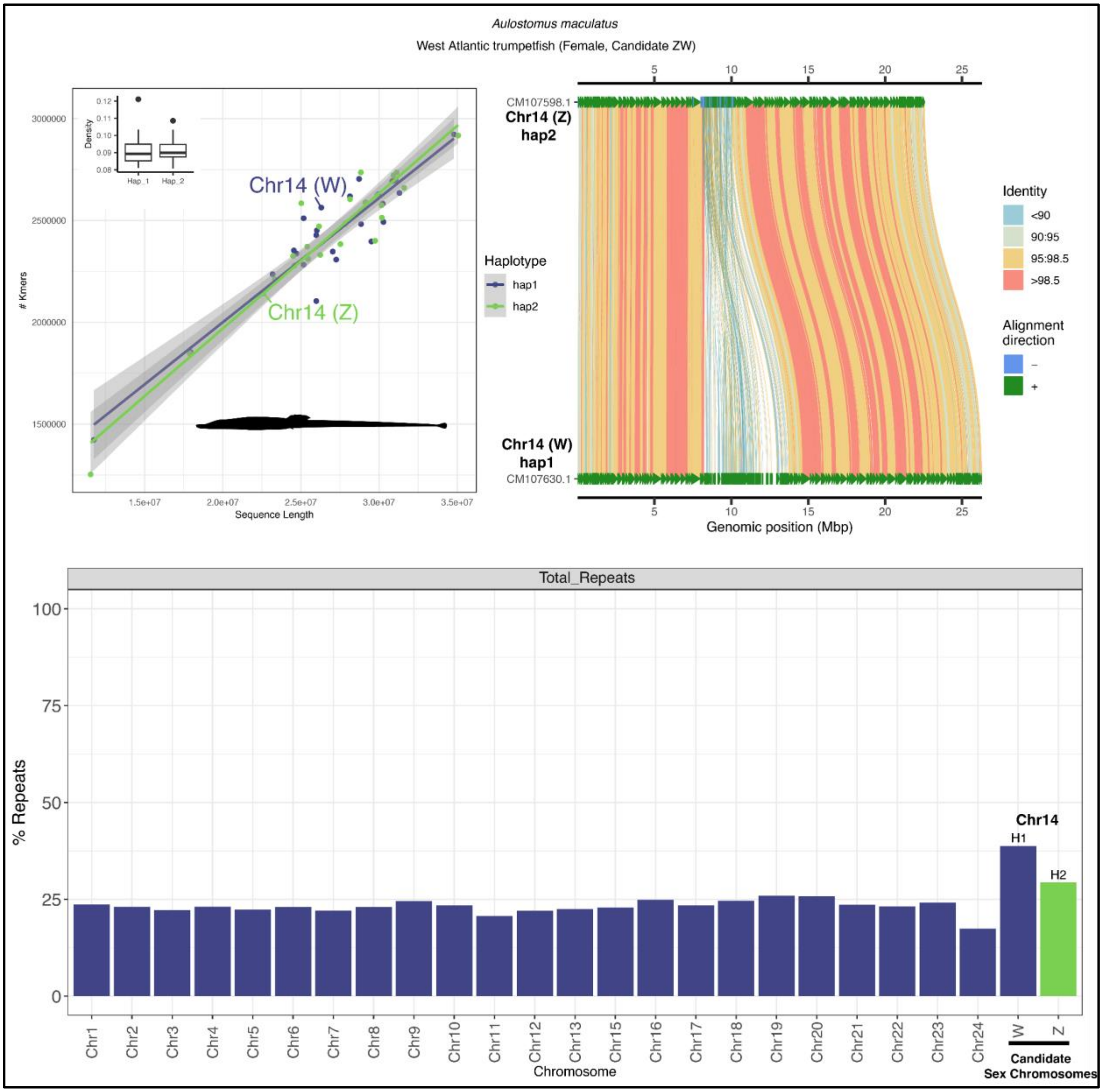


#### Extended Data Figure 1: Trumpetfish candidate sex chromosome system and bioinformatically sexed sample.

(a) SCINKD dot plot with autosomal trend line for haplotype 1 (blue) and haplotype 2 (green) of *A. maculatus* showing chromosome 14 outlier. (b) SVbyEye plot of candidate W and Z minimap2 pairwise alignment (chromosome 14) showing putative differentiation on the candidate W chromosome. (c) Bar chart showing repeat density (%) of each chromosome in the *A. maculatus* genome with elevated densities on candidate W and Z labeled on the right.

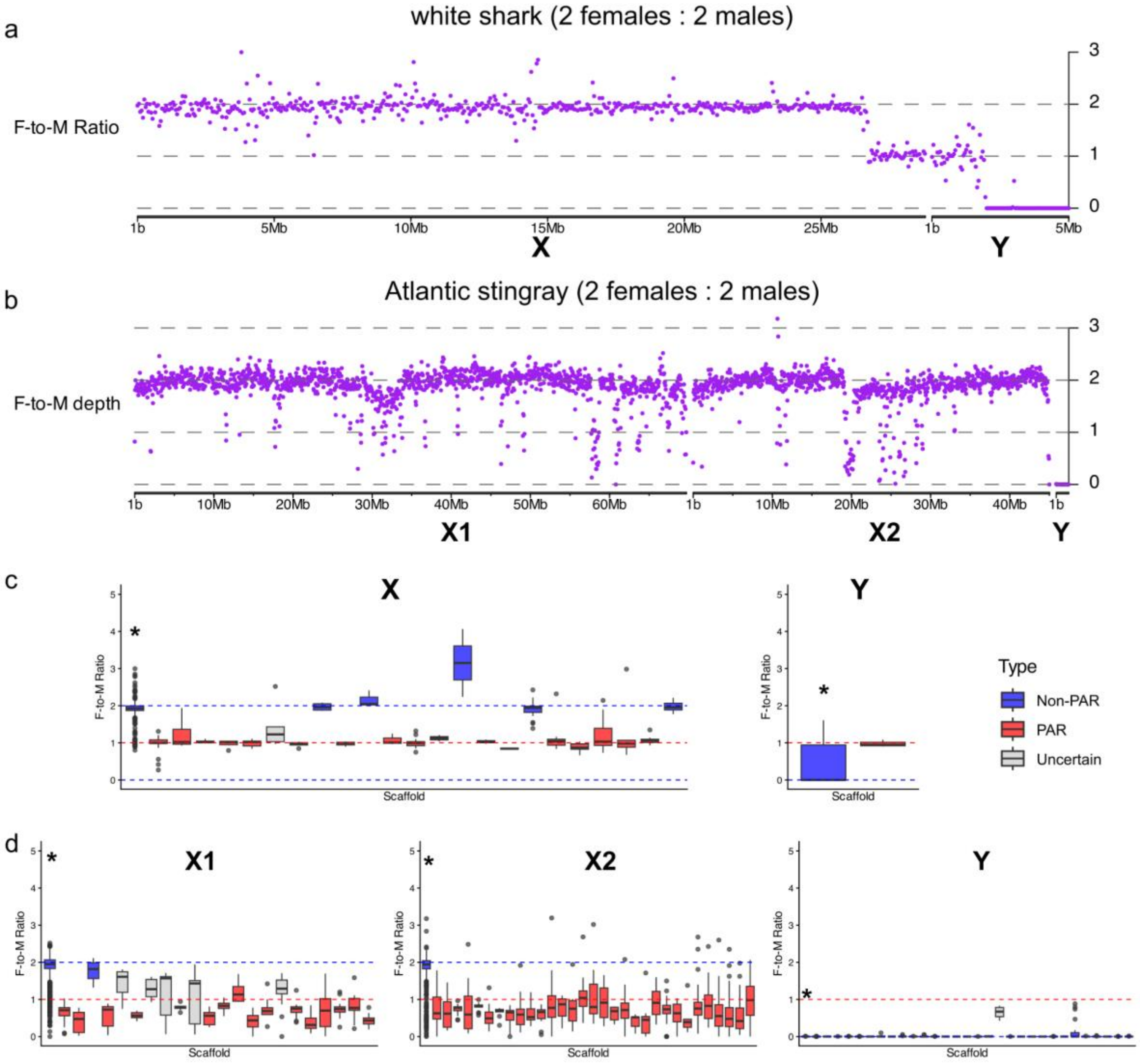



#### Extended Data Figure 2. Female-to-male ratios of genomic sequence remapping depth in cartilaginous fish.

Female-to-male ratios of genomic sequence remapping depth across annotated X and Y chromosomes of the white shark (*Carcharodon carcharias*) and the Atlantic stingray (*Hypanus sabinus*). (a - b) female-to-male depth ratios along the most contiguous scaffolds assigned to the X and Y chromosomes of the two species. Ratios were calculated from pooled read depth across 50-Kb non-overlapping windows. (c - d) Distribution of female-to-male depth ratios across all scaffolds annotated as associated with the sex chromosomes in the great white shark (c) and the Atlantic stingray genome (d). X scaffolds were designated as primarily non-recombining region (non-PAR) in males or pseudoautosomal region (PAR) when the median of ratios across 50-Kb windows is above 1.8 or below 1.2, respectively; Y scaffolds were designated as non-PAR or PAR when the ratio medians are below 0.2 or above 0.8, respectively. Scaffolds with low average sequencing depth or an intermediate ratio median were designated as uncertain. The ratio distributions of the most contiguous scaffolds for each chromosome are indicated with asterisks.

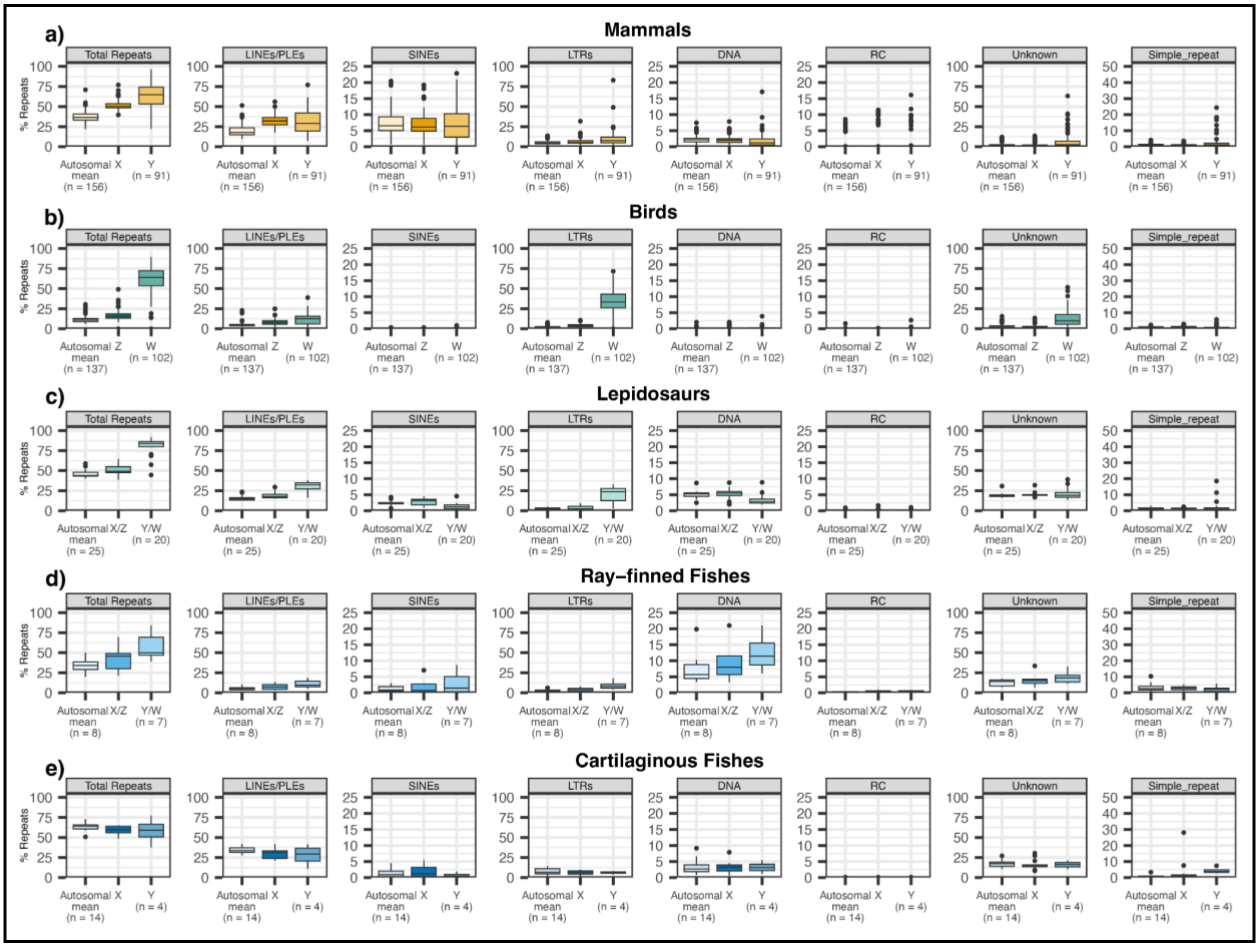


#### Extended Data Figure 3. Repeat density across taxonomic groups

Box plots showing variation of autosomal and sex chromosome repeat density for each taxonomic group for all repeats, six major repeat types, and unclassified repeats. a) Mammal X and Y chromosomes have elevated repeat density on average, with a higher density of LINEs/PLEs on both the X and Y. b) Bird W chromosomes are highly repeat dense with LTRs playing a major role, and LINEs/PLEs occupy more of both Z and W than bird autosomes. c) Lepidosaur sex-limited chromosomes have a higher density of both LINEs/PLEs and LTRs, although this subset is mostly represented by *Podarcis* lizard reference genomes. d) Ray-finned fish sex-limited chromosomes show an increased density of DNA transposons, LTR retrotransposons, and LINEs/PLEs, though our sample size is limited to 5 heterogametic assemblies. e) Cartilaginous fish sex chromosomes show no evident increase in repeat density. LINEs = long interspersed nuclear elements, PLEs = Penelope elements, SINEs = short interspersed nuclear elements, LTRs = long terminal repeat retrotransposons, DNA = DNA transposons, RC = rolling circles.

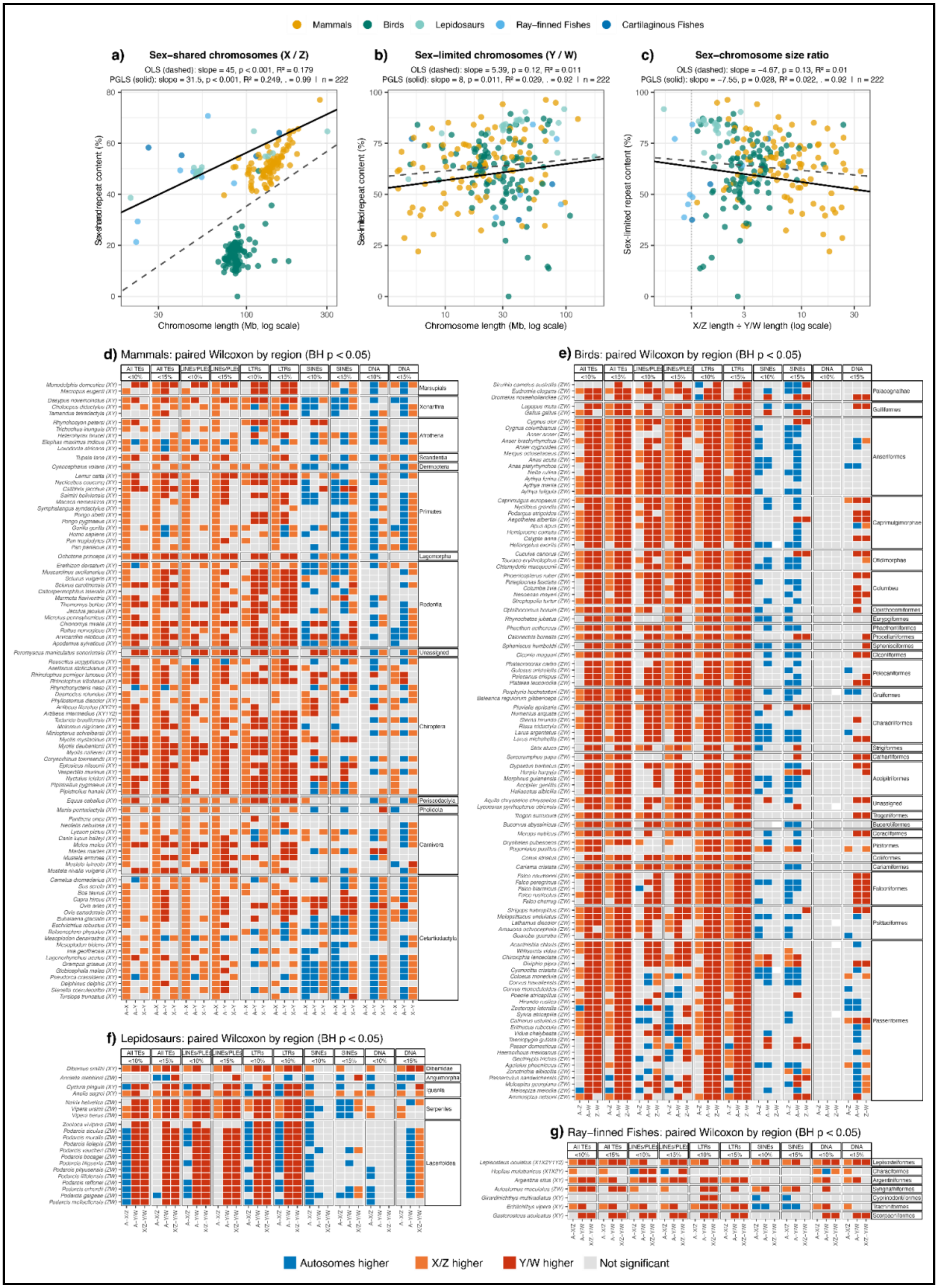

Mammals
Birds
Lepidosaurs
Ray–finned Fishes
Cartilaginous Fishes

a) Sex–shared chromosomes (X / Z)
OLS (dashed): slope = 45, p < 0.001, $R^2$ = 0.179
PGLS (solid): slope = 31.5, p < 0.001, $R^2$ = 0.249, . = 0.99 | n = 222
Sex-shared repeat content (%)
0 20 40 60 80
30 100 300
Chromosome length (Mb, log scale)

b) Sex–limited chromosomes (Y / W)
OLS (dashed): slope = 5.39, p = 0.12, $R^2$ = 0.011
PGLS (solid): slope = 8, p = 0.011, $R^2$ = 0.029, . = 0.92 | n = 222
Sex-limited repeat content (%)
0 25 50 75 100
10 30 100
Chromosome length (Mb, log scale)

c) Sex–chromosome size ratio
OLS (dashed): slope = −4.67, p = 0.13, $R^2$ = 0.01
PGLS (solid): slope = −7.55, p = 0.028, $R^2$ = 0.022, . = 0.92 | n = 222
Sex-limited repeat content (%)
0 25 50 75 100
1 3 10 30
X/Z length ÷ Y/W length (log scale)

d) Mammals: paired Wilcoxon by region (BH p < 0.05)
All TEs <10%
All TEs <15%
LINEs/PLEs <10%
LINEs/PLEs <15%
LTRs <10%
LTRs <15%
SINEs <10%
SINEs <15%
DNA <10%
DNA <15%
Marsupials
Monodelphis domestica (XY)
Macropus eugenii (XY)
Xenarthra
Dasypus novemcinctus (XY)
Choloepus didactylus (XY)
Tamandua tetradactyla (XY)
Afrotheria
Rhynchocyon petersi (XY)
Trichechus inunguis (XY)
Heterohyrax brucei (XY)
Elephas maximus indicus (XY)
Loxodonta africana (XY)
Scandentia
Tupaia tana (XY)
Dermoptera
Cynocephalus volans (XY)
Primates
Lemur catta (XY)
Nycticebus coucang (XY)
Callithrix jacchus (XY)
Saimiri boliviensis (XY)
Macaca nemestrina (XY)
Symphalangus syndactylus (XY)
Pongo abelii (XY)
Pongo pygmaeus (XY)
Gorilla gorilla (XY)
Homo sapiens (XY)
Pan troglodytes (XY)
Pan paniscus (XY)
Lagomorpha
Ochotona princeps (XY)
Rodentia
Erethizon dorsatum (XY)
Muscardinus avellanarius (XY)
Sciurus vulgaris (XY)
Sciurus carolinensis (XY)
Callospermophilus lateralis (XY)
Marmota flaviventris (XY)
Thomomys bottae (XY)
Jaculus jaculus (XY)
Microtus pennsylvanicus (XY)
Chionomys nivalis (XY)
Rattus norvegicus (XY)
Arvicanthis niloticus (XY)
Apodemus sylvaticus (XY)
Unassigned
Peromyscus maniculatus sonoriensis (XY)
Chiroptera
Rousettus aegyptiacus (XY)
Aselliscus stoliczkanus (XY)
Rhinolophus perniger lanosus (XY)
Rhinolophus trifoliatus (XY)
Rhynchonycteris naso (XY)
Desmodus rotundus (XY)
Phyllostomus discolor (XY)
Artibeus lituratus (XY2Y)
Artibeus intermedius (XY1Y2)
Tadarida brasiliensis (XY)
Molossus nigricans (XY)
Miniopterus schreibersii (XY)
Myotis mystacinus (XY)
Myotis daubentonii (XY)
Myotis nattereri (XY)
Corynorhinus townsendii (XY)
Eptesicus nilssonii (XY)
Vespertilio murinus (XY)
Nyctalus leisleri (XY)
Pipistrellus pygmaeus (XY)
Pipistrellus hanaki (XY)
Perissodactyla
Equus caballus (XY)
Pholidota
Manis pentadactyla (XY)
Carnivora
Panthera onca (XY)
Neofelis nebulosa (XY)
Lycaon pictus (XY)
Canis lupus baileyi (XY)
Meles meles (XY)
Martes martes (XY)
Mustela erminea (XY)
Mustela lutreola (XY)
Mustela nivalis vulgaris (XY)
Cetartiodactyla
Camelus dromedarius (XY)
Sus scrofa (XY)
Bos taurus (XY)
Capra hircus (XY)
Ovis aries (XY)
Ovis canadensis (XY)
Eubalaena glacialis (XY)
Eschrichtius robustus (XY)
Balaenoptera physalus (XY)
Mesoplodon densirostris (XY)
Mesoplodon bidens (XY)
Inia geoffrensis (XY)
Lagenorhynchus acutus (XY)
Grampus griseus (XY)
Globicephala melas (XY)
Pseudorca crassidens (XY)
Delphinus delphis (XY)
Stenella coeruleoalba (XY)
Tursiops truncatus (XY)
A–X A–Y X–Y

e) Birds: paired Wilcoxon by region (BH p < 0.05)
All TEs <10%
All TEs <15%
LINEs/PLEs <10%
LINEs/PLEs <15%
LTRs <10%
LTRs <15%
SINEs <10%
SINEs <15%
DNA <10%
DNA <15%
Palaeognathae
Struthio camelus australis (ZW)
Eudromia elegans (ZW)
Dromaius novaehollandiae (ZW)
Galliformes
Lagopus muta (ZW)
Gallus gallus (ZW)
Anseriformes
Cygnus olor (ZW)
Cygnus columbianus (ZW)
Anser anser (ZW)
Anser brachyrhynchus (ZW)
Anser cygnoides (ZW)
Mergus octosetaceus (ZW)
Anas acuta (ZW)
Anas platyrhynchos (ZW)
Netta rufina (ZW)
Aythya ferina (ZW)
Aythya marila (ZW)
Aythya fuligula (ZW)
Caprimulgimorphae
Caprimulgus europaeus (ZW)
Nyctibius grandis (ZW)
Podargus strigoides (ZW)
Aegotheles albertisi (ZW)
Apus apus (ZW)
Hemiprocne comata (ZW)
Calypte anna (ZW)
Heliangelus exortis (ZW)
Otidimorphae
Cuculus canorus (ZW)
Tauraco erythrolophus (ZW)
Chlamydotis macqueenii (ZW)
Columbea
Phoenicopterus ruber (ZW)
Patagioenas fasciata (ZW)
Columba livia (ZW)
Nesoenas mayeri (ZW)
Streptopelia turtur (ZW)
Opisthocomiformes
Opisthocomus hoazin (ZW)
Eurypgiformes
Rhynochetos jubatus (ZW)
Phaethontiformes
Phaethon aethereus (ZW)
Procellariiformes
Calonectris borealis (ZW)
Sphenisciformes
Spheniscus humboldti (ZW)
Ciconiiformes
Ciconia maguari (ZW)
Pelecaniformes
Phalacrocorax carbo (ZW)
Gulosus aristotelis (ZW)
Pelecanus crispus (ZW)
Platalea leucorodia (ZW)
Gruiformes
Porphyrio hochstetteri (ZW)
Balearica regulorum gibbericeps (ZW)
Charadriiformes
Pluvialis apricaria (ZW)
Numenius arquata (ZW)
Sterna hirundo (ZW)
Rissa tridactyla (ZW)
Larus argentatus (ZW)
Larus michahellis (ZW)
Strigiformes
Strix aluco (ZW)
Cathartiformes
Sarcoramphus papa (ZW)
Accipitriformes
Gypaetus barbatus (ZW)
Harpia harpyja (ZW)
Morphnus guianensis (ZW)
Accipiter gentilis (ZW)
Haliaeetus albicilla (ZW)
Unassigned
Aquila chrysaetos chrysaetos (ZW)
Lycocorax pyrrhopterus obiensis (ZW)
Trogoniformes
Trogon surrucura (ZW)
Bucerotiformes
Bucorvus abyssinicus (ZW)
Coraciiformes
Merops nubicus (ZW)
Piciformes
Dryobates pubescens (ZW)
Pogoniulus pusillus (ZW)
Coliiformes
Colius striatus (ZW)
Cariamiformes
Cariama cristata (ZW)
Falconiformes
Falco naumanni (ZW)
Falco peregrinus (ZW)
Falco biarmicus (ZW)
Falco rusticolus (ZW)
Falco cherrug (ZW)
Psittaciformes
Strigops habroptilus (ZW)
Melopsittacus undulatus (ZW)
Lathamus discolor (ZW)
Amazona ochrocephala (ZW)
Guaruba guaruba (ZW)
Passeriformes
Acanthisitta chloris (ZW)
Willisornis vidua (ZW)
Chiroxiphia lanceolata (ZW)
Dixiphia pipra (ZW)
Cyanocitta cristata (ZW)
Coloeus monedula (ZW)
Corvus hawaiiensis (ZW)
Corvus moneduloides (ZW)
Poecile atricapillus (ZW)
Hirundo rustica (ZW)
Zosterops lateralis (ZW)
Sylvia atricapilla (ZW)
Catharus ustulatus (ZW)
Erithacus rubecula (ZW)
Vidua chalybeata (ZW)
Taeniopygia guttata (ZW)
Passer domesticus (ZW)
Haemorhous mexicanus (ZW)
Geothlypis trichas (ZW)
Agelaius phoeniceus (ZW)
Zonotrichia albicollis (ZW)
Passerculus sandwichensis (ZW)
Melospiza georgiana (ZW)
Melospiza melodia (ZW)
Ammospiza nelsoni (ZW)
A–Z A–W Z–W

f) Lepidosaurs: paired Wilcoxon by region (BH p < 0.05)
All TEs <10%
All TEs <15%
LINEs/PLEs <10%
LINEs/PLEs <15%
LTRs <10%
LTRs <15%
SINEs <10%
SINEs <15%
DNA <10%
DNA <15%
Dibamidae
Dibamus smithi (XY)
Anguimorpha
Anniella stebbinsi (ZW)
Iguania
Cyclura pinguis (XY)
Anolis sagrei (XY)
Serpentes
Natrix helvetica (ZW)
Vipera ursinii (ZW)
Vipera berus (ZW)
Lacertoidea
Zootoca vivipara (ZW)
Podarcis siculus (ZW)
Podarcis muralis (ZW)
Podarcis liolepis (ZW)
Podarcis vaucheri (ZW)
Podarcis bocagei (ZW)
Podarcis tiliguerta (ZW)
Podarcis pityusensis (ZW)
Podarcis filfolensis (ZW)
Podarcis raffonei (ZW)
Podarcis erhardii (ZW)
Podarcis gaigeae (ZW)
Podarcis melisellensis (ZW)
A–X/Z A–Y/W X/Z–Y/W

g) Ray–finned Fishes: paired Wilcoxon by region (BH p < 0.05)
All TEs <10%
All TEs <15%
LINEs/PLEs <10%
LINEs/PLEs <15%
LTRs <10%
LTRs <15%
SINEs <10%
SINEs <15%
DNA <10%
DNA <15%
Lepisosteiformes
Lepisosteus oculatus (X1X2Y1Y2)
Characiformes
Hoplias malabaricus (X1X2Y)
Argentiniformes
Argentina silus (XY)
Syngnathiformes
Aulostomus maculatus (ZW)
Cyprinodontiformes
Girardinichthys multiradiatus (XY)
Trachiniformes
Echiichthys vipera (XY)
Scorpaeniformes
Gasterosteus aculeatus (XY)
A–X/Z A–Y/W X/Z–Y/W

Autosomes higher
X/Z higher
Y/W higher
Not significant

### Extended Data Figure 4: Linear regression and PGLS of repeat density vs. sex chromosome length and ratio

Linear regression and PGLS (Phylogenetic Generalized Least Squares) of (a) sex-shared chromosomes length (in Mbp) on a log10 scale vs repeat density (%) and (b) sex-limited chromosome length vs repeat density (%), and (c) sex chromosome size ratio (sex-shared length/sex-limited length) vs repeat density (%) with a dotted line for a ratio of 1, which would be equal sizes of both sex chromosomes. We normalized using a log10 scale to account for extremes in sex chromosome sizes. We find a weak positive association between sex-limited chromosome size or sex-chromosome size ratio with repeat density across vertebrates when accounting for phylogenetic relatedness. We do find a significant positive relationship between sex-shared chromosome size and repeat density that remains after accounting for phylogenetic relatedness, although this could be driven mainly by bird and mammal representatives. (d-g) Pairwise Wilcoxon comparisons of recent transposable element activity on sex chromosomes and autosomes for 90 mammal, 102 bird, 20 squamate, and 7 ray-finned fish species with heterogametic assemblies. Using K2P divergence as a proxy for TE activity, we conducted pairwise comparisons of TE distributions between autosomes vs the sex-shared chromosome, autosomes vs the sex-limited chromosome, and the sex-shared chromosome vs the sex-limited chromosome at <10% and <15% K2P divergence to capture recently active TEs across diverse taxa. “All TEs” includes all 4 subclasses and does not count any unclassified repeats.

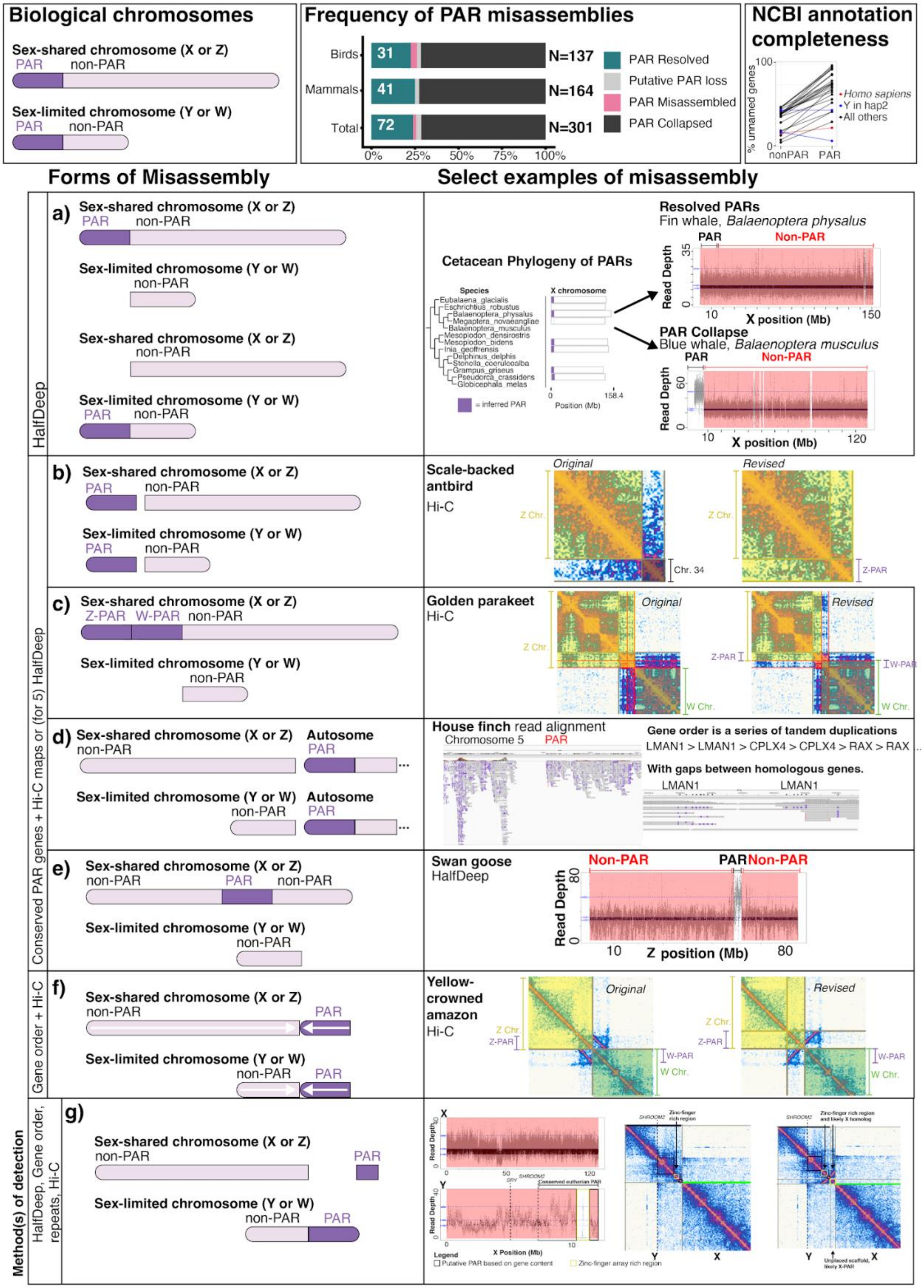

Biological chromosomes
Sex-shared chromosome (X or Z)
PAR
non-PAR
Sex-limited chromosome (Y or W)
PAR
non-PAR
Frequency of PAR misassemblies
Birds 31 N=137
Mammals 41 N=164
Total 72 N=301
0% 25% 50% 75% 100%
PAR Resolved
Putative PAR loss
PAR Misassembled
PAR Collapsed
NCBI annotation completeness
% unnamed genes
100
0
nonPAR
PAR
Homo sapiens
Y in hap2
All others
Forms of Misassembly
Select examples of misassembly
Method(s) of detection
HalfDeep
a)
Sex-shared chromosome (X or Z)
PAR
non-PAR
Sex-limited chromosome (Y or W)
non-PAR
Sex-shared chromosome (X or Z)
non-PAR
Sex-limited chromosome (Y or W)
PAR
non-PAR
Cetacean Phylogeny of PARs
Species
X chromosome
Eubalaena_glacialis
Eschrichtius_robustus
Balaenoptera_physalus
Megaptera_novaeangliae
Balaenoptera_musculus
Mesoplodon_densirostris
Mesoplodon_bidens
Inia_geoffrensis
Delphinus_delphis
Stenella_coeruleoalba
Grampus_griseus
Pseudorca_crassidens
Globicephala_melas
= inferred PAR
0 158.4
Position (Mb)
Resolved PARs
Fin whale, Balaenoptera physalus
PAR
Non-PAR
Read Depth
35
0
10 150
X position (Mb)
PAR Collapse
Blue whale, Balaenoptera musculus
PAR
Non-PAR
Read Depth
60
0
10 120
X position (Mb)
Conserved PAR genes + Hi-C maps or (for 5) HalfDeep
b)
Sex-shared chromosome (X or Z)
PAR
non-PAR
Sex-limited chromosome (Y or W)
PAR
non-PAR
Scale-backed antbird
Hi-C
Original
Z Chr.
Chr. 34
Revised
Z Chr.
Z-PAR
c)
Sex-shared chromosome (X or Z)
Z-PAR
W-PAR
non-PAR
Sex-limited chromosome (Y or W)
non-PAR
Golden parakeet
Hi-C
Original
Z Chr.
W Chr.
Revised
Z-PAR
W-PAR
W Chr.
d)
Sex-shared chromosome (X or Z)
non-PAR
Autosome
PAR
...
Sex-limited chromosome (Y or W)
non-PAR
Autosome
PAR
...
House finch read alignment
Chromosome 5
PAR
Gene order is a series of tandem duplications
LMAN1 > LMAN1 > CPLX4 > CPLX4 > RAX > RAX ...
With gaps between homologous genes.
LMAN1
LMAN1
e)
Sex-shared chromosome (X or Z)
non-PAR
PAR
non-PAR
Sex-limited chromosome (Y or W)
non-PAR
Swan goose
HalfDeep
Non-PAR
PAR
Non-PAR
Read Depth
80
0
10 80
Z position (Mb)
Gene order + Hi-C
f)
Sex-shared chromosome (X or Z)
non-PAR
PAR
Sex-limited chromosome (Y or W)
non-PAR
PAR
Yellow-crowned amazon
Hi-C
Original
Z Chr.
Z-PAR
W-PAR
W Chr.
Revised
Z Chr.
Z-PAR
W-PAR
W Chr.
HalfDeep, Gene order, repeats, Hi-C
g)
Sex-shared chromosome (X or Z)
non-PAR
PAR
Sex-limited chromosome (Y or W)
non-PAR
PAR
X
Read Depth
40
0
0 50 120
Y
SRY
SHROOM2
Conserved eutherian PAR
Read Depth
40
0
0 10
X Position (Mb)
Legend
Putative PAR based on gene content
Zinc-finger array rich region
SHROOM2
Zinc-finger rich region
Y
X
SHROOM2
Zinc-finger rich region and likely X homolog
Y
Unplaced scaffold, likely X-PAR
X

### Extended Data Figure 5. Forms of PAR misassembly and supporting evidence.

Here we demonstrate various errors in the PAR assemblies. **Top left:** A simplified schematic of the expected PAR assembly based on the biological structure of avian and eutherian mammal sex chromosomes. Deviations from this expectation were investigated for evidence of assembly error or for biological loss of PAR. **Top middle:** Frequency of various forms of PAR misassembly by clade for heterogametic avian and eutherian mammal genomes. **Top right:** frequency of unnamed genes in NCBI annotations between the PAR and non-PAR regions of each eutherian mammal sex shared chromosome, often expressed with an “LOC” gene name. Two species are highlighted in blue that have the X and Y chromosomes placed in different haplotypes, which seems to resolve this annotation error. Aside from these two, *Homo sapiens* exhibits the least difference between the PAR and non-PAR, likely due to manual curation of genes in the human genome. **a)** PAR collapse exhibits a signal of elevated read depth on the end of a sex chromosome when reads are aligned to a heterogametic genome. The validity of this method is demonstrated within the Cetaceans, which show complex phylogenetic patterns of PAR loss in the phylogeny but evidence from the HalfDeep plots suggests that these patterns are bioinformatic in nature and not biological. We detected five additional forms of PAR misassembly in the birds. **b)** The PAR was assembled as an independent microchromosome in the Xingu scale-backed antbird (*Willisornis vidua*, GCA_045364795.1, chromosome 34). **c)** The PAR was assembled in duplicate on the Z chromosome in the golden parakeet genome (*Guaruba guarouba*, GCA_045345405.1), with one fully assembled PAR haplotype followed by a second PAR haplotype. **d)** In the house finch genome (*Haemorhous mexicanus*, GCF_027477595.1), the PAR was assembled to the tail end of chromosome 5 with homologous genes adjacent to each other as tandem duplicates, and with gaps in the assembly both between the PAR genes and chromosome 5 and between each conserved PAR gene. **e)** In the swan goose genome (*Anser cygnoides*, GCF_040182565.1), the PAR was assembled in the center of the Z chromosome in a region with a HalfDeep signal consistent with PAR collapse. **f)** The yellow-crowned amazon (*Amazona ochrocephala*, GCA_039720435.1) exhibited evidence of an inversion of the entire PAR, which was rejected upon further investigation with Hi-C data. And finally, we found one instance of a species that exhibited PAR collapse, with one copy of the PAR assembled to the Z and the other in a scaffold (white-throated sparrow, *Zonotrichia albicollis*, GCF_047830755.1, scaffold NW_027428339.1). One additional genome (the kagu, *Rhynochetos jubatus*, GCA_027574665.1) showed evidence of PAR assembly to both the Z and the W chromosomes, as all putatively conserved PAR genes aligned to the ends of each chromosome. However, this PAR was not detectable in our alignment of W-to-Z analysis. Five alignments spanned the region of the blast matches for the putatively conserved PAR genes with a maximum block size of 2522 base pairs, suggesting that the PAR assembly is not consistent on the two sex chromosomes (average block size = 786.6, maximum percent ID = 100%, average percent ID = 97.08). **g)** Evidence of various forms of PAR misassembly in the golden-mantled ground squirrel (*Callospermophilus lateralis*, GCF_048772815.1). The region containing the conserved PAR genes of the eutherian mammal PAR, starting with *SHROOM2* and extending to the telomere, was only found on the Y chromosome and has fluctuating levels of depth that suggest partial PAR collapse (left). This region exhibits low but consistent levels of contact with the X chromosome in the Hi-C contact map (middle), which is consistent with the biological presence of the PAR on both the Y and X, but with the PAR only assembled to the Y chromosome. We found an unplaced scaffold that appears to be part of the X PAR based on its similarity to the Y PAR, but it has lower evidence of contact with the X than with the Y (right). The homologous Y PAR region to this unplaced scaffold is rich in zinc fingers (both are outlined in yellow), and the highly repetitive nature of this specific PAR may disrupt the phasing and scaffolding methods used in the assembly.

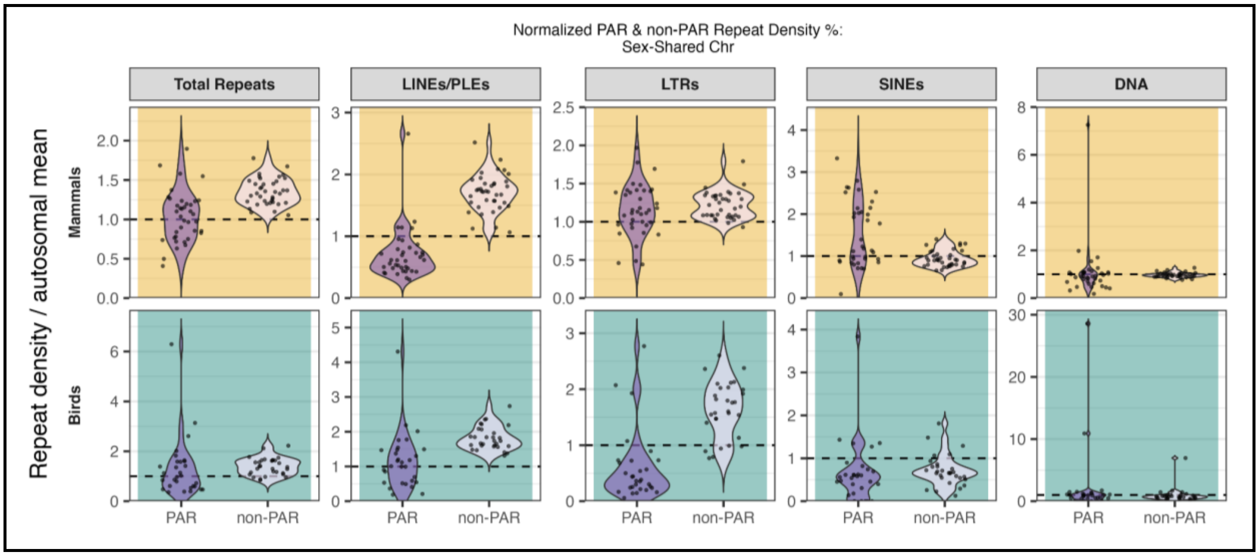


#### Extended Data Figure 6. Repeat densities across pseudoautosomal (PAR) and non-PAR regions.

PAR and non-PAR repeat densities, normalized by autosomal repeat densities (dashed horizontal line). Repeat density in the PAR (purple shaded) and non-PAR (non-shaded) across 31 bird Z chromosomes and 41 mammal X chromosomes with assembled PARs.

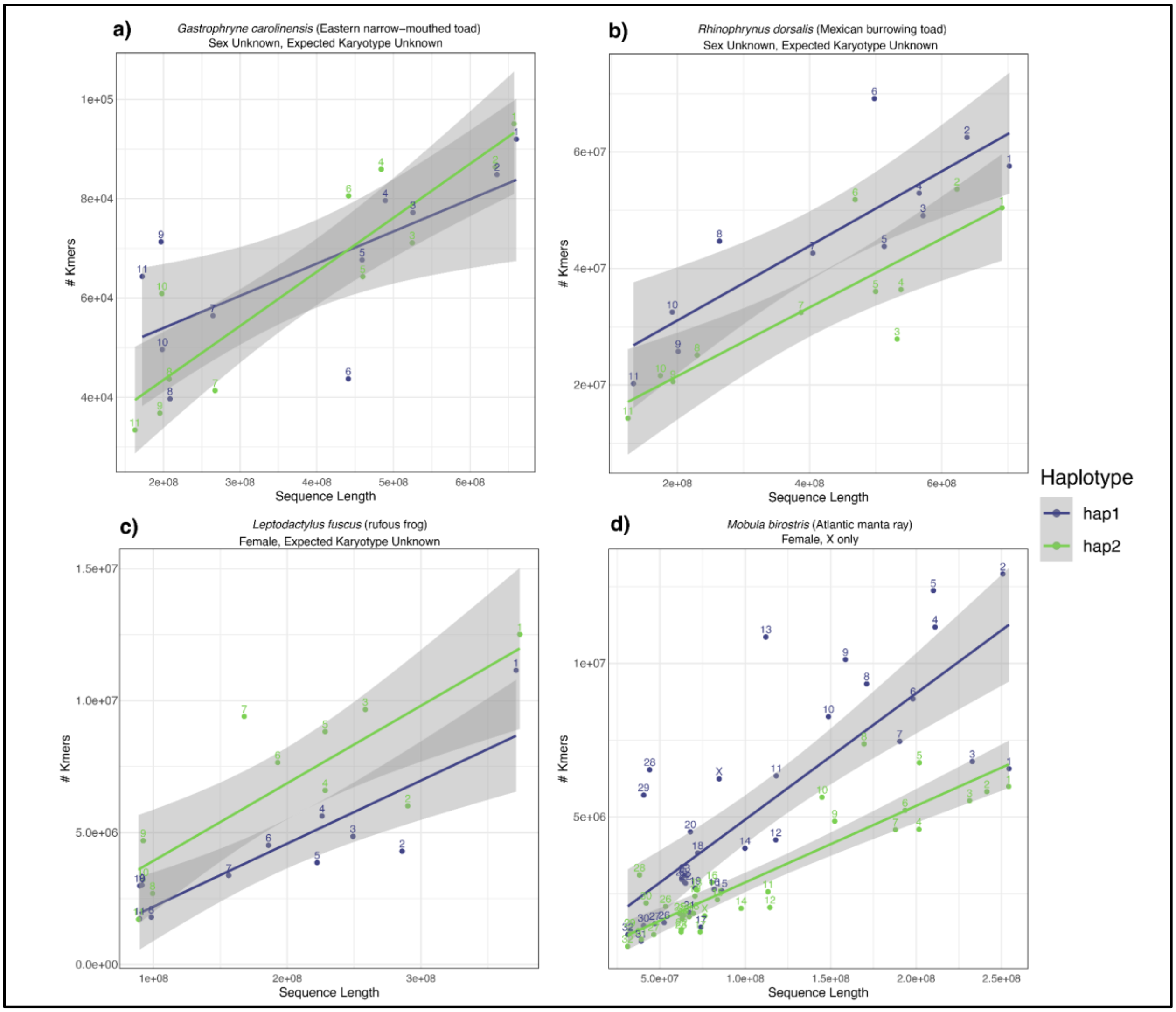


#### Extended Data Figure 7: Cases of ambiguous results from SCINKD

Dot plots generated by SCINKD correlating assembled chromosome length (x-axis) and number of hap-mers (y-axis) for both haplotypes for a) Eastern narrow-mouthed toad, *Gastrophryne carolinensis* (unknown sex, unknown system–30x coverage); b)Mexican burrowing toad, *Rhinophrynus dorsalis* (unknown sex, unknown system–29x coverage); c) Rufous frog, *Leptodactylus fuscus* (female, unknown system–33x coverage); d) Giant manta ray, *Mobula birostris* (female, X1X2Y system–30x coverage). Results for each species remain ambiguous due to atypical divergences between haplotypes, likely driven by phasing issues and exacerbated by relatively low PacBio sequencing depth (~30x coverage). Each assembly here may benefit from greater sequencing depth to help identify candidate sex chromosomes or validate sex chromosome assignments.

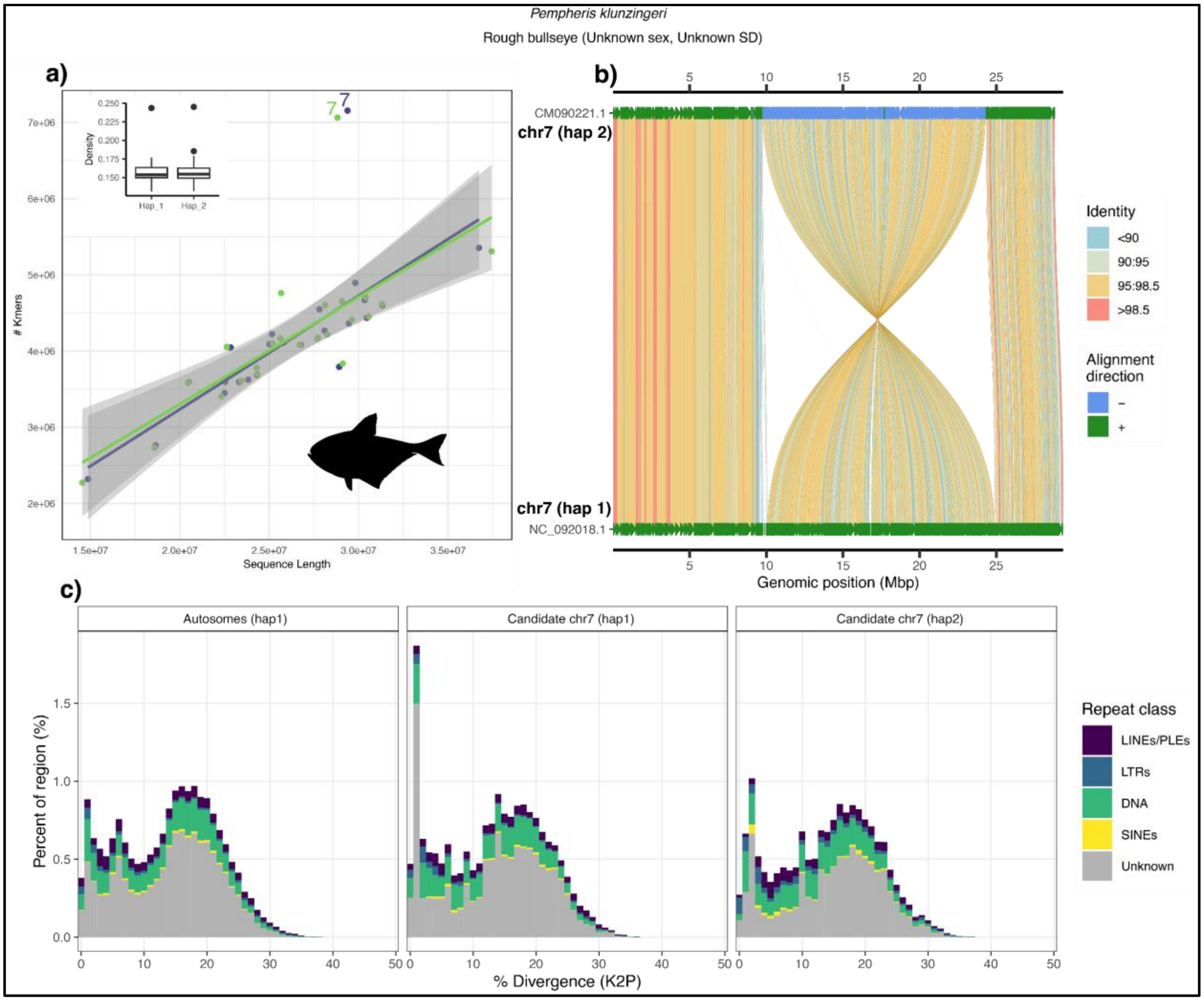



#### Extended Data Figure 8: Example taxa lacking sex metadata with candidate sex chromosomes.

For some species in the data freeze, we found strong candidates for sex chromosome assignment but lacked the metadata to assign them to a particular system, either XY or ZW. One such case is the rough bullseye (*Pempheris klunzingeri*) showing strong evidence that the “chromosome 7” is the sex chromosome pair in this species. a) SCINKD dot plot and box plot of the assembled haplotypes showing support for the chromosome 7 outliers in both plots, b) SVbyEye alignment of chromosome 7 alignment showing an apparent inversion spanning the center of the chromosome consistent with recombination suppression, and c) repeat landscapes of all (other) autosomal repeats and chromosome 7 from haplotypes 1 and 2.

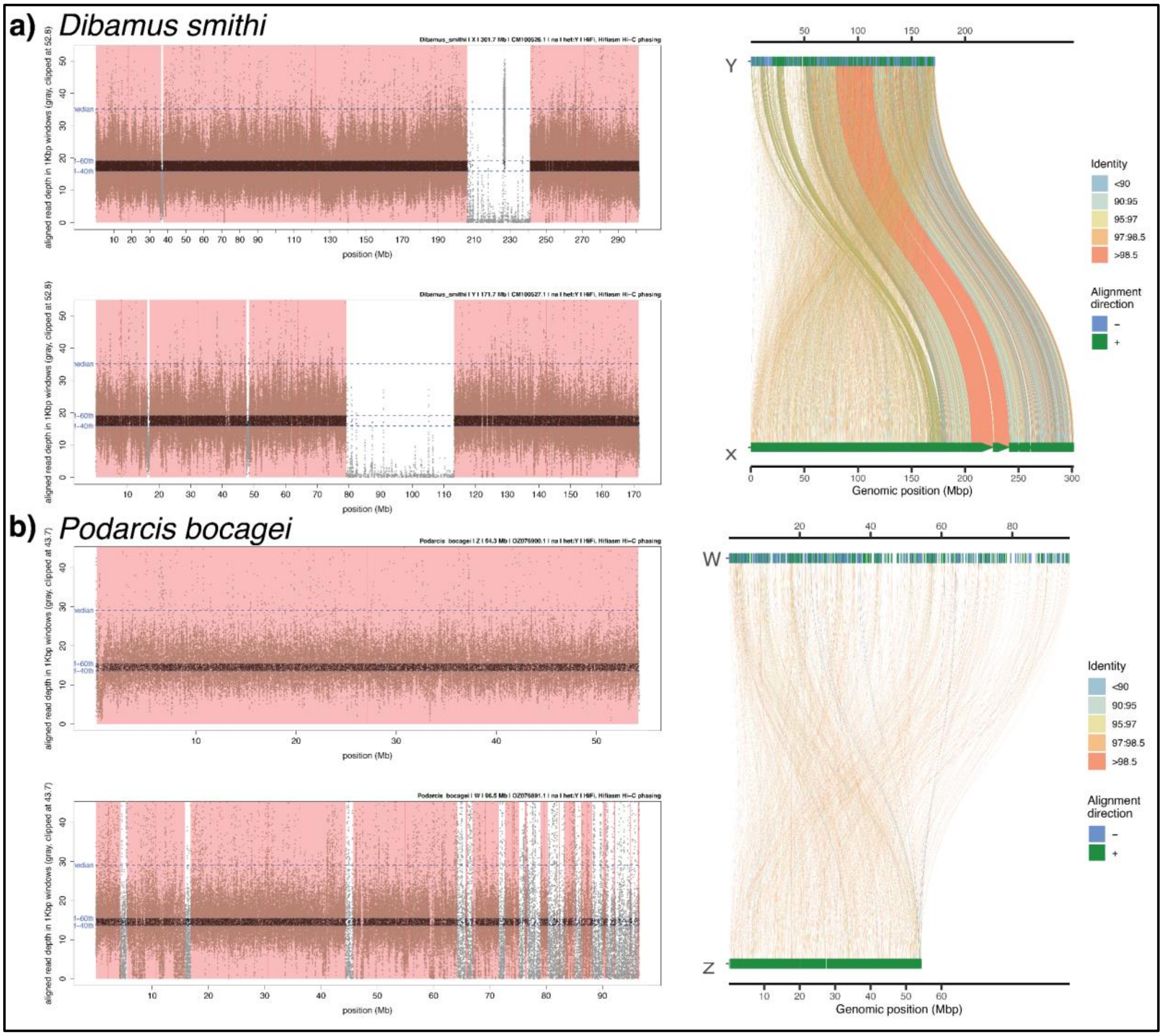


#### Extended Data Figure 9: Exemplar cases of unresolved sex chromosome orientation

Without continuous sequence coverage across the length of a chromosome, the assembly process is reliant on HiC contacts to correctly place and orient contigs into scaffolds. The sex chromosomes commonly suffer from sharp variation in coverage and high repeat densities making sequencing difficult and scaffolding implausible in many cases. Here, we show two such cases: HalfDeep plots (left) and SVbyEye plots (right) of alignment of (a) X and Y chromosomes for *Dibamus smithi* showing the presumed PAR misassembled in the middle of the X and Y chromosomes and b) Z and W chromosomes of *Podarcis bocagei* showing sharp variation in coverage across the length of the W.
