## Supplementary Note for "Sex chromosome variation across 500 million years of vertebrate evolution"

### Supplementary Information



- **Supplementary Notes** **2**
  - Repeat Differences on Sex Chromosomes 2
  - Pseudoautosomal boundary assessment 3
    - Assessing each genome for evidence of PAR collapse 4
    - Analyzing PAR evolution 6
  - Sex Chromosome Size Variation 12
  - Repeat Analysis 13
    - Repeat annotation quality assessment 13
    - Recently active TE families on sex-limited chromosomes 15
    - Diverse Repeat Landscapes in Ray-Finned Fish Sex Chromosomes 16
  - Difficulties in assembly of cartilaginous fish sex chromosomes 17
  - PAR assembly and annotation challenges 18
  - PAR misassembly is widespread but challenging to detect 20
- **Supplementary References** **25**

### Supplementary Notes

##### Validating and Identifying Sex Chromosomes in Reference Assemblies

We curated sex chromosome assignments and identified sex chromosomes across the VGP dataset using SCINKD (Pinto et al., 2026). Because SCINKD assumes diploidy and requires two chromosome-level haplotype assemblies as input, we applied SCINKD to 167 assemblies with chromosome-level haplotypes of the 245 available phased genome assemblies in the data freeze. Within this subset of 167 assemblies, we verified the sex chromosome assignment in 78 species with known sex chromosome systems. 27 assemblies show strong evidence of phasing challenges that precluded validation and further investigation of sex chromosomes in these taxa and 62 were genomes sequenced from the homogametic sex; see repository Gable & Jackson, 2025/2026 and Extended Data Figure 7. Therefore, although high throughput curation using SCINKD assisted greatly in curation of sex chromosomes, additional work is needed in diverse taxa, especially in lineages without a close relative with a shared sex chromosome system.

#### Repeat Differences on Sex Chromosomes

Several assemblies in the Phase 1 dataset were curated after the first data freeze and therefore lacked repeat annotations. We used earlGrey version 7(Baril et al., 2024) with options [-c yes -m yes -d yes -e yes] to annotate repeats in *Anniella stebbinsi (*GCA_051312515.2, GCA_051312545.2), *Meles meles* (GCA_922984935.2), *Mustela nivalis* (GCA_057128415.1), *Rousettus aegyptiacus* (GCA_014176215.2), *Sciurus carolinensis* (GCA_902686445.2), *Elephas maximus indicus* (GCA_051911825.1), *Corynorhinus townsendii* (GCA_026230055.2), *Myotis mystacinus* (GCA_964094495.3), *Myotis myotis* (GCA_014108235.2), *Notoryctes typhlops* (GCA_048126345.2), *Phascolarctos cinereus* (GCA_003287225.3), *Lycocorax pyrrhopterus obiensis* (GCA_014706295.2), *Molossus molossus* (GCA_014108415.2), *Peromyscus maniculatus sonoriensis* (GCA_026229955.2), *Pipistrellus kuhlii* (GCA_014108245.2), *Monodon monoceros* (GCA_005190385.4), *Tursiops truncatus* (GCA_011762595.2), *Macropus eugenii* (GCA_028372415.2), *Tupaia tana* (GCA_026018925.2), and

*Scyliorhinus canicula* (GCA_902713615.2). Because certain regions of the genome remain difficult to assemble, including avian dot chromosomes (Hron et al., 2025), sex-limited chromosomes of birds and mammals, and small repeat-dense microchromosomes in cartilaginous fishes, which lead to unlikely repeat densities, we excluded any chromosomes <4 Mbp from our analysis. This filtering step removed the Y1, Y3, Y4, Y5 chromosomes of platypus (*Ornithorhynchus anatinus*) and Y1 of the short-beaked echidna (*Tachyglossus aculeatus*), which led us to exclude monotremes from remaining repeat analyses, as well as the Y chromosomes of *Lynx canadensis*, *Lutra lutra*, *Balaenoptera musculus*, *Dama dama*, and *Hypanus sabinus*. For our permutation analysis, we also excluded a number of small autosomes (<4Mbp) mostly made up of dot chromosomes and microchromosomes (see Supplementary Table 1).

We filtered repeat annotations for any overlapping annotations prior to calculating total repeat density. We independently filtered overlapping repeats of the same type for each repeat subset analysis (e.g., overlapping LINE annotations). We did not filter cases of overlapping annotations of different repeat types to avoid making biological assumptions of nesting elements/fragmentation (Gao et al., 2012). For cases of complex sex chromosome systems, we calculated a combined sex-shared and/or sex-limited chromosome density by adding the length of repeats and total chromosome lengths before calculating density, including information from any unlocalized scaffolds.

#### Pseudoautosomal boundary assessment

Disentangling biological signal from bioinformatic noise introduced during assembly presents a substantial barrier to analyses of sex chromosome assemblies, particularly in the pseudoautosomal region (PAR). Many genome assemblies recover only a single haplotype of diploid genomes due to the limitations of the underlying sequencing data, e.g. genomes assembled from Illumina short read genome data. While methods for phasing and assembling individual haplotypes have improved greatly, the collapse of diploid regions to a single haploid representation in the assembly persists as a common genome assembly error due to both phasing issues and sequencing limitations (Zhang et al., 2022). In the sex chromosomes, this predictable type of error has led to the assembly of the PAR on one sex chromosome and not on the other, which we refer to as “PAR collapse” (Extended Data Figure 6). To curate a dataset of genomes in which we could compare the evolution of the PAR boundary within two clades of interest, eutherian mammals and birds, we screened all genomes from a heterogametic sample (XY in mammals, ZW in birds) for evidence of PAR collapse. We then evaluated all genomes with no evidence of PAR collapse for various other forms of misassembly. This resulted in a curated list of genomes that putatively had the PARs properly resolved to each sex chromosome, which we retained for comparative analysis as described in the main text.

##### Assessing each genome for evidence of PAR collapse

HalfDeep (https://github.com/makovalab-psu/HalfDeep) tests for the presence of a haploid region of a reference assembly from a diploid species by aligning raw sequencing reads to an assembled genome and identifying blocks with half the average genome-wide depth. This approach was designed to identify the non-homologous regions of sex chromosomes and to infer sex chromosomes in new taxa. By extension, HalfDeep is also sensitive to signals of PAR collapse according to the following logic:

1. In a diploid species, the non-PARs of the sex chromosomes are haploid while the PARs are diploid. If a PAR is properly assembled to both sex chromosomes, the PAR reads will align to two places and the average read depth will be half the diploid coverage.
2. If a PAR exists in only a single copy in a genome assembly (i.e. on only X/Z or Y/W) the PAR reads will all align to the single copy, and the depth of reads will be approximately diploid, similar to the autosomes.

We first validated the approach of using HalfDeep to identify instances of PAR collapse from our dataset in the cetaceans, a clade that contains multiple heterogametic samples in our dataset. This set of 16 cetacean genomes contain X and Y chromosomes resulting from four combinations of sequencing technology and assembly approaches: Pacific Biosciences (PacBio) CLR I with TrioCanu (N=1), PacBio CLR I with FALCON unzip (N=3), PacBio HiFi data with Hifiasm (N=6), and PacBio HiFi with Hifiasm and Hi-C phasing (N=6). Y-to-X alignments identified a PAR in only the six species assembled using Hifiasm and Hi-C phasing.

All cetacean genomes that show no evidence of a PAR through Y-to-X alignment exhibited read depth signatures consistent with PAR collapse (Extended Data Figure 6). For instance, the blue whale (*Balaenoptera musculus*), which was generated using PacBio CLR sequencing, demonstrates a block of elevated read depth across the first ~8kb region of the X chromosome. The Y chromosome in this species is only 2.3Mb and it lacks any evidence of a PAR from alignment of Y-to-X. Meanwhile, the fin whale (*Balaenoptera physalus*) that was generated using PacBio HiFi with Hi-C phasing, has a consistent average depth across the X and Y chromosomes, an inferrable PAR from Y-to-X alignment. These same patterns were observable across the cetacean clade.

We analyzed the sex chromosomes of all heterogametic genomes to infer evidence of putative PAR collapse. Sex chromosomes feature many assembly challenges and the HalfDeep data were too noisy to implement a quantitative metric that caught only PAR collapse and not instances of misassembly in the highly repetitive Y and W chromosomes or other forms of misassembly. We therefore implemented a qualitative screen to curate a list of genomes that do not demonstrate signals of PAR collapse, in which three researchers screened every genome for evidence of PAR collapse. Instances in which independent assessments were disagreed upon were discussed and further investigated using Y-to-X/W-to-Z alignments and gene content to come to a consensus. We conservatively excluded any genome that we could not come to consensus on from downstream analyses. 39 bird and 41 mammal genomes passed this filtering step for PAR collapse.

We first inferred putative PAR boundaries in the species that survived our HalfDeep filter by aligning the sex-limited chromosome to the sex-shared chromosome (e.g. Y-to-X or W-to-Z) using minimap2 (Li, 2018). We used a cutoff of 98.5% shared genetic identity with a minimum block size of 10,000 basepairs to identify PARs from these alignments. Several bat genomes exhibited no alignments of 98.5% or greater, but evidence of a PAR in SVbyEye plots with ~90-95% shared identity. Because bats have exceedingly high effective population sizes, we inferred that this may drive higher divergence between haplotypes, and we defined PAR boundaries with a 90% percent identity filter for bats. No other clades displayed this same issue.

Some genomes exhibited multiple PARs, potentially due to neo-sex fusions or translocations that resulted in novel PARs. Additionally, some genomes exhibited no evidence of a PAR. Our analysis aimed to compare the recombinatory patterns of the ancestral PAR, and we therefore screened each genome for conserved PAR genes to distinguish neo-PARs from the ancestral PAR and to determine instances of the complete loss of the ancestral PAR. We identified a conservative short list of 14 putatively conserved PAR genes in birds (*Alpk2*, *Cplx4*, *Fech*, *Grp*, *Lman1*, *Malt1*, *Nars1*, *Nedd4*, *Onecut2*, *Rax*, *Sec11c*, *St8sia3*, *Txnl1*, *Wdr7*) and 21 in eutherian mammals (*Akap17a*, *Arsl*, *Asmt*, *Cd99*, *Crlf2*, *Csf2ra*, *Gtpbp6*, *Gyg2*, *Il3ra*, *Mxra5*, *Nlgn4x*, *P2ry8*, *Ppp2r3b*, *Prkx*, *Pudp*, *Shox*, *Slc25a6*, *Sts*, *U6*, *Xg*, *Zbed1*). All of these candidate genes have been documented in the PAR of the collared flycatcher (Smeds et al., 2014) and in the human PAR1, respectively (Helena Mangs & Morris, 2007).

We generated fasta files of each of the putatively conserved PAR genes to use as input for blastn. For the birds, we extracted genes from the T2T zebra finch reference genome (*Taeniopygia guttata*; GCF_048771995.1), except for one gene, *Txnl1*, which was not annotated in the zebra finch. We supplemented *Txnl1* by generating a fasta file from the speckled mousebird genome (*Colius striatus*; GCF_028858725.1). For the eutherian mammals, we extracted all genes from the T2T human genome (*Homo sapiens*; GCF_009914755.1). We then used blastn (-max_target_seqs 5, -evalue 1e-20) to identify orthologous sequences in each of the mammalian genomes that survived the HalfDeep filter for PAR collapse.

Five mammalian genomes showed evidence of PAR loss, although with no clear evidence of PAR misassembly. Six avian genomes demonstrated evidence of PAR misassembly errors that were undetectable by HalfDeep (Extended Data Figure 6). This filtering step resulted in a dataset of 46 eutherian mammal and 39 bird genomes with no signal of PAR collapse and no other evidence of PAR misassembly, from which we found evidence of the PAR in 41 mammals and 31 birds.

#### Analyzing PAR evolution

We curated the full list of all genes found within all of the PARs of the species in our final filtered dataset using the TOGA2 annotation dataset (Malovichko et al., 2026a).

The TOGA2 annotation dataset was used rather than NCBI annotations because PARs are incorrectly annotated with an abundance of LOC gene names in the NCBI annotation pipeline due to the presence of two gene copies in the reference genome (Extended Data Figure 6). Mammals relied on the human (*Homo sapiens*; hg38) TOGA2 gene projections, while birds relied on the zebra finch (*Taeniopygia guttata*; HLtaeGut5, GCF_003957565.2). We identified detectable instances of telomeric sequence on the end of the PAR using the Telomere Identification toolKit (tidk) (Brown et al., 2025). We dropped all LOC genes, as well as arrays of zinc-finger genes, SET genes, and VC genes. Annotations inconsistently labelled genes that are orthologous to X or Y gametologs in humans, so we manually renamed these to drop the Y and X (e.g. *NLGN4X* and *NLGN4Y* were standardized to *NLGN4* for this analysis).

PAR size was computed as the distance between distal end of the inferred PAR boundary to the end of the chromosome. For plotting, the orientation of the sex-shared chromosome was reflected if necessary to position all PARs on the left of the plot and non-PARs on the right. We dropped all assemblies with no inferred PARs from the plot. We tested whether PAR size is predicted by the number of genes in the PAR by performing 1) an ordinary least squares regression of PAR size by PAR gene count and 2) a phylogenetic generalized least squares. We performed both approaches because phylogeny is confounded with a shared evolutionary history of PAR strata, and accounting for phylogenetic relatedness therefore also accounts for a shared history of recombination suppression. To properly test if gene count is associated with PAR size regardless of history of recombination suppression, we include the OLS models as well.

We investigated three instances of an inversion of the PAR using Hi-C maps, overlapping Hi-Fi long reads, and signals of depth and heterozygosity from short read data: the yellow-crowned parrot (*Amazona ochrocephala*), black-capped chickadee (*Poecile atricapillus*), and house sparrow (*Passer domesticus*). We used all Hi-Fi reads available for each genome assembly on GenomeArk <https://www.genomeark.org>. Accessions for short read data are listed in Table S3. For *Poecile atricapillus*, we used the inferred PAR boundaries based on gene content and percent identity of W-to-Z (>90%) of NC_081289.1:143407603-143776142. The PAR boundaries of the other two species are listed in Table S4. We also tested for expanded recombination suppression in both the black-capped chickadee and house sparrow. After masking the W chromosome from the reference genome to force reads from both sex chromosomes to align to the same PAR haplotype (Webster et al., 2019), we mapped reads using BWA-MEM (Li & Durbin, 2009).

Individual sex was inferred from relative sequencing depth on the Z chromosome compared with autosome 1. Mean depth was calculated across each chromosome using SAMtools (v1.23) (Li et al., 2009), and the ratio of Z-chromosome to chromosome 1 depth was calculated for each individual. Individuals were separated into two clusters using k-means clustering of these ratios, with the cluster exhibiting the higher Z depth ratio classified as male (ZZ) and the lower-ratio cluster as female (ZW). Mean sequencing depth was calculated for each individual in non-overlapping 50-kb windows across the Z chromosome using samtools. Window-specific Z depth was normalized by each individual's mean chromosome 1 depth to account for differences in overall sequencing coverage. Female and male mean normalized depth and heterozygosity were then calculated for each window. Differences between sexes were tested using two-sided two-sample t-tests, and p-values were adjusted across windows using the Benjamini-Hochberg false-discovery-rate (Benjamini & Hochberg, 1995). Windows with adjusted $p < 0.001$ were considered significant.

Heterozygosity was computed after filtering to keep only biallelic SNPs using BCFtools (v1.23) (Danecek et al., 2021). VCFtools (v0.1.16) (Danecek et al., 2011) with the –het option in non-overlapping 50kb windows to obtain the number of observed homozygous sites (O(HOM)), with observed heterozygosity calculated as $H=(\text{Nsites}-\text{O(HOM)})/\text{Nsites}$. For windowed analyses, the VCF was restricted to biallelic SNPs and heterozygosity was calculated separately for each individual in non-overlapping 50-kb windows along the Z chromosome. Windows containing fewer than 10 genotyped sites were excluded.

We plotted these population-genomic patterns alongside measures of sequence divergence between the sex chromosomes using the previously generated W-to-Z minimap2 alignments in PAF format. We plotted windowed normalized depth, heterozygosity, statistical significance of female-male differences, and W-to-Z sequence identity were visualized together along the Z chromosome to identify genomic regions showing patterns consistent with differentiation between recombining and non-recombining regions. Data processing, statistical summaries, and visualization were performed in R (v4.5.2) using the ape (v5.8.1), dplyr (v1.2.0), ggplot2 (v4.0.3), readr (v2.1.6), stringr (v1.6.0), tidyr (v1.3.2), tidyverse (v2.0.0), patchwork (v1.3.2), and phylolm (v2.6.5) packages.

We tested whether variation in the size of the ancestral pseudoautosomal region (PAR) is explained by its gene content or its repeat content, in birds and in eutherian mammals. Assemblies were classed as telomere-to-telomere (T2T) or not: zebra finch (*Taeniopygia guttata*) among birds; western lowland gorilla (*Gorilla gorilla*), bonobo (*Pan paniscus*), chimpanzee (*Pan troglodytes*), Sumatran orangutan (*Pongo abelii*), Bornean orangutan (*Pongo pygmaeus*), siamang gibbon (*Symphalangus syndactylus*), common marmoset (*Callithrix jacchus*), domestic sheep (*Ovis aries*), bighorn sheep (*Ovis canadensis*) and domestic goat (*Capra hircus*) among mammals.

For each species, PAR gene count was the number of distinct genes inside the PAR or spanning its boundary. Counts were restricted to genes also annotated in the reference species, and ZNF gene-array annotations were excluded. PAR repeat content was the percentage of PAR base pairs on the Z or X chromosome annotated as falling within a transposable element, using the same repeat annotations as described above. It used the same PAR coordinates as PAR size and pooled all repeat classes with no divergence filter. Gorilla gorilla was excluded from repeat-content analyses because generic repeat libraries substantially under-annotate its PAR repeats relative to species-specific repeat models (Makova et al., 2024).

Models were fitted to four taxon sets: (1) all birds, (2) birds excluding paleognaths: ostrich (*Struthio camelus*), emu (*Dromaius novaehollandiae*) and elegant crested tinamou (*Eudromia elegans*) were removed, (3) all eutherian mammals, and (4) a reduced mammal set: Primates and Rodentia were removed, leaving species whose pseudoautosomal boundary lies near SHROOM2. For each taxon set, PAR size (Mb) was regressed on PAR gene count and, separately, on PAR repeat content. Each model was fitted twice: by ordinary least squares (OLS) and by phylogenetic generalized least squares (PGLS). Regressions were fitted with phylolm, with Pagel's $\lambda$ estimated by maximum likelihood on the ROADIES species tree. OLS models were fitted with lm. We report $R^2$, adjusted $R^2$ and the P value of the slope from a two-sided t-test. PGLS $R^2$ and P values are conditional on the estimated $\lambda$. PGLS residuals (observed minus fitted PAR size, in Mb) were plotted against the predictor as model diagnostics.

**Figure S1: PGLS residuals for PAR size against gene count and repeat content in birds and eutherian mammals.** Each panel shows residuals from a phylogenetic generalized least squares (PGLS) regression of PAR size (Mb) on either the number of genes in the PAR (left) or PAR percent repeat content (right). Residuals are observed minus PGLS-predicted PAR size, in Mb, with a dashed line at zero. Corresponding ordinary least-squares fits are shown in Fig. 4 and 5. Top: all birds (n = 30) and birds excluding paleognaths (ostrich, emu and elegant crested tinamou; n = 27). Bottom: all eutherian mammals (gene count, n = 39; repeat content, n = 38) and a reduced set excluding Primates and Rodentia, comprising species with a pseudoautosomal boundary near SHROOM2 (N = 28). Colours indicate taxonomic order, with alternating filled and open symbols within each palette. Triangles mark telomere-to-telomere (T2T) assemblies, and the star marks *Rhynchocyon petersi* (Macroscelidea), a pop-out species highlighted in Fig. 4.

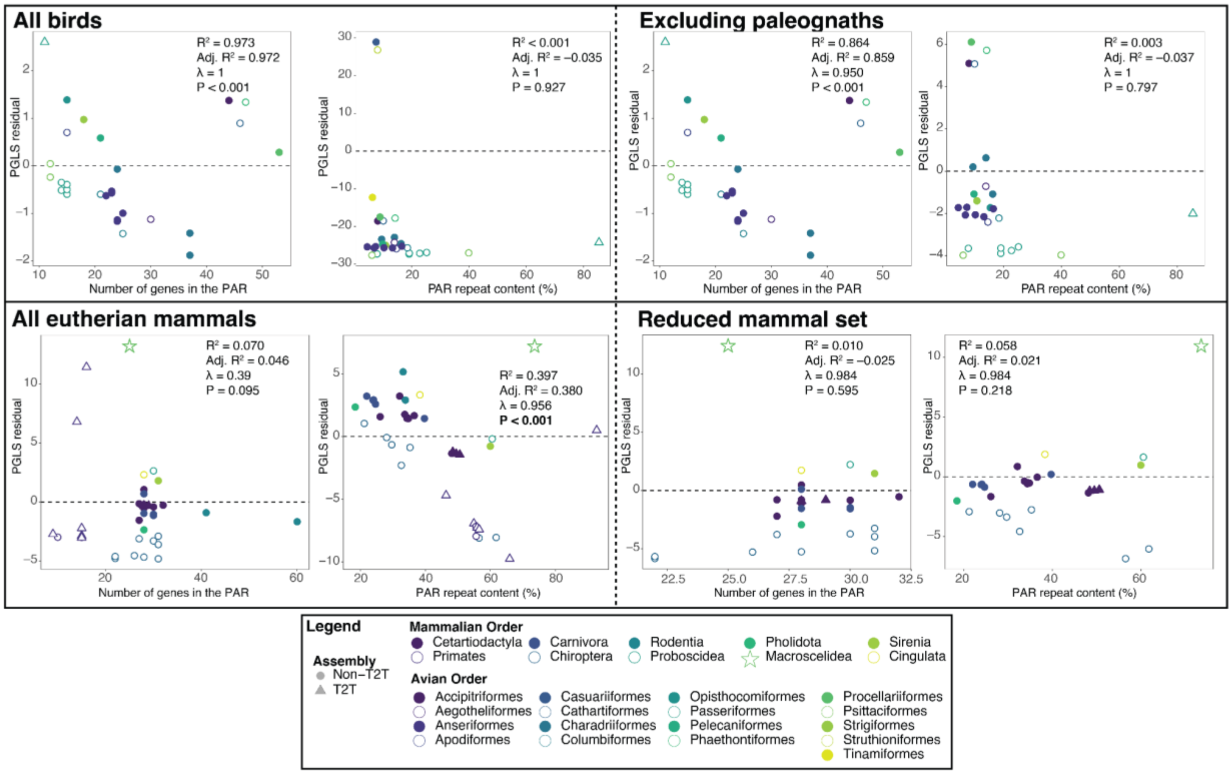

#### Table S3. Metadata of short and long read data for tests of inversion validity

| Species | Sequencing platform | Analyses | Accession or BioProject | Inferred sex (short read only) |
| --- | --- | --- | --- | --- |
| *Amazona ochrocephala* | HiFi | Overlapping reads | PRJNA1139356 | NA |
| *Amazona ochrocephala* | HiFi | Overlapping reads | PRJNA1139356 | NA |
| *Amazona ochrocephala* | HiFi | Overlapping reads | PRJNA1139356 | NA |
| *Poecile atricapillus* | HiFi | Overlapping reads | PRJNA1295852 | NA |
| *Poecile atricapillus* | HiFi | Overlapping reads | PRJNA1295852 | NA |
| *Poecile atricapillus* | HiFi | Overlapping reads | PRJNA1295852 | NA |
| *Poecile atricapillus* | HiFi | Overlapping reads | PRJNA1295852 | NA |
| *Poecile atricapillus* | HiFi | Overlapping reads | PRJNA1295852 | NA |
| *Passer domesticus* | HiFi | Overlapping reads | PRJNA1529266 | NA |
| *Passer domesticus* | HiFi | Overlapping reads | PRJNA1529266 | NA |
| *Poecile atricapillus* | Illumina | Depth/Het | SRS15519095 | Male |
| *Poecile atricapillus* | Illumina | Depth/Het | SRS15518982 | Male |
| *Poecile atricapillus* | Illumina | Depth/Het | SRS15518988 | Female |
| *Poecile atricapillus* | Illumina | Depth/Het | SRS15518990 | Male |
| *Poecile atricapillus* | Illumina | Depth/Het | SRS15518991 | Female |
| *Poecile atricapillus* | Illumina | Depth/Het | SRS15518992 | Male |
| *Poecile atricapillus* | Illumina | Depth/Het | SRS15518993 | Male |
| *Poecile atricapillus* | Illumina | Depth/Het | SRS15518994 | Male |
| *Poecile atricapillus* | Illumina | Depth/Het | SRS15518995 | Female |
| *Poecile atricapillus* | Illumina | Depth/Het | SRS15519000 | Male |
| *Poecile atricapillus* | Illumina | Depth/Het | SRS15519002 | Female |
| *Poecile atricapillus* | Illumina | Depth/Het | SRS15518936 | Male |
| *Poecile atricapillus* | Illumina | Depth/Het | SRS15518937 | Female |
| *Poecile atricapillus* | Illumina | Depth/Het | SRS15518941 | Female |
| *Poecile atricapillus* | Illumina | Depth/Het | SRS15518944 | Male |
| *Passer domesticus* | Illumina | Depth/Het | ERR2697464 | Female |
| *Passer domesticus* | Illumina | Depth/Het | ERR2697465 | Female |
| *Passer domesticus* | Illumina | Depth/Het | ERR2697466 | Male |
| *Passer domesticus* | Illumina | Depth/Het | ERR2697467 | Female |

| | | | | |
|---|---|---|---|---|
| *Passer domesticus* | Illumina | Depth/Het | ERR2697468 | Male |
| *Passer domesticus* | Illumina | Depth/Het | ERR2697469 | Female |
| *Passer domesticus* | Illumina | Depth/Het | ERR2697471 | Female |
| *Passer domesticus* | Illumina | Depth/Het | ERR2697472 | Male |
| *Passer domesticus* | Illumina | Depth/Het | ERR2697473 | Male |
| *Passer domesticus* | Illumina | Depth/Het | ERR2697477 | Male |
| *Passer domesticus* | Illumina | Depth/Het | ERR2697478 | Male |
| *Passer domesticus* | Illumina | Depth/Het | ERR2697479 | Male |
| *Passer domesticus* | Illumina | Depth/Het | ERR2697480 | Male |
| *Passer domesticus* | Illumina | Depth/Het | ERR2697481 | Male |
| *Passer domesticus* | Illumina | Depth/Het | ERR2697482 | Male |
| *Passer domesticus* | Illumina | Depth/Het | ERR2697483 | Male |
| *Passer domesticus* | Illumina | Depth/Het | ERR2697484 | Male |
| *Passer domesticus* | Illumina | Depth/Het | ERR2697485 | Male |
| *Passer domesticus* | Illumina | Depth/Het | ERR2697486 | Male |

#### Sex Chromosome Size Variation

After filtering, most remaining outliers across taxonomic groups with high X/Y and Z/W size ratios or low outliers in genome % of the sex-limited chromosome are driven by poor assemblies of the sex-limited chromosome rather than true biological differences. Other outliers are the result of neo-sex chromosome systems. In birds, the outliers like the tawny frogmouth (Z ~14% genome, W ~5% genome) and the black-capped chickadee Z contain (Z ~11.8% genome, W ~8.6% genome) were both a result of independent fusions with ancestral linkage group 1 (W.A., D.J., M.W., and S.A.T., manuscript in preparation). The outlier in birds with the largest size ratio is the downy woodpecker (*Dryobates pubescens*) with a Z/W size ratio of 35.97. While the large size of Z results from a Z-autosome fusion with chromosome (LG) 1 (Shakya et al. 2027, in review) and a uniquely higher activity of CR1 (Manthey et al., 2018), it is also driven by a small W assembly (W = 3.9 Mbp). The W of *D. pubescens* should be a medium-small macrochromosome, roughly a third of the size of Z (~50 Mbp; (Shields et al., 1982). Similarly, the sand lizard *Lacerta agilis* (GCF_009819535.1) is the outlier in squamates with a Z/W size ratio of 11.9. Cytogenetic analyses show that the *L. agilis* W should be the second smallest chromosome, between 12-40 Mb in size (assembled W is 3.98 Mbp), suggesting much of the W sequence was not assembled onto the chromosome (Matsubara et al., 2015). In comparison, the sex chromosome size ratio of T2T genomes is 2.47 for the human X/Y (GCA_009914755.4) and 2.43 for the zebra finch Z/W (GCA_048771995.1).

Some size outliers are the result of likely compounding factors of repeat accumulation leading to misassembly issues. For example, in the Bocage's wall lizard (*Podarcis bocagei,* GCA_964188305.1), the W/Z ratio is 1.78, and the W chromosome is twice the size of all other *Podarcis* W assemblies in the data freeze (W size 96.5 Mbp, others ranged from 22-43 Mbp for sequenced *Podarcis* species), while the Z chromosome is roughly the same size as other *Podarcis* species (Z size is 54.2 Mbp, others range from 50-53 Mbp). The cause(s) of the size difference cannot be fully characterized with the limited amount of data currently available to us. However, we can conclude that this size difference appears to have evolved in the past 5 million years (W. Yang et al., 2021) and the W in *P. bocagei* is slightly more repeat dense than more repetitive than its congeners (W is 91.8%; others range from 80%-86.7%; Supplementary Table 1). In addition, synteny analyses exclude possibilities of a W-autosome fusion in this individual (Extended Data Fig. 9). The increase in repeat content could be due in part to recent expansion(s) of LINEs and LTRs (Gable & Jackson, 2025/2026)). This expansive W was notably difficult to assemble and correctly orient and contains 157 gaps (Feiner et al., 2025), relative to <40 in the W of congenerics (Formenti et al., 2026). Thus, although there appears to be exceptionally interesting sex chromosome biology at play in this species of *Podarcis*, further characterization of this system is impractical due to low support for this region of the assembly.

We conducted OLS and PGLS for the relationship between sex chromosome lengths and sex chromosome repeat density, as well as sex chromosome length ratio (sex-shared / sex limited chromosome length) and sex-limited repeat density (Supplementary Table 1). The sex chromosome lengths and size ratio were $\log_{10}$-transformed to account for the large spread and right-skew of lengths across vertebrate lineages. When examining the relationship between sex-limited chromosome size and sex-limited chromosome repeat density, we found moderate support for a significant relationship across all vertebrates using a $p<0.05$ cutoff (PGLS $p = 0.011$, $R^2 = 0.029$, Extended Data Figure 4b). However, when we tested mammals, birds, and squamates individually we did find strong support for a significant positive relationship between sex-shared chromosome size and sex-shared repeat density in mammals and squamates particularly (PGLS, mammals $p$ = 1.28E-11, $R^2 = 0.408$; birds $p = 0.001$, $R^2 = 0.097$; squamates $p$ = 2.62E-07, $R^2 = 0.798$; Supplementary Table 1). We also found a significant positive relationship between sex-limited chromosome size and sex-limited repeat density in mammals and squamates, but not birds. In birds, the negative relationship between W size and repeat density found using OLS is due to phylogenetic relatedness (PGLS $p=0.836$; Supplementary Table 1).

#### Repeat Analysis

##### Repeat annotation quality assessment

To understand the degree of overlapping repeat features expected in a standard RepeatMasker annotation, we calculated the amount of overlapping repeat annotations within and between repeat types. The highest amount of overlapping annotations we observed was 308,535,063 bp in the American pika (*Ochotona princeps*, GCF_030435755.1) and 91.4% of the overlapping regions were within-repeat type overlap (281,951,066 bp), which we filtered for (Gable & Jackson, 2025/2026). The highest amount of overlapping annotations between repeat types was 154,144,879 in the short-beaked echidna (*Tachyglossus aculeatus*, GCF_015852505.1). The redundant annotations in the echidna assembly are mostly represented by overlapping LINE and SINE annotations (140,637,000 bp), which is expected given the mechanism of SINE mobilization (Kramerov & Vassetzky, 2011). Due to assembly issues and older CLR sequencing technology used for monotreme genomes, we removed the echidna and platypus assemblies from our repeat analyses. In addition, a few assemblies were updated with curated versions after the current data freeze version was repeat annotated (e.g., *Tenrec ecaudatus*, GCA_050624435.1). Therefore, one species (*T.*

*ecaudatus*) from the sex chromosome size analysis was not included in repeat analyses.

The repeat landscapes of a few species revealed evidence of sex-limited chromosome assembly issues. For example, the Y chromosome of *Urocitellus parryii* (Arctic ground squirrel) shows a putative explosion of SINE elements specific to one de novo RepeatModeler family (rnd-3_family-100) at <1% divergence. There are 2,817 SINEs of this family <1% divergence on the Y chromosome, making up ~60% of the total Y chromosome length, all in the non-PAR. However, these annotations are classified as Alu SINE inserts, which is impossible because Alu elements are primate-specific. In addition, the lengths of these SINE annotations are much longer than SINE insertions (300-500 bp), with an average length of ~7,000 bp. Inspection of the Hi-C map revealed likely assembly errors in the X/Y and chromosome 12, so this species was removed from group-wide analyses.

Despite having curated repeat libraries available, both mammal and bird sex-limited chromosomes have a significantly higher density of “Unknown” repeats compared to autosomes. This is likely due the types of satellite elements that occupy mammal and bird sex-limited chromosomes combined with the degenerated nature of ancient Ys and Ws that are too divergent to classify. Ray-finned fish also show this pattern ($\Delta$ +8.27%), possibly because the few species with assigned sex chromosomes are more degenerated and heteromorphic. In contrast, squamate sex-limited chromosomes show no significant density difference in unclassified repeats on sex chromosomes despite much of squamate repeat content being “Unknown”. Outside of TEs, the Y chromosomes of the ten primate assemblies in the data freeze show a higher density of centromeric satellites ($\Delta$ +5.12%, FDR adjusted $p < 2.33E-05$), likely due to the higher quality of the primate T2T assemblies (Makova et al., 2024).

##### Recently active TE families on sex-limited chromosomes

All TE families found in abundance on sex-limited chromosomes are autonomous elements, meaning they encode all of the necessary machinery for their own movement. The LTR families in abundance on avian W chromosomes are ERVL (Spumaretroviridae), ERV1 (Gammaretroviridae), and ERVK (Betaretroviridae), supporting earlier results of Peona et al 2021. When we tested for repeat accumulation within taxonomic families, we found that the disparity between autosomal and W LTR density is most pronounced in three passerine families: corvids (Corvidae; +61.6%, FDR adjusted $p < 0.0004$), thrushes (Turdidae; +41.1%, FDR adjusted $p < 0.02$), and New World sparrows (Passerellidae; +39.9%; FDR adjusted $p < 1.05E-06$). Future work should examine sex-biased mutation in these families, and sequence RNA and protein from ovaries and testes tissue of these species to examine TE expression differences.

In lacertids, the most abundant families on the W chromosome are LTR families Copia, Gypsy, Ngaro, and LINE families L1 and RTE-X. In advanced snakes, which represent >80% of extant snake species, we also observed a pattern of recently active LINE and LTR accumulation on the W chromosome. The most abundant families on the advanced snake W are L1 LINEs, LTR families Gypsy, Copia, and ERV1, as well as simple repeats (non-mobile). This mirrors work in several squamate species, including *C. adamanteus* (Nachtigall et al., 2025), *C. viridis* (Schield et al., 2022), and *Varanus acanthurus* (Zhu et al., 2026).

We found that eutherian Ys also have slightly higher densities of LTR retrotransposons ($\Delta$ +3.15%, FDR adjusted $p < 2.2e-16$), mainly families ERVK and ERV1. Curiously, despite also having X-inactivation, in marsupials, we found no significant difference in the total repeat density or any TE class density between the X and autosomes (FDR adjusted $p > 0.05$; there are no assembled marsupial Ys in the Phase I Data Freeze). Previous work suggests recent ERV accumulation in some rodents has out-competed L1s, leading to much lower L1 activity than other mammal genomes (Gozashti et al., 2023), and in one case L1 extinction (L. Yang et al., 2019). Within mammalian taxa, we initially found rodent Y chromosomes to be enriched in ERVK LTRs (+ 10.64%, FDR adjusted $p < 2.2e-16$), which may represent the first evidence of the ‘refugium effect’ in mammals. Work in *M. musculus* has found specific KRAB-containing zinc finger proteins (KRAB-ZFPs) regulate and suppress ERVK (Ecco et al., 2016), but ERVK elements targeted by KZFPs are not found on the Y chromosome and underrepresented on the X (Otsuka et al., 2025). However, several rodent species with a relative abundance of LTR Y chromosome content do not have an abundance of recently active LTRs (see repeat landscapes). In addition, one outlier species is likely driving this pattern (*Microtus pennsylvanicus*, GCA_037038515.1). Further research is needed across rodents to understand ERV dynamics and TE regulation on rodent sex chromosomes.

##### Diverse Repeat Landscapes in Ray-Finned Fish Sex Chromosomes

Because our dataset had only eight ray-finned fish assemblies with assigned sex chromosomes, we focused our analyses on individual systems. Interestingly, the Z chromosome of *Coilia mystus*, Osbeck's Grenadier Anchovy, has a lower repeat density than autosomes (-6.34% from autosomal median) but a higher density of recently active elements <5% divergence (see repeat landscapes in supplement (Gable & Jackson, 2025/2026)). The darkedged splitfin (*Girardinichthys multiradiatus*) has a ~2 MY old XY system with no evidence of significant repeat accumulation on either sex chromosome (X 49.42% repeats, Y 49.9%; Du et al., 2022), including overall and recently active repeats. In a recent study, the non-PAR on the Y was found to have a higher pseudogene content, and 7 of the 12 male-specific genes are transposon-derived.

The trahira reference assembly represents Karyomorph D of a species complex with an $X_1X_2Y$ karyotype, the result of a Y-autosome fusion (De Freitas et al., 2018; Souza et al., 2024), which could account for the lack of significant repeat accumulation (Autosomal average: 13.6%, $X_1$: 15.1%, $X_2$ 14.6%, Y 15%; Supplementary Table 2). This is consistent with in-depth analyses of their satellitome (Toma et al., 2024). However, we did find significant differences in densities of recently active TEs, especially LINEs, with higher densities of inserts at <15% K2P divergence on the sex-limited chromosome of trahira ($p < 0.03$; Supplementary Table 2).

#### Difficulties in assembly of cartilaginous fish sex chromosomes

Repeat content is a major determinant of genome assembly contiguity (Ramos & Antunes, 2022). In cartilaginous fishes, repetitive elements often comprise greater than 50% of the genome (Dahms et al., 2025; Lee et al., 2025) (Fig. 3d), making these genomes particularly prone to fragmentation and misassemblies. This issue compounds when assembling conserved, degenerated sex chromosomes where repeat content in non-recombining regions is highly divergent. When combined with artifacts including lower sequencing coverage and higher error rates of older long-read technology (e.g., Pacific Biosciences Continuous Long-Read (CLR)), resolving mis-assemblies becomes highly challenging.

In the case of the great white shark (*Carcharodon carcharias*), because the ~2 Mb terminal XPAR and YPAR correspond to different sequences, the true combined sizes of PAR(s) of this species may exceed 4 Mb, while the non-recombining regions of X and Y chromosomes are ~26 Mb and ~3 Mb, respectively. In addition, the X and Y unlocalized scaffolds make up 21.96% and 2.78% of the total X and Y sequence lengths, respectively, and largely exhibit female-to-male read-depth ratio consistent with PARs (18 of 24 unlocalized scaffolds, Extended Data Fig. 2 **b-c**). Therefore, the resolved white shark X and Y chromosomes should be at least ~39.0 Mb and ~13.5 Mb, respectively, as opposed to their current lengths of 36.9 Mb and 5.1 Mb, even before accounting for potential X-linked or Y-linked sequences in the unplaced scaffolds.

In the Atlantic stingray (*H. sabinus*) chromosomes X1, X2, and Y, unlocalized scaffolds contributed to 19.72%, 34.99%, and 92.71% of the X1, X2, and Y sequence lengths, respectively. Given that this multiple sex chromosome system originated from autosome-sex chromosome fusions (Lee et al., 2025), the presence of putative PAR sequences among these unlocalized scaffolds further complicates the estimations of true chromosomal sizes and sequence collinearity. Female-to-male sequencing depth ratio indicates that the most contiguous scaffold of X1, X2, and Y chromosomes lacks PARs (Extended Data **Figure 2a**; see also Niwa et al. 2025), while most unlocalized scaffolds of X1 and X2 exhibit PAR signatures (Extended Data **Figure 2b-c**). Using the same criteria as for the white shark, the resolved Atlantic stingray Y chromosome could be ~58.8 Mb, respectively, increased from its reported size of 21.6 Mb.

Genes found in PARs of other cartilaginous fish species, such as Hox C genes (Yamaguchi et al., 2023), are missing from the thorny skate (*Amblyraja radiata*) and the blonde ray (*Raja brachyura*) genome assemblies. We also found improbable low repeat density of smaller autosomes in the *Amblyraja* and *Raja* assemblies (*Amblyraja* chromosomes 40, 42, 46, 47 and *Raja* chromosome 40 (Gable & Jackson, 2025/2026)), particularly in longer TEs (LINEs and LTRs), suggesting that these were not assembled onto the chromosomes.

Prior to VGP’s Phase I initiative, it was unknown that all cartilaginous fish share a single XY sex determination system. While studying taxa with a known, conserved system can make identifying sex chromosomes in assemblies more straightforward, the assembly of cartilaginous fish X and Y chromosomes face unique challenges due to genome-wide high repeat density, degeneration of ancient Y-non-recombining regions, and likely biases in sequencing technology (Dahms et al., 2025). We found that most cartilaginous fish assemblies are missing PARs, and the two species with detectable PARs are the result of autosome-sex chromosome fusion events (the Atlantic stingray, *Hypanus sabinus*, and the lesser electric ray, *Narcine bancroftii*) which significantly increases PAR size (Niwa et al., 2025; Pinto et al., 2026). Comprehensive characterization of cartilaginous fish sex chromosomes will likely require iterations of ultra long-read sequencing technologies (e.g., ONT) (Jain et al., 2018) in tandem with chromatin conformation capturing technologies such as Hi-C. In addition, because the sex chromosome system was unknown at the beginning of sequencing shark and ray taxa, generating complete reference assemblies for the seven female cartilaginous fish reference genomes would require sequencing male individuals either through whole-genome assembly or targeted cytogenetic methods such as chromosome microdissection (Lee et al., 2025; Niwa et al., 2025).

#### PAR assembly and annotation challenges

We also document substantial issues with PAR assembly and annotation that will confound sex chromosome analyses and limit the utility of reference genomes. We found evidence of widespread PAR collapse, misassembly of the PAR to an autosome or as its own chromosome, and assembly of the PAR to the middle of a sex chromosome (**Extended Data Figure 6A**). Of the 164 eutherian mammals and 137 avian genomes that were generated by the VGP in Phase 1, 107 and 101 were the heterogametic sex, and only 41 and 31 genomes (respectively) were retained after filtering for evidence of misassembly. Dual curation efforts greatly improved assembly of the PAR (Larivière et al. 2026, in review). We also document issues in genome annotation that are specific to the PAR. In NCBI annotations of non-human mammals with both X and Y chromosomes placed in the primary haplotype, genes lacking assigned gene symbols were 37.4% more frequent in the PAR than in the non-PAR (Extended Data Figure 6). Only two heterogametic assemblies showed the opposite pattern – *Lycaon pictus* (-10.3%) and *Bos taurus* (-0.05%) – and in both, the sex chromosomes were placed in different haplotypes for annotation. This pattern likely reflects a limitation of annotation pipelines that do not account for homologous PAR sequences across two haplotypes in the reference assembly: one X- or Y-PAR copy receives the gene symbol while the corresponding copy is annotated as a paralog. While the PAR is a small region of the genome, it can contain unique genetic features of biological and clinical importance. For instance, we found multiple copies of major bovine dander allergen and odor binding proteins in the PARs of the T2T ruminant genomes: domestic sheep (*Ovis aries*; GCA_040805955.1), bighorn sheep (*Ovis canadensis*; GCF_042477335.2) and domestic goat (*Capra hircus*; GCA_041735815.1), which are responsible for allergies and associated lung diseases in cattle farmers (Airaksinen et al., 2024; González Guzmán et al., 2025), all of which are missing in the TOGA2 annotations (Malovichko et al., 2026b) and not assigned gene symbols in the NCBI annotations. Future genome assemblies will benefit from dual curation and specific attention to the PAR (Larivière et al. 2026 in review), which we outline below.

PARs are a common feature of sex chromosomes, but are not required as other mechanisms can facilitate sex chromosome assortment during meiosis (Marín-Gual et al., 2022, 2025). These challenges in PAR assembly limit interpretations from clades with newly discovered sex chromosomes, such as sharks and rays, where ancestral PAR genes have not been a priori described. In the case of the great white shark (*Carcharodon carcharias*), because the ~2 Mb terminal XPAR and YPAR correspond to different sequences (Extended Data Fig. 2 **a,c**), the true PAR length of this species exceeds 4 Mb. In addition, the X and Y unlocalized scaffolds make up 21.96% and 2.78% of the total X and Y sequence lengths, respectively, and largely exhibit female-to-male read-depth ratio consistent with PARs (18 of 24 unlocalized scaffolds, Extended Data Fig. 2 **a,c**). Therefore, the resolved white shark X and Y chromosomes should be at least ~39.0 Mb and ~13.5 Mb, respectively, as opposed to their current lengths of 36.9 Mb and 5.1 Mb, even before accounting for X-linked or Y-linked sequences in the unplaced scaffolds. In some instances in which the PAR is not detected, this could be driven by either assembly error or biological truth. For example, Wall lizards (genus *Podarcis*) are a particularly intriguing case in which PARs may be absent. The VGP dataset contains 12 *Podarcis* dual-curated HiFi genome assemblies with heteromorphic Z and W chromosomes that show no evidence of PAR collapse in HalfDeep. None, however, displayed evidence of a PAR in W-to-Z alignments. Pairing genome assembly efforts with cytogenetic assessments of sex chromosomes during meiosis is necessary to validate any inferred instances of PAR loss or absence in a genome (e.g. Solari & Bianchi, 1975).

#### PAR misassembly is widespread but challenging to detect

While some assembly methods were associated with PAR collapse, T2T methods that combine ONT and HiFi data were the only sequencing and assembly method that exhibited no evidence of PAR collapse in any genome. We note that one genome that was labelled as T2T showed evidence of both PAR collapse and misassembly, with the PAR found only in the middle of the Z chromosome (*Anser cygnoides*; T2T swan goose). We also found that filtering out genomes only by sequencing method would not capture all instances of PAR collapse as alignment methods of multiple non-cetacean genomes that used HiFi and Hifiasm Hi-C phasing recovered no evidence of a PAR and demonstrated evidence of PAR collapse in HalfDeep, e.g. the Asian elephant (*Elephas maximus indicus*, GCF_024166365.1). And finally, we document an instance in which the Y chromosome is nearly entirely PAR (North Atlantic Right Whale, *Eubalaena glacialis*, GCA_028571275.2), likely due to incomplete assembly of the Y chromosome rather than biological loss of the non-PAR. We report all inferred PAR boundaries in Table S4.

We also found several instances that are indicative of PAR misassembly, but were challenging to detect. For instance, the golden-mantled ground squirrel, *Callospermophilus literalis*, survived the HalfDeep filter but initially demonstrated neither evidence of PAR misassembly nor any regions of high sequence similarity between X and Y chromosomes. However, comparisons with two closely-related species that had high-quality PAR assemblies suggested that the PAR may contain highly repetitive zinc-finger gene arrays, which would confound the patterns in the HalfDeep analyses.

Manual inspection of gene annotations identified a block of zinc-finger genes on the Y chromosome that spanned a region of low-depth in our HalfDeep analysis, consistent with poor mapability (Extended Data Figure 6G). This genome also exhibited evidence of a semi-collapsed PAR in HiC maps, and we detected unplaced scaffolds that are likely part of the X PAR. By sampling broadly within clades with shared sex chromosomes, the VGP dataset enables comparative analyses that can inform and refine the dataset itself, and will inform the development of future genome assemblies.

**Table S4: Inferred PAR boundaries.**Pseudoautosomal region (PAR) boundaries on the Z/X and W/Y chromosomes of 31 birds and 41 mammals used in comparative PAR evolution analyses. PARs adjacent to a chromosome end were extended to that end (0 or chromosome length).

| Lineage | Species | ZXAcc. | Start_ZX | End_ZX | WY Acc. | Start_ZX | End_ZX |
|---|---|---|---|---|---|---|---|
| Birds | *Aegotheles albertisi* | CM078494.1 | 0 | 3649586 | CM078493.1 | 21246799 | 24988134 |
| Birds | *Amazona ochrocephala* | CM077909.1 | 119902688 | 120227954 | CM077908.1 | 28602668 | 28878279 |
| Birds | *Anas platyrhynchos* | OZ076978.1 | 0 | 2234151 | OZ076990.1 | 17365323 | 19630300 |
| Birds | *Anser anser* | OZ124259.1 | 85856365 | 88459368 | OZ124267.1 | 14552463 | 17138597 |
| Birds | *Aythya ferina* | OZ124217.1 | 0 | 2205586 | OZ124229.1 | 0 | 2247614 |
| Birds | *Aythya marila* | OZ223658.1 | 0 | 2273918 | OZ223659.1 | 0 | 2245495 |
| Birds | *Calonectris borealis* | OZ122106.1 | 77280424 | 87715099 | OZ122107.1 | 0 | 10568042 |
| Birds | *Coloeus monedula* | OZ238506.1 | 84612096 | 85378027 | OZ238505.1 | 0 | 722276 |
| Birds | *Columba livia* | NC_088642.1 | 0 | 2180202 | NC_088641.1 | 0 | 2168440 |
| Birds | *Cyanocitta cristata* | CM100569.1 | 0 | 871268 | CM100568.1 | 0 | 787728 |
| Birds | *Cygnus columbianus* | OZ223797.1 | 0 | 2565529 | OZ223806.1 | 0 | 2590904 |
| Birds | *Dixiphia pipra* | NC_087581.1 | 0 | 681060 | NC_087580.1 | 65452316 | 66133916 |
| Birds | *Dromaius novaehollandiae* | NC_088132.1 | 29141736 | 85985397 | NC_088130.1 | 15441263 | 71775622 |
| Birds | *Eudromia elegans* | CM106466.1 | 0 | 15658108 | CM106465.1 | 0 | 15682885 |
| Birds | *Heliangelus exortis* | CM069804.1 | 0 | 1964946 | CM069803.1 | 12848449 | 14480854 |
| Birds | *Larus argentatus* | OZ207420.1 | 0 | 4531783 | OZ207419.1 | 0 | 4832280 |
| Birds | *Lathamus discolor* | NC_088909.1 | 111872377 | 112479095 | NC_088908.1 | 0 | 630098 |
| Birds | *Mergus octosetaceus* | CM072318.1 | 0 | 2607306 | CM072317.1 | 13461992 | 16130779 |
| Birds | *Morphnus guianensis* | CM098430.1 | 93319090 | 102737265 | CM098429.1 | 44995837 | 54402085 |
| Birds | *Numenius arquata* | OZ067243.1 | 0 | 3300171 | OZ067254.1 | 0 | 3827627 |
| Birds | *Opisthocomus hoazin* | CM061422.1 | 88690378 | 91338688 | CM061421.1 | 0 | 2659399 |
| Birds | *Passer domesticus* | NC_087512.1 | 0 | 667073 | NC_087511.1 | 46774635 | 47418805 |
| Birds | *Patagioenas fasciata* | NC_089087.1 | 83825531 | 85910070 | NC_089086.1 | 0 | 2076398 |
| Birds | *Phaethon aethereus* | OZ196914.1 | 0 | 10085609 | OZ196918.1 | 0 | 10082487 |
| Birds | *Platalea leucorodia* | OZ238966.1 | 0 | 3253226 | OZ238967.1 | 43802964 | 47124345 |
| Birds | *Rissa tridactyla* | NC_071497.1 | 83212817 | 88208671 | NC_071496.1 | 0 | 4850369 |
| Birds | *Sarcoramphus* | CM075626.1 | 87011595 | 96420541 | CM075625.1 | 39811302 | 49671510 |

| | | | | | | | |
|---|---|---|---|---|---|---|---|
| | *papa* | | | | | | |
| Birds | *Strix aluco* | CM062916.1 | 94105843 | 97043613 | CM062915.1 | 0 | 2949597 |
| Birds | *Struthio camelus* | CM081626.1 | 35190081 | 89934196 | CM081625.1 | 16054783 | 70392303 |
| Birds | *Taeniopygia guttata* | CM109818.1 | 0 | 2927931 | CM109819.1 | 0 | 2814420 |
| Birds | *Zosterops lateralis* | OZ246513.1 | 0 | 517530 | OZ246514.1 | 0 | 512504 |
| Mammals | *Artibeus intermedius* | CM076326.1 | 147359214 | 151570710 | CM076327.1 | 0 | 4130108 |
| Mammals | *Artibeus lituratus* | CM076392.3 | 0 | 4918541 | CM077782.2 | 21303247 | 25952153 |
| Mammals | *Balaenoptera physalus* | OZ239531.1 | 0 | 7257636 | OZ239532.1 | 0 | 7193118 |
| Mammals | *Bos taurus* | NC_040105.1 | 0 | 6843483 | CM011803.1 | 0 | 6801547 |
| Mammals | *Callithrix jacchus* | CM111807.1 | 0 | 1757279 | CM111808.1 | 0 | 3633703 |
| Mammals | *Camelus dromedarius* | NC_087472.1 | 108540129 | 114202744 | NC_087473.1 | 14579248 | 20577031 |
| Mammals | *Canis lupus baileyi* | CM107009.1 | 118611595 | 125236116 | CM107010.1 | 0 | 6620121 |
| Mammals | *Capra hircus* | CP168640.1 | 0 | 7202443 | CP168641.1 | 0 | 7950242 |
| Mammals | *Corynorhinus townsendii* | CM133721.1 | 0 | 1829836 | CM133722.1 | 12324622 | 14067177 |
| Mammals | *Dasypus novemcinctus* | CM059778.1 | 0 | 9679476 | CM059746.1 | 0 | 9487204 |
| Mammals | *Eubalaena glacialis* | NC_083736.1 | 0 | 7069966 | NC_083737.1 | 0 | 7062886 |
| Mammals | *Gorilla gorilla* | NC_073247.2 | 0 | 12039748 | NC_073248.2 | 0 | 9361248 |
| Mammals | *Grampus griseus* | OZ206318.1 | 0 | 7148355 | OZ206335.1 | 0 | 7106705 |
| Mammals | *Homo sapiens* | NC_060947.1 | 0 | 2394410 | NC_060948.1 | 0 | 2458320 |
| Mammals | *Inia geoffrensis* | CM070920.1 | 0 | 7142434 | CM070921.1 | 0 | 7147617 |
| Mammals | *Loxodonta africana* | NC_087369.1 | 0 | 10314587 | NC_087370.1 | 16950985 | 26937372 |
| Mammals | *Lycaon pictus* | CM082710.1 | 0 | 6575129 | CM082671.1 | 0 | 6566708 |
| Mammals | *Macaca nemestrina* | NC_092145.1 | 158114029 | 159757195 | NC_092146.1 | 0 | 2305544 |
| Mammals | *Manis pentadactyla* | NC_080038.1 | 0 | 5004179 | NC_080039.1 | 32019355 | 36885220 |
| Mammals | *Marmota flaviventris* | CM105187.1 | 0 | 10556221 | CM105188.1 | 11521435 | 18528325 |
| Mammals | *Meles meles* | NC_060087.1 | 0 | 6399546 | NC_060088.1 | 0 | 6397000 |
| Mammals | *Mesoplodon bidens* | OZ073217.1 | 135117924 | 142816029 | OZ073232.1 | 46446728 | 54183364 |
| Mammals | *Miniopterus schreibersii* | OZ071095.2 | 103813303 | 106815783 | OZ071113.2 | 0 | 3059753 |

| | | | | | | | |
|---|---|---|---|---|---|---|---|
| Mammals | *Molossus nigricans* | CM078089.1 | 0 | 4370896 | CM078090.1 | 10481224 | 14885543 |
| Mammals | *Mustela nivalis vulgaris* | CM169857.1 | 131948904 | 138477583 | CM169858.1 | 0 | 6572424 |
| Mammals | *Myotis mystacinus* | OZ075425.2 | 125458419 | 127971689 | OZ075426.2 | 12993629 | 15541537 |
| Mammals | *Myotis nattereri* | OZ125678.2 | 0 | 2687171 | OZ125694.2 | 0 | 2536159 |
| Mammals | *Nyctalus leisleri* | OZ183628.2 | 0 | 1665649 | OZ183643.2 | 0 | 856386 |
| Mammals | *Ovis aries* | CP162266.1 | 0 | 7021881 | CP162267.1 | 0 | 6999412 |
| Mammals | *Ovis canadensis* | NC_091727.1 | 0 | 7072606 | NC_091271.1 | 0 | 7067639 |
| Mammals | *Pan paniscus* | NC_073272.2 | 0 | 2524164 | NC_073273.2 | 44400654 | 46954669 |
| Mammals | *Pan troglodytes* | NC_072421.2 | 0 | 3170188 | NC_072422.2 | 33476384 | 36447294 |
| Mammals | *Panthera onca* | CM102116.1 | 122788602 | 130846311 | CM102117.1 | 23496989 | 30836324 |
| Mammals | *Pongo abelii* | NC_072008.2 | 0 | 2382235 | NC_072009.2 | 0 | 2426996 |
| Mammals | *Pongo pygmaeus* | NC_072396.2 | 0 | 2356740 | NC_072397.2 | 0 | 2337068 |
| Mammals | *Pseudorca crassidens* | NC_090317.1 | 127639906 | 136059651 | NC_090318.1 | 0 | 7558390 |
| Mammals | *Rhynchocyon petersi* | CM091802.1 | 0 | 20182068 | CM091803.1 | 0 | 21953279 |
| Mammals | *Rhynchonycteris naso* | CM073052.1 | 138579092 | 142670400 | CM073053.1 | 0 | 4012259 |
| Mammals | *Symphalangus syndactylus* | NC_072447.2 | 0 | 16994066 | NC_072448.2 | 0 | 8128952 |
| Mammals | *Trichechus inunguis* | CM102173.1 | 0 | 9624845 | CM102174.1 | 0 | 7887263 |
| Mammals | *Urocitellus parryii* | CM099876.1 | 122998411 | 131433435 | CM099877.1 | 0 | 3812424 |

### Supplementary References


Baril, T., Galbraith, J., & Hayward, A. (2024). Earl Grey: A Fully Automated User-Friendly Transposable Element Annotation and Analysis Pipeline. *Molecular Biology and Evolution*, *41*(4), msae068. https://doi.org/10.1093/molbev/msae068

Benjamini, Y., & Hochberg, Y. (1995). Controlling the False Discovery Rate: A Practical and Powerful Approach to Multiple Testing. *Journal of the Royal Statistical Society Series B: Statistical Methodology*, *57*(1), 289–300. https://doi.org/10.1111/j.2517-6161.1995.tb02031.x

Brown, M. R., Manuel Gonzalez de La Rosa, P., & Blaxter, M. (2025). tidk: A toolkit to rapidly identify telomeric repeats from genomic datasets. *Bioinformatics*, *41*(2), btaf049. https://doi.org/10.1093/bioinformatics/btaf049

Dahms, C., Vigliola, L., Cheung, L. H. T., Hui, J. H. L., & Momigliano, P. (2025). Chromosome-Level Assembly and Annotation of the Grey Reef Shark (Carcharhinus amblyrhynchos) Genome. *Genome Biology and Evolution*, *17*(10), evaf176. https://doi.org/10.1093/gbe/evaf176

Danecek, P., Auton, A., Abecasis, G., Albers, C. A., Banks, E., DePristo, M. A., Handsaker, R. E., Lunter, G., Marth, G. T., Sherry, S. T., McVean, G., Durbin, R., & 1000 Genomes Project Analysis Group. (2011). The variant call format and VCFtools. *Bioinformatics*, *27*(15), 2156–2158. https://doi.org/10.1093/bioinformatics/btr330

Danecek, P., Bonfield, J. K., Liddle, J., Marshall, J., Ohan, V., Pollard, M. O., Whitwham, A., Keane, T., McCarthy, S. A., Davies, R. M., & Li, H. (2021). Twelve years of SAMtools and BCFtools. *GigaScience*, *10*(2), giab008. https://doi.org/10.1093/gigascience/giab008

Ecco, G., Cassano, M., Kauzlaric, A., Duc, J., Coluccio, A., Offner, S., Imbeault, M., Rowe, H. M., Turelli, P., & Trono, D. (2016). Transposable Elements and Their KRAB-

ZFP Controllers Regulate Gene Expression in Adult Tissues. *Developmental Cell*, *36*(6), 611–623. https://doi.org/10.1016/j.devcel.2016.02.024

Feiner, N., Uller, T., Carretero, M. A., & Meier, J. (2025). The genome sequence of Bocage’s wall lizard, Podarcis bocagei (Lopez-Seoane, 1885). *Wellcome Open Research*, *10*, 246. https://doi.org/10.12688/wellcomeopenres.24032.1

Formenti, G., Absolon, D. E., Abueg, L. A. L., Ackerman, F., Al-Ajli, F. O., Aleixo, A., Antunes, A., Arcila, D., Audet, J.-N., Balacco, J. R., Beavan, A. J. S., Belov, K., Betancur-R., R., Bidwell, S. L., Biegler, M. T., Bista, I., Blaxter, M., Boyer, K., Braasch, I., … Vertebrate Genomes Project Consortium Phase I. (2026). *The Vertebrate Genomes Project Phase I: A global reference genome resource*. Genomics. https://doi.org/10.64898/2026.06.24.732306

Gable, S. M., & Jackson, D. (2026). *Dannyjackson/SexChromosomeVGP* [R]. https://github.com/dannyjackson/SexChromosomeVGP (Original work published 2025)

Gao, C., Xiao, M., Ren, X., Hayward, A., Yin, J., Wu, L., Fu, D., & Li, J. (2012). Characterization and functional annotation of nested transposable elements in eukaryotic genomes. *Genomics*, *100*(4), 222–230. https://doi.org/10.1016/j.ygeno.2012.07.004

Gozashti, L., Feschotte, C., & Hoekstra, H. E. (2023). Transposable Element Interactions Shape the Ecology of the Deer Mouse Genome. *Molecular Biology and Evolution*, *40*(4), msad069. https://doi.org/10.1093/molbev/msad069

Helena Mangs, A., & Morris, B. (2007). The Human Pseudoautosomal Region (PAR): Origin, Function and Future. *Current Genomics*, *8*(2), 129–136. https://doi.org/10.2174/138920207780368141

Hron, T., Miklík, D., Pačes, J., Pajer, P., Pečenka, V., Hejnar, J., Nehyba, J., & Elleder, D. (2025). *Decoding the avian missing gene mystery: Dot chromosomes unmask* *extensive gene loss and novel genetic instability* (p. 2025.09.16.676548). bioRxiv. https://doi.org/10.1101/2025.09.16.676548

Jain, M., Koren, S., Miga, K. H., Quick, J., Rand, A. C., Sasani, T. A., Tyson, J. R., Beggs, A. D., Dilthey, A. T., Fiddes, I. T., Malla, S., Marriott, H., Nieto, T., O’Grady, J., Olsen, H. E., Pedersen, B. S., Rhie, A., Richardson, H., Quinlan, A. R., … Loose, M. (2018). Nanopore sequencing and assembly of a human genome with ultra-long reads. *Nature Biotechnology*, *36*(4), 338–345. https://doi.org/10.1038/nbt.4060

Kramerov, D. A., & Vassetzky, N. S. (2011). Origin and evolution of SINEs in eukaryotic genomes. *Heredity*, *107*(6), 487–495. https://doi.org/10.1038/hdy.2011.43

Lee, S.-H., Fedrigo, O., Soler-Clavel, L., Humble, E., Lesturgie, P., Balacco, J., O’Toole, B., Mountcastle, J., Haase, B., Brajuka, N., Jain, N., Tracey, A., Absolon, D. E., Pelan, S., Pointon, D.-L., Wood, J. M. D., Rhie, A., Macqueen, D. J., Howe, K., … Naylor, G. J. P. (2025). *Insights into the Evolution of Ancient Shark and Ray Sex Chromosomes* (p. 2025.02.26.637739). bioRxiv. https://doi.org/10.1101/2025.02.26.637739

Li, H. (2018). Minimap2: Pairwise alignment for nucleotide sequences. *Bioinformatics*, *34*(18), 3094–3100. https://doi.org/10.1093/bioinformatics/bty191

Li, H., Handsaker, B., Wysoker, A., Fennell, T., Ruan, J., Homer, N., Marth, G., Abecasis, G., Durbin, R., & 1000 Genome Project Data Processing Subgroup. (2009). The Sequence Alignment/Map format and SAMtools. *Bioinformatics*, *25*(16), 2078–2079. https://doi.org/10.1093/bioinformatics/btp352

Makova, K. D., Pickett, B. D., Harris, R. S., Hartley, G. A., Cechova, M., Pal, K., Nurk, S., Yoo, D., Li, Q., Hebbar, P., McGrath, B. C., Antonacci, F., Aubel, M., Biddanda, A., Borchers, M., Bornberg-Bauer, E., Bouffard, G. G., Brooks, S. Y., Carbone, L., … Phillippy, A. M. (2024). The complete sequence and comparative analysis of ape sex chromosomes. *Nature*, *630*(8016), 401–411. https://doi.org/10.1038/s41586-024-07473-2

Malovichko, Y. V., Bein, B., Gonzales-Irribarren, A., Leushkin, E., Hilgers, L., Stephen, A., Yi, X., Albertini, M., Stadager, T., Zumpt, M., Hoppach, L., Götz, F., Himstedt, N., Koch, L., The Vertebrate Genomes Project Consortium Phase I, & Hiller, M. (2026a). *Accurate, comprehensive gene annotation and ortholog identification across thousands of vertebrate genomes with TOGA2*. Genomics. https://doi.org/10.64898/2026.06.30.735536

Malovichko, Y. V., Bein, B., Gonzales-Irribarren, A., Leushkin, E., Hilgers, L., Stephen, A., Yi, X., Albertini, M., Stadager, T., Zumpt, M., Hoppach, L., Götz, F., Himstedt, N., Koch, L., The Vertebrate Genomes Project Consortium Phase I, & Hiller, M. (2026b). *Accurate, comprehensive gene annotation and ortholog identification across thousands of vertebrate genomes with TOGA2*. Genomics. https://doi.org/10.64898/2026.06.30.735536

Manthey, J. D., Moyle, R. G., & Boissinot, S. (2018). Multiple and Independent Phases of Transposable Element Amplification in the Genomes of Piciformes (Woodpeckers and Allies). *Genome Biology and Evolution*, *10*(6), 1445–1456. https://doi.org/10.1093/gbe/evy105

Matsubara, K., Uno, Y., Srikulnath, K., Matsuda, Y., Miller, E., & Olsson, M. (2015). No Interstitial Telomeres on Autosomes but Remarkable Amplification of Telomeric Repeats on the W Sex Chromosome in the Sand Lizard ( Lacerta agilis ). *Journal of Heredity*, *106*(6), 753–757. https://doi.org/10.1093/jhered/esv083

Nachtigall, P. G., Nystrom, G. S., Broussard, E. M., Wray, K. P., Junqueira-de-Azevedo, I. L. M., Parkinson, C. L., Margres, M. J., & Rokyta, D. R. (2025). A Segregating Structural Variant Defines Novel Venom Phenotypes in the Eastern Diamondback Rattlesnake. *Molecular Biology and Evolution*, *42*(4), msaf058. https://doi.org/10.1093/molbev/msaf058

Niwa, T., Uno, Y., Ohishi, Y., Kadota, M., Aburatani, N., Kiyatake, I., Katooka, D., Yorozu, M., Tsuzuki, N., Toyoda, A., Takagi, W., Nakamura, M., & Kuraku, S. (2025). Sharks and rays have the oldest vertebrate sex chromosome with unique sex determination mechanisms. *Proceedings of the National Academy of Sciences*, *122*(30), e2513676122. https://doi.org/10.1073/pnas.2513676122

Otsuka, K., Sakashita, A., Maezawa, S., Schultz, R. M., & Namekawa, S. H. (2025). KRAB zinc-finger proteins regulate endogenous retroviruses to sculpt germline transcriptomes and genome evolution. *Genome Research*, *35*(3), 417–431. https://doi.org/10.1101/gr.279924.124

Pinto, B. J., Gable, S. M., Keating, S. E., Smith, C. H., Gamble, T., Nielsen, S. V., & Wilson, M. A. (2026). Sex chromosome identification and genome curation from a single individual with SCINKD. *Molecular Biology and Evolution*, *43*(4), msag067. https://doi.org/10.1093/molbev/msag067

Ramos, L., & Antunes, A. (2022). Decoding sex: Elucidating sex determination and how high-quality genome assemblies are untangling the evolutionary dynamics of sex chromosomes. *Genomics*, *114*(2), 110277. https://doi.org/10.1016/j.ygeno.2022.110277

Schield, D. R., Perry, B. W., Card, D. C., Pasquesi, G. I. M., Westfall, A. K., Mackessy, S. P., & Castoe, T. A. (2022). The Rattlesnake W Chromosome: A GC-Rich Retroelement Refugium with Retained Gene Function Across Ancient Evolutionary Strata. *Genome Biology and Evolution*, *14*(9), evac116. https://doi.org/10.1093/gbe/evac116

Shields, G. F., Jarrell, G. H., & Redrupp, E. (1982). Enlarged Sex Chromosomes of Woodpeckers (Piciformes). *The Auk*, *99*(4), 767–771. https://www.jstor.org/stable/4086187

Smeds, L., Kawakami, T., Burri, R., Bolivar, P., Husby, A., Qvarnström, A., Uebbing, S., & Ellegren, H. (2014). Genomic identification and characterization of the pseudoautosomal region in highly differentiated avian sex chromosomes. *Nature Communications*, *5*(1), 5448. https://doi.org/10.1038/ncomms6448

Webster, T. H., Couse, M., Grande, B. M., Karlins, E., Phung, T. N., Richmond, P. A., Whitford, W., & Wilson, M. A. (2019). Identifying, understanding, and correcting technical artifacts on the sex chromosomes in next-generation sequencing data. *GigaScience*, *8*(7), giz074. https://doi.org/10.1093/gigascience/giz074

Yang, L., Scott, L., & Wichman, H. A. (2019). Tracing the history of LINE and SINE extinction in sigmodontine rodents. *Mobile DNA*, *10*(1), 22. https://doi.org/10.1186/s13100-019-0164-5

Yang, W., Feiner, N., Pinho, C., While, G. M., Kaliontzopoulou, A., Harris, D. J., Salvi, D., & Uller, T. (2021). Extensive introgression and mosaic genomes of Mediterranean endemic lizards. *Nature Communications*, *12*(1), 2762. https://doi.org/10.1038/s41467-021-22949-9

Zhu, Z., Dobry, J., Wapstra, E., Zhou, Q., & Ezaz, T. (2026). Gene traffic mediated by transposable elements shaped the dynamic evolution of ancient sex chromosomes of varanid lizard. *Journal of Genetics and Genomics*, *53*(3), 497–509. https://doi.org/10.1016/j.jgg.2025.08.002
